# A redox-active aryl disulfide, 2,2′-disulfanediyldiphenol, demonstrates selective cytotoxicity against triple-negative breast cancer cells and enhances ionizing radiation response

**DOI:** 10.64898/2026.12.07.771930

**Authors:** Oyendrila Ghosh, Sougata Mondal, Bidisha Maiti, Pratima Jana, Subhankar Manna, Supratim Ghosh

## Abstract

Reactive oxygen species (ROS) constitute the executive currency for ionizing radiation, and their measured deployment governs therapeutic outcome. Malignant cells carrying *TP53* mutations and a high proliferative index accumulate DNA damage rapidly and depend upon swift repair for survival. We report the characterization of an aryl disulphide, 2,2′-disulfanediyldiphenol (DSDP), which elevates intracellular ROS and induces γ-H2AX foci in the triple negative breast cancer (TNBC) lines MDA-MB-231 and MDA-MB-468 (IC₅₀: 26.2 and 23.7 µM, respectively), while sparing healthy human lymphocytes (IC₅₀ ≈ 77.2 µM) and granulocytes (IC₅₀ ≈ 87.8 µM). Pretreatment with N-acetylcysteine significantly attenuated DSDP-induced ROS accumulation in both lines, confirming an elevation in intracellular ROS. Circular dichroism and NMR spectroscopy show that DSDP induces only minor local perturbation of duplex base stacking while preserving global B-form geometry and engaging the phosphate backbone transiently, indicating that DNA damage is oxidative rather than binding-induced. DSDP also depolarizes the mitochondrial membrane and suppresses glycolytic as well as mitochondrial metabolic flux by ∼24.5% and ∼16.5%, causing G₂/M arrest along with autophagy. Proteomic profiling, corroborated by western blotting, demonstrates induction of H2AX alongside the stress chaperones HSP70 and HSP90. Importantly, DSDP sensitizes TNBC cells to ionizing radiation, achieving enhancement ratios of 2.81 in MDA-MB-231 and 3.96 in MDA-MB-468. Intravenous administration of 1.4 mg/kg to female rats thrice weekly over 28 days elicited no sub-acute hepatic, renal, or hematological toxicity. DSDP therefore couples oxidative DNA damage with bioenergetic stress, emerging as a selective radiosensitizer for TNBC therapy.

## Introduction

Ionizing radiation remains one of the fundamental modalities for cancer therapy, exerting its primary cytotoxic effect through the radiolysis of cellular water and the generation of reactive oxygen species (ROS) [1,2] that inflict clustered DNA double-strand breaks (DSBs) [3]. However, the biological efficacy of radiotherapy is rarely dictated by physical radiation dose alone; rather, it is governed by the capacity of tumor cells to detoxify acute oxidative bursts, maintain bioenergetic ATP supply, and execute rapid DNA damage repair [4,5]. When malignant cells possess robust antioxidant reserves and metabolic flexibility, sublethal radiation damage is efficiently repaired, leading to radioresistance and clinical relapse [4]. Conversely, pharmacological strategies that selectively amplify intracellular oxidative stress while restricting the metabolic energy required for DNA repair can lower the required radiation dose and widen the therapeutic window [6,7].

Triple-negative breast cancer (TNBC), defined by the absence of estrogen receptor (ER), progesterone receptor (PR), and human epidermal growth factor receptor 2 (HER2) expression, poses a major therapeutic challenge [8,9]. Lacking actionable hormonal or HER2-targeted therapies, TNBC relies heavily on surgery, chemotherapy, and radiotherapy [9]. Because TNBC tumors frequently harbor loss-of-function *TP53* mutations and exhibit high proliferative rates [10], they experience chronic endogenous replication stress and elevated basal ROS levels [6]. To survive near this upper redox limit, TNBC cells upregulate glutathione, thioredoxin, molecular chaperones [11,12], and dual metabolic flux through both mitochondrial oxidative phosphorylation (OXPHOS) as well as glycolysis [13]. This heightened reliance on redox and bioenergetic homeostasis makes TNBC susceptible to compounds capable of simultaneously increasing intracellular ROS and restricting cellular ATP supply [7].

Redox-active organosulfur molecules containing disulfide linkages (–S–S–) offer an attractive chemical scaffold for exploiting this vulnerability through intracellular thiol–disulfide exchange and dynamic perturbation of the cellular antioxidant pool [14,15]. Nevertheless, many small-molecule radiosensitizers fail translationally [16] because they intercalate directly into duplex DNA or form covalent adducts, causing indiscriminate genotoxicity in healthy, rapidly dividing tissues such as bone marrow and peripheral leukocytes [17]. A superior therapeutic strategy requires agents that can accumulate redox- and metabolism-mediated DNA damage preferentially affecting malignant cells [18,19].

In this study, we report the biophysical characterization and therapeutic potential of an aryl disulfide derivative, 2,2′-disulfanediyldiphenol (DSDP), across two phenotypically distinct TNBC models (mesenchymal-like MDA-MB-231 and basal-like MDA-MB-468) [20,21]. Using circular dichroism (CD), multinuclear and two-dimensional NMR spectroscopy, along with affinity isothermal titration calorimetry (AITC) [22,23], we demonstrate that DSDP preserves global B-form DNA architecture and interacts only transiently with the phosphate backbone, excluding direct DNA intercalation. We further show that DSDP initiates an N-acetylcysteine (NAC)-attenuated elevation in intracellular ROS, accompanied by mitochondrial membrane depolarization and acute suppression of both glycolytic and mitochondrial flux, culminating in G₂/M cell-cycle arrest, autophagy, and intrinsic apoptosis while sparing healthy human white blood cells (WBCs). Quantitative proteomics and immunoblotting reveal that DSDP reprograms chaperone and stress-response pathways to synergize with X-ray irradiation, while 28-day intravenous administration in female Wistar rats confirms systemic biocompatibility and an adaptive shift toward reduced tissue glutathione. Together, these findings establish DSDP as a non-intercalative, bioenergetically active radiosensitizer for TNBC.

## 2. Materials and methods

### 2.1. Chemicals and reagents

2-Mercaptophenol/2MP (Sigma-Aldrich, Cat No. 465348-1G); Ammonium hydroxide (Supelco, Cat No. 1935000521); Sodium hydroxide (SRL, Cat No. 68151); Hydrochloric acid about 37%, ACS (Supelco, Cat No. 1.93001.0522); EtOH Absolute (Adventol, Cat No. 90056); Dimethyl sulfoxide (DMSO, Supelco, Cat No. 1.167430521); Deuterated dimethyl sulfoxide/DMSO-d6 (Sigma-Aldrich, Cat No. 151874); D2O/deuterium oxide (Merck, Cat No. 151882); CD3OD/methanol-d4 (Sigma-Aldrich, Cat No. 151947); Methanol (SRL, Cat No. 79345); Sodium Chloride ACS HCl (Roche, Cat No. 10708976001); EDTA (GCC Biotech, Cat No. GOP4719); Acetic Acid Glacial, 99.9% (SRL, Cat No. 41721); Potassium Chloride ACS, 99.5% (SRL, Cat No. 38630); Sodium Phosphate Dibasic Dihydrate extrapure AR, 99.5% (SRL, Cat No. 87258); Potassium phosphate monobasic (Supelco, Cat No. 1.4873.0250); Tris-ACS, 99.9% (SRL, Cat No. 85801); Roswell Park Memorial Institute (RPMI) 1640 medium (Gibco BRL, Cat No. A10491-01); Growth medium for MDA-MB-231 and MDA-MB-468 (HiMedia, Cat No. AT063A-10X1L); Fetal bovine serum (FBS, Gibco BRL, Cat No. 10082-147, 10% v/v); Penicillin-streptomycin-glutamine (Gibco BRL, Cat No. 10378-016, 1% v/v); Gentamicin (Abbott, 50 µg/mL); Trypsin-EDTA (Invitrogen, Cat No. 25200-072); K2-EDTA (K2E) 10.8 mg blood collection tubes (BD Vacutainer, Cat No. 367863); K2 EDTA 2ml vacutainer blood collection tube (BD, Cat No. 367841); K2 EDTA 0.5ml microtainer blood collection tube (BD, Cat No. 365974); 3-(4,5-dimethyl-2-thiazolyl)-2,5-diphenyl-2-H-tetrazolium bromide (MTT) (Sigma-Aldrich, Cat No. M2128); Calcein-AM (Invitrogen, Cat No. C1430, final conc. 1 µM); Annexin-V apoptosis kit (Invitrogen, Cat No. A13199, 2 µL of annexin-V, PI solution conc. 50 µg/mL); RNase A Solution (HIMEDIA, Cat No. DS0003, final conc. 100 µg/mL); Crystal violet (SRL, Cat No. 28376); CYTO-ID Autophagy Detection Kit (Enzo Life Sciences, Cat No. ENZ-51031-0050); 2′,7′-dichlorodihydrofluorescein diacetate (DCFH-DA, Abcam, Cat No. ab113851, final conc. 5 µM); N-acetyl-L-cysteine (NAC) (SRL, Cat No. 47866, final conc. 3 mM); 5,5′,6,6′-tetrachloro-1,1′,3,3′-tetraethylbenzimi-dazoylcarbocyanine iodide (JC-1, Sigma, Cat No. T4069G, final conc. 2 µM); Carbonyl cyanide 3-chlorophenylhydrazone (CCCP) (Sigma, Cat No. 555-60-2, final conc. 50 µM); 4′,6-diamidino-2-phenylindole (DAPI, Invitrogen, Cat No. D1306, final conc. 300 nM); Paraformaldehyde (SRL, Cat No. 94464); Triton X-100 (Sigma, Cat No. 9002-93-1); Bovine serum albumin (BSA) (SRL, Cat No. 85171); Recombinant Alexa Fluor 488 Anti-gamma H2A.X (phospho S139) antibody [EP854(2)Y] (Abcam, Cat No. ab195188); Glycerol (Glycerine) (SRL, Cat No. 62417); Micro 75mmx25mm Super Deluxe 1.10mm Slide (Blue Star); AT hairpin oligonucleotide 5′-A10CGAAGT10-3′ from Barcode biosciences, L-glutathione reduced (Sigma-Aldrich, Cat No. G4251-1G); Seahorse XF Glycolytic Rate Assay Kit (Agilent, Cat No. 103344-100) and Seahorse XF Cell Mito Stress Test Kit (Agilent, Cat No. 103015-100) including Rotenone, antimycin A, oligomycin, FCCP and 2-deoxy-D-glucose; Seahorse XFe24 FluxPak and XF assay medium (Agilent, Cat No. 102342-100); Cyclin B1 Monoclonal Antibody (V152) (Invitrogen, Cat No. MA1-155); Phospho-CDK1 (Tyr15) Monoclonal Antibody (E.658.6) (Invitrogen, Cat No. MA5-15062); CDC25C Monoclonal Antibody (3B11) (Invitrogen, Cat No. H00000995-M01); Recombinant Anti-gamma H2A.X (phospho S139) antibody [N1-431] (Abcam, Cat No. ab303656); LC3A/B Antibody (Cell Signaling Technology, Cat No. 12741); SQSTM1/p62 Antibody (ABclonal, Cat No. A19700); β-Tubulin Antibody (ABclonal, Cat No. A12289); HSP70 Antibody (Santa Cruz Biotechnology, Cat No. sc-32239); HSP90 Antibody (GeneTex, Cat No. GTX109753); Caspase-7 Antibody (Cell Signaling Technology, Cat No. 12827); Goat Anti-Rabbit IgG H&L (HRP) (Abcam, Cat No. ab205718); HRP-conjugated anti-mouse IgG secondary antibody (Invitrogen, Cat No. 31430); Pierce BCA Protein Assay Kit (Invitrogen, Cat No. 23227); Protease and Phosphatase Inhibitor Cocktail (Sigma, Cat No. PPC1010-1ML); PageRuler Prestained Protein Ladder, 10 to 180 kDa (Invitrogen, Cat No. 26616); Cell lysis buffer, SDS-PAGE gels, transfer membrane, blocking reagent and chemiluminescent substrate (Advansta, Cat No. 251010-37); Formic Acid extrapure AR, 98% (SRL, Cat No. 62673); Sequencing grade trypsin, dithiothreitol, iodoacetamide, ammonium bicarbonate, acetonitrile (LC-MS grade); Formaldehyde solution min 37% (Emplura, Cat No. 1.94989.0521); Histosec 60 pastilles (without DMSO) (Sigma-Aldrich, Cat No. 1.01676.2504); Hematoxylin solution (Harris) for microscopy (SRL, Cat No. 40362); Eosin Yellow (water soluble), ACS (SRL, Cat No. 29391); DPX Mountant for histology (SRL, Cat No. 88147); Xylene extrapure AR, ACS (SRL, Cat No. 89159); tert-Butanol (Supelco, Cat No. 8.22264.0521); Cholesterol Clinical Chemistry (Vanguard, Cat No. 300038); Albumin Clinical Chemistry (Vanguard, Cat No. 300046); Urea UV Clinical Chemistry (Vanguard, Cat No. 300042); Alkaline Phosphatase Clinical Chemistry (Vanguard, Cat No. 300045); SGOT Clinical Chemistry (Vanguard, Cat No. 300043); SGPT Clinical Chemistry (Vanguard, Cat No. 300044); Bilirubin T&D Clinical Chemistry (Vanguard, Cat No. 300021A); Creatinine Clinical Chemistry (Medilytic Biomedicals); Glutathione GSH/GSSG Assay Kit (Sigma-Aldrich, Cat No. MAK440-1KT); meta-Phosphoric acid ACS reagent, chips, 33.5-36.5% (Sigma-Aldrich, Cat No. 239275-5G); CD3 Monoclonal Antibody (eBioG4.18 (G4.18)), FITC (Invitrogen, Cat No. 11-0030-82); CD4 Monoclonal Antibody (OX35), PE (Invitrogen, Cat No. 12-0040-82); PE/Cyanine7 anti-rat CD8a Antibody (Biolegend, Cat No. 201716); CD45R (B220) Monoclonal Antibody (HIS24), PerCP-eFluor 710 (Invitrogen, Cat No. 46-0460-82); APC anti-rat CD161 Antibody (Biolegend, Cat No. 205606); 1X RBC lysis solution; Sephadex (Sigma, Cat No. 9041-35-4) Type-I water was used from a Simplicity Water Purification System (Merck-Millipore). All other solvents and reagents were purchased commercially and used without further purification unless specified. All antibodies were used at concentrations instructed by the manufacturers.

### 2.2. Synthesis and isolation of 2,2′-disulfanediyldiphenol

2,2′-Disulfanediyldiphenol (DSDP) was prepared by oxidative coupling of 2-mercaptophenol (2MP). 2MP was dissolved in ethanol to a final concentration of 0.5 mM in total reaction volume. The solution was colourless. Ethanolic solution of MnCl₂ was added to a final concentration of 2.5 mM, and the solution remained colourless.

Aqueous NH₄OH was then added to a final concentration of 1.25 mM under sonication for 5 minutes. The reaction mixture turned light yellow. The reaction was carried out at room temperature and incubated for 30 min under stirring. The reaction mixture was then lyophilised. The lyophilised residue was extracted with n-hexane, and the hexane-soluble fraction containing DSDP was dried by rotary evaporation at room temperature, followed by lyophilization for removing residual hexane. The dried material was dissolved in pure water to give the water-soluble fraction of DSDP and used for biological experiments. For characterisation, the dried material was dissolved in DMSO-d₆ or buffer or pure water depending upon experimental requirement, as indicated in each section.

### 2.3. Physicochemical characterisation

#### Reverse-phase HPLC

Analyses were performed on a Waters HPLC system equipped with a Waters 1525 binary pump and Waters 2489 UV/Vis detector controlled by Empower software and fitted with a Waters C18 column with UV detection at 293 nm and a flow rate of 1.0 mL/min. Isocratic elution was used with 45% water and 55% acetonitrile.

#### ATR-FTIR spectroscopy

Spectra were recorded on a Bruker Tensor 27 by placing the dried sample directly onto the ATR crystal, over 600–4000 cm⁻¹.

#### Mass spectrometry

Negative-mode ESI-MS spectra were acquired on a Waters Xevo Q-TOF from samples at 10 µM in water:methanol (50:50, v/v) containing 0.01% ammonium hydroxide. Solvent blanks were recorded under identical conditions.

#### UV–visible spectroscopy

Absorption spectra were recorded over 200–400 nm on a Thermo Evolution 350 spectrophotometer at 25 °C in a 1 cm path-length quartz cuvette against the corresponding solvent as blank. For the stability study, spectra of DSDP in water were recorded at 0, 6 and 12 h.

#### Nuclear magnetic resonance spectroscopy

¹H, ¹³C, ¹H–¹³C HSQC, ¹H–¹³C HMBC and ¹H–¹H NOESY spectra were recorded on a JEOL 400 MHz NMR instrument at 298 K in DMSO-d₆ or D₂O. Chemical shifts are reported in ppm relative to the residual solvent signal. Acquisition parameters were: ¹H, 256 scans; ¹³C, 2048 scans; HSQC, 16 scans; HMBC, 24 scans; NOESY, 16 scans with a mixing time of 500 ms.

### 2.4. Density functional theory calculations

The geometry of DSDP was optimised by density functional theory at the B3LYP/6-31+G(d,p) level with SMD water solvation. Frequency calculations confirmed that the optimised structure was a true minimum. Frontier molecular orbitals were visualised at an isovalue of 0.02 a.u. using the Gaussian09.

### 2.5. DNA samples and DNA-binding studies

The AT hairpin oligonucleotide 5′-A₁₀CGAAGT₁₀-3′ was obtained from Barcode Biosciences (desalted purification grade) and purified with sephadex column. The lyophilised oligonucleotide was dissolved in buffer, annealed by heating at 95 °C followed by slow cooling to room temperature, and quantified by absorbance at 260 nm.

#### Circular dichroism

CD spectra were recorded over 200–400 nm on a JASCO J-1500 CD spectrometer at 25 °C in a 1 cm path-length cell, with a scan speed of 200 nm/min, a bandwidth of 1 nm and 3 accumulations. AT hairpin DNA (10 µM) was titrated with DSDP to DNA:DSDP molar ratios of 1:2, 1:5 and 1:10 in 10 mM phosphate buffer, pH 7.4. Spectra were buffer-corrected.

#### NMR titration

¹H and ³¹P spectra of the AT hairpin DNA were recorded at 298 K in 95% H₂O +5% D₂O containing 10 mM Tris-HCl, pH 7.4, with 1 mM DNA and 2 mM DSDP. ¹H spectra were acquired at 400 MHz with 256 scans, using water suppression scheme for samples in H₂O. ³¹P spectra were acquired with 1024 scans. ¹H–¹H NOESY spectra were acquired with a mixing time of 400 ms and 16 scans.

#### Isothermal titration calorimetry

Titrations were performed on a Waters TA Instruments Affinity ITC at 25 °C in 10 mM phosphate buffer, pH 7.4, with stirring at 125 rpm. Twenty-seven injections of 1.5 µL at intervals of ∼165 s into a 182 µL cell were performed. DSDP at 1 mM was titrated into 50 µM AT hairpin DNA, and DSDP at 0.5 mM was titrated into 50 µM DNA. A blank titration of DSDP into buffer was performed to determine the heat of dilution. Data were processed with Microsoft excel software.

### 2.6. Cell culture

MDA-MB-231 and MDA-MB-468 human triple-negative breast cancer cells were obtained from NCCS, Pune, and maintained in DMEM supplemented with 10% FBS, 1% PSG and 50 µg/mL gentamicin at 37 °C in a humidified atmosphere containing 5% CO₂. Cells were subcultured at 70–80% confluence using trypsin-EDTA and used between passages 3 and 10.

### 2.7. Cell viability assay

Cells were seeded in 96-well plates at 2 × 10³ cells per well and allowed to adhere overnight. DSDP was added at 0.78 to 100 µM and cells were incubated for 72 h. Followed by washing with PBS, MTT solution was added to a final concentration of 2 mg/mL and plates were incubated for 3–4 h at 37 °C. Formazan crystals were dissolved in DMSO and absorbance was read at 570 nm on a Thermo Multiskan SkyHigh microplate reader. Survival was expressed as a percentage of untreated control. IC₅₀ values were interpolated from nonlinear regression fits.

### 2.8. Ex vivo toxicity in human peripheral blood leukocytes

All experiments with human samples were conducted under the protocol approved by the Institutional Ethics Committee (IEC) of the Chittaranjan National Cancer Institute (CNCI), vide certificate number CNCI-IEC-SG-2020-17, dated 18/06/2020, and written informed consent was obtained. Peripheral blood was collected from 3 healthy volunteer donors. Leukocytes were isolated by RBC lysis and seeded at 1 × 10^5^ in RPMI 1640.

Cells were treated with DSDP at 12.5 to 100 µM for 72 h, stained with Calcein-AM and propidium iodide, and analysed on a BD LSR Fortessa flow cytometer. Lymphocytes and granulocytes were gated by forward and side scatter, and viable cells were defined as Calcein-AM⁺PI⁻.

### 2.9. Irradiation

Cells were irradiated with 1 or 2 Gy using 6 MV X-rays delivered by a Elekta synergy linear accelerator at a dose rate of ∼600 cGy/min, with a source-to-surface distance of 100 cm and a field size of 40 × 40 cm^2^.

### 2.10. Clonogenic survival assay

Cells were seeded as mentioned above and treated with DSDP at 0, 0.25 × IC₅₀ or 0.5 × IC₅₀ for 18 h, then irradiated with 0, 1 or 2 Gy. After 10 days, colonies were fixed with methanol:acetic acid (3:1), stained with 0.5% crystal violet and counted; aggregates of at least 50 cells were scored as colonies. Plating efficiency (PE) was calculated as colonies counted divided by cells seeded. The surviving fraction (SF) was calculated as the PE of the treated sample divided by the PE of the 0 µM control at a given radiation dose. Radiosensitisation at each DSDP concentration was expressed as SF(0 Gy)/SF(2 Gy) or SF(0 Gy)/SF(1 Gy).

### 2.11. Cell cycle analysis

Cells were treated with DSDP at IC₅₀ or 1.5 × IC₅₀ for 8, 16 and 24 h, harvested, washed in PBS and fixed in ice-cold 70% ethanol for 30 min at −20 °C. Fixed cells were washed, treated with RNase A (100 µg/mL) for 15 min and stained with propidium iodide (50 µg/mL) for 5 min in the dark. DNA content was acquired on a flow cytometer and analysed for each sample using FlowJo software. Doublets were excluded by FSC-A/FSC-H gating.

### 2.12. Apoptosis assay

Cells treated as in Section 2.11 were harvested, washed and resuspended in binding buffer, then stained with Annexin V-FITC and propidium iodide according to the manufacturer’s instructions (Invitrogen). Quadrants were set using unstained and single-stained controls and applied identically to all samples.

### 2.13. Measurement of intracellular reactive oxygen species

Cells were treated with DSDP at IC₅₀ for 4, 8, 16 and 24 h, harvested and incubated with DCFDA for 30 min at 37 °C in the dark. DCF fluorescence was acquired in the FITC channel on a flow cytometer. For the antioxidant control, cells were pretreated with 3 mM N-acetylcysteine 1 h before addition of DSDP. Histograms were normalized to mode.

### 2.14. Mitochondrial membrane potential

Cells were treated with DSDP at 1.5 × IC₅₀ for 8, 16 and 24 h, harvested and stained with JC-1 (2 µM) for 20–25 min at 37 °C. CCCP (50 µM, 30 min) was used as a positive control for depolarisation. JC-1 monomer and aggregate fluorescence were acquired in the FITC and PE channels, respectively, on a flow cytometer. Quadrant gates were set using untreated and CCCP-treated samples and applied identically to all samples.

### 2.15. Autophagic flux

Cells were treated with DSDP at 1.5 × IC₅₀ for 4 and 8 h in the absence or presence of chloroquine (30 µM), added during the final 3–4 h of incubation, then stained with Cyto-ID Green according to the manufacturer’s instructions (Enzo) and analysed by flow cytometry in the FITC channel.

### 2.16. Extracellular flux analysis

Oxygen consumption rate (OCR) and extracellular acidification rate (ECAR) were measured on a Seahorse XFe24 analyser (Agilent). Cells were seeded at 4.5 × 10⁴ cells per well in XF24 plates and allowed to adhere overnight. Assays were run in medium provided in the experimental kit. For the Glycolytic Rate Assay, DSDP (IC₅₀ or 1.5 × IC₅₀) or vehicle was injected acutely, followed by rotenone with antimycin A (0.5 µM) and 2-deoxy-D-glucose (50 mM). For the Cell Mito Stress Test, DSDP or vehicle was injected acutely, followed by oligomycin (1.5 µM), FCCP (0.5 µM) and rotenone with antimycin A (0.5 µM).

OCR and ECAR were background-corrected using Seahorse Wave software (v2.6.4). For each well, rates were normalised to the last measurement before DSDP injection and expressed as a percentage of baseline. Respiratory parameters were calculated for each well from the normalised data. Non-mitochondrial respiration was taken as the minimum OCR after rotenone with antimycin A injection. ATP-linked respiration was calculated as the decrease in OCR after oligomycin. Proton leak was calculated as the OCR after oligomycin minus non-mitochondrial respiration. Maximal respiration was calculated as the maximum OCR after FCCP minus non-mitochondrial respiration.

Coupling efficiency was calculated as ATP-linked respiration divided by basal mitochondrial respiration after DSDP injection. Compensatory glycolysis was taken as the maximum ECAR after rotenone with antimycin A addition.

### 2.17. Immunofluorescence detection of γ-H2AX

Cells were grown on glass-bottom dishes, treated with DSDP at 0.5×IC_50_ for 18 h and irradiated with 2 Gy. At 1 h after irradiation, cells were fixed with 4% paraformaldehyde in PBS for 15 min at room temperature, permeabilised using 0.25% Triton X-100 in PBS for 10 min and blocked in 3% BSA in PBS for 1 h at room temperature. Cells were incubated with anti-γ-H2AX antibody (Recombinant Anti-gamma H2A.X (phospho S139) antibody [N1-431], Abcam, Cat No. ab303656; 1:1000) overnight at 4 °C, followed by

Alexa Fluor 488-conjugated secondary antibody at 1:2000 for 1 h at room temperature. Nuclei were counterstained with DAPI (0.5 µg/mL). Images were acquired on an Olympus FV4000 confocal microscope with a 40× objective using identical exposure settings for all conditions.

### 2.18. Label-free quantitative proteomics

Cells were treated with DSDP at 0.5×IC₅₀ for 18 h and irradiated with 2 Gy irradiation. Cells were harvested 24 h after radiation treatment. Cell pellets were lysed in 50 mM ammonium bicarbonate (pH ∼8) containing 0.25% sodium deoxycholate (SDC) on ice for 20–30 min, sonicated (10 s on, 15 s off, 10 cycles on ice), and centrifuged at 16,000×g for 20 min at 4 °C. Protein concentration was determined by BCA assay (Thermo Pierce, 23227). Proteins were precipitated with four volumes of ice-cold acetone overnight at −20 °C, collected by centrifugation at 15,000 rpm for 20 min, and resuspended in 6 M urea in 50 mM Tris-HCl (pH 8.0). Proteins were reduced with 20 mM DTT for 1 h at room temperature and alkylated with 40 mM iodoacetamide for 1 h at room temperature in the dark. Urea was diluted to <1 M with 50 mM Tris-HCl. Proteins were digested with Trypsin Gold (Promega) at a 1:20 (w/w) enzyme:protein ratio for overnight at 37 °C. Digestion was quenched with formic acid (10% v/v), and peptides were desalted by solid-phase extraction (SPE) and dried in a vacuum dryer.

Dried peptides were resuspended in water containing 0.1% formic acid and analysed on an Exion LC system coupled to a SCIEX X500R QTOF system. Peptides were separated on a peptide C18 column maintained at 40 °C at a flow rate of 300 µL/min, using mobile phase A (water with 0.1% formic acid) and mobile phase B (acetonitrile with 0.1% formic acid) over a 45 min gradient. Data were acquired in data-independent acquisition mode (DIA; SWATH-MS).

Raw data were searched against the [UniProtKB Human reference proteome FASTA (UP000005640)] using DIA-NN (v2.7.0) in library-free mode with an in silico predicted spectral library with match-between-runs (MBR) enabled. Carbamidomethylation of cysteine (UniMod:4) was set as a fixed modification, and methionine oxidation (UniMod:35) was included as a variable modification. Precursor (MS1) and fragment (MS2) mass tolerances were automatically calibrated per run by DIA-NN (calibrated around 13–23 ppm for MS1 and 25 ppm for MS2). Peptide and protein identifications were filtered to a 1% false discovery rate (FDR) at both the precursor and protein group levels using target-decoy competition with neural network scoring in DIA-NN, with protein inference performed using proteotypic peptides only (grouped by genes). Label-free quantification was performed using QuantUMS in DIA-NN. Proteins with |log₂ fold change| ≥ 1 and Benjamini–Hochberg adjusted p < 0.05 were considered differentially expressed. Functional enrichment analysis was performed using STRING v12.5 [42] against the 1,963 proteins quantified in the dataset. Three independent biological replicates per condition were analysed across 24 LC-MS/MS runs.

### 2.19. Immunoblotting

Cells were lysed in RIPA buffer containing protease and phosphatase inhibitor cocktail on ice for 30 min, and lysates were clarified by centrifugation at 16,000×g for 20 min at 4 °C. Protein concentration was determined by BCA assay. Equal amounts of protein (50 µg) were resolved on 12% SDS-polyacrylamide gels and transferred to PVDF membranes. Membranes were blocked in 5% BSA in TBST for 1 h at room temperature and probed overnight at 4 °C with primary antibodies against LC3A/B (Cell Signaling Technology, Cat No. 12741), p62/SQSTM1 (ABclonal, Cat No. A19700), β-tubulin (ABclonal, Cat No. A12289), procaspase-7, HSP-90 (GeneTex, Cat No. GTX109753), HSP-70 (Santa Cruz Biotechnology, Cat No. sc-32239), CDC-25C (Invitrogen, Cat No. H00000995-M01), phospho-CDK1 (Tyr15) (Invitrogen, Cat No. MA5-15062), cyclin B1 (Invitrogen, Cat No. MA1-155), γ-H2AX (Abcam, Cat No. ab303656) and β-actin.

After washing, membranes were incubated with HRP-conjugated secondary antibodies goat anti-rabbit IgG H&L (HRP), Abcam, Cat No. ab205718; anti-mouse IgG-HRP and bands were visualised by enhanced chemiluminescence on a Bio-Rad imaging system. β-actin served as the loading control.

### 2.20. Animals and sub-acute toxicity study

All animal procedures were approved by the Institutional Animal Ethics Committee of the Chittaranjan National Cancer Institute (approval number IAEC-1774/SG-13/2026/12, dated 04/07/2026) and conducted in accordance with the Compendium of CCSEA [55] and reported in accordance with the ARRIVE 2.0 guidelines [56]. Female Wistar rats aged 12–14 weeks and weighing 196–238 g at the start of dosing were obtained from CLART and acclimatised for 6 weeks before the study. Animals were housed four per cage at 20–24 °C and 30–70% relative humidity on a 12 h light/dark cycle, with free access to standard pellet diet and water.

Rats were randomly assigned to two groups of four animals: vehicle control and DSDP at 1.4 mg/kg. DSDP was dissolved in 0.9% sterile saline solution and administered via tail vein three times a week for 28 days. The control received 0.9% sterile saline solution on the same schedule. Body weight was recorded on Days 0, 3, 5, 7, 10, 12, 14, 17, 19, 21, 24, 26 and 28. Blood was collected by retro-orbital puncture using a capillary tube on Days 0, 14 and 28 for haematology, serum biochemistry and immunophenotyping. At the end of the study, animals were euthanised in accordance with the CCSEA guidelines, and liver and kidney were collected for glutathione analysis.

### 2.21. Haematology and blood smear examination

Total erythrocyte and platelet counts were determined. Peripheral blood and bone marrow smears were prepared, air-dried and stained with Leishman stain. Differential leukocyte counts were performed by counting 100 leukocytes per smear. The total leukocyte count was estimated from the mean number of leukocytes per 40× field, multiplied by 2000 (×10³ cells/mm³), and is an estimate rather than an analyser value. Smears were examined for abnormalities in erythrocyte size and shape and for bone marrow cellularity.

### 2.22. Serum biochemistry

Blood was allowed to clot at room temperature and serum was separated by centrifugation at 1500 × g for 15 min at 4 °C. Aspartate aminotransferase, alanine aminotransferase, alkaline phosphatase, total and direct bilirubin, albumin, total cholesterol, urea and creatinine were measured using commercial kits (Vanguard Diagnostics) on a Thermo Evolution 350 spectrophotometer according to the manufacturer’s instructions. Aminotransferase and alkaline phosphatase samples were diluted 1:3.33 before assay, and values were corrected accordingly. Bilirubin was determined by the diazo method with bichromatic reading at 535 and 635 nm, applying kit factors of 15 for total and 11 for direct bilirubin. Creatinine was measured by the Jaffe alkaline picrate initial-rate method against a 2 mg/dL standard. Blood urea nitrogen was calculated from serum urea divided by 2.14.

### 2.23. Immunophenotyping of peripheral blood leukocytes

Whole blood collected on Days 0, 14 and 28 was subjected to erythrocyte lysis using RBC lysis buffer, and leukocytes were washed and stained with antibodies against rat CD3 (clone eBioG4.18 (G4.18), FITC; Invitrogen, Cat No. 11-0030-82), CD4 (clone OX35, PE; Invitrogen, Cat No. 12-0040-82), CD8a (PE/Cyanine7; Biolegend, Cat No. 201716), CD45R (clone HIS24, PerCP-eFluor 710; Invitrogen, Cat No. 46-0460-82) and CD161 (APC; Biolegend, Cat No. 205606) for 1 h at room temperature in the dark. Compensation was set using single-stained controls and gate boundaries were defined with fluorescence-minus-one controls. Samples were acquired on a flow cytometer and analysed with FlowJo software V.10.0.0. Lymphocytes were gated by forward and side scatter, and subsets were identified by sequential gating: CD3⁺ T cells, with CD4 and CD8a determined within the CD3⁺ gate; CD45R⁺ B cells within the CD3⁻ fraction; and CD161⁺ NK cells within the CD3⁻CD45R⁻ fraction. Each subset is expressed as a percentage of total lymphocytes. Control and 1.4 mg/kg samples were acquired in a single session at each time point using identical instrument settings and a common gating template.

### 2.24. Tissue glutathione measurement

Liver and kidney were collected at Day 28, rinsed in cold PBS, blotted dry, weighed and snap-frozen in liquid nitrogen. Tissue (45–50 mg) was homogenised in 300 µL of ice-cold buffer (50 mM phosphate, pH 7, 1 mM EDTA) by sonication on ice in short pulses (5 s on, 10 s off), followed by centrifugation at 10,000 × g for 15 min at 4 °C. The supernatant was immediately divided into two aliquots. The GSSG aliquot was treated with the kit scavenger (1-methyl-2-vinylpyridinium triflate) at a 10:1 ratio (supernatant to scavenger) to remove GSH. The total glutathione aliquot received no scavenger. N-ethylmaleimide was not used, and the homogenate was not acidified before splitting.

Both aliquots were deproteinised with freshly prepared 5% (w/w) meta-phosphoric acid (25 µL sample plus 65 µL reagent) and centrifuged at 14,000 × g for 5 min. The supernatant for total glutathione was diluted into 1× assay buffer (5 µL in 620 µL; liver was first diluted 1:2 in homogenisation buffer), and the supernatant for GSSG was diluted 6 µL in 244 µL. Total glutathione and GSSG were measured using the MAK440 kit (Sigma-Aldrich) according to the manufacturer’s instructions, with 400 µL sample and 200 µL working solution per reaction in a 500 µL cuvette. Absorbance was read at 412 nm at 0 and 10 min against a GSH standard curve (0–3 µM). GSH was calculated as total glutathione minus twice GSSG, and the GSH/GSSG ratio was derived for each animal. Glutathione values were normalised to standard BSA. Because tissue glutathione is susceptible to oxidation during processing, all samples within a comparison were collected and processed in parallel, and ratios are interpreted as relative differences between groups rather than against published absolute values.

### 2.25. Statistical analysis

Analyses were performed in GraphPad Prism 8.4.2 (GraphPad Software). Data are presented as mean ± standard deviation, with individual values shown where group sizes permit. Dose–response curves were fitted by nonlinear regression [log(inhibitor) vs. response, variable slope, four parameters, bottom constrained to zero], and IC₅₀ values were compared between curves by the extra sum-of-squares F test. Repeated-measures data from the animal study (body weight, serum biochemistry and immunophenotyping) were analysed by a mixed-effects model (REML) with the Geisser–Greenhouse correction, because of missing values. Four-group comparisons used Dunnett’s multiple comparisons test against control, and two-group comparisons used Šídák’s multiple comparisons test. Seahorse data were analysed by one-way ANOVA followed by Dunnett’s multiple comparisons test within each cell line.

Haematology data were compared by unpaired two-tailed t test with Holm–Šídák correction for the differential leukocyte count. Tissue GSH/GSSG ratios were compared by two-tailed unpaired t test with Welch’s correction. Immunophenotyping data were analysed as described above and adjusted for the number of comparisons performed. All tests were two-tailed, and p < 0.05 was considered significant. Exact p values and the test applied are given in the corresponding figure legends.

## Results

### 3.1. Structural, electronic, and spectroscopic characterization of DSDP

2,2′-Disulfanediyldiphenol (DSDP) was synthesized via base-assisted oxidative dimerization of 2-mercaptophenol and isolated as a water-soluble disulfide fraction (**Supplementary Fig. S1A**). Density functional theory (DFT) optimization [24–26] revealed a non-planar geometry with skewed disulfide dihedral conformation characterized by an S–S bond length of 2.131 Å (**Fig. 1A, B**) and HOMO–LUMO energy gap of 3.667 eV (**Fig. 1B–D**, **Supplementary Fig. S1C** and **Supplementary Table S1**).

**Fig. 1.**
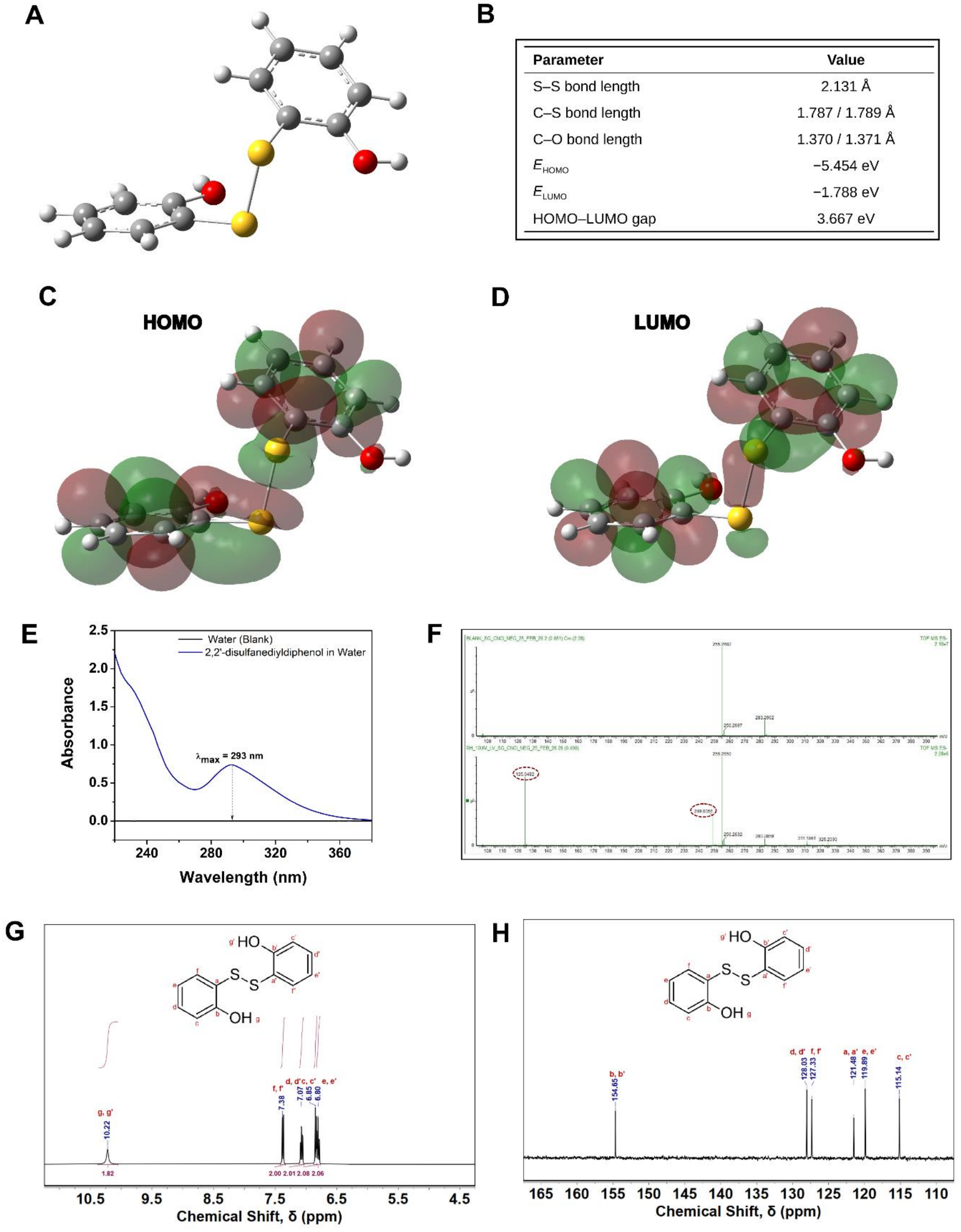
Structural, electronic, and spectroscopic characterization of DSDP. (A) Energy-minimized geometry of DSDP obtained by density functional theory at the B3LYP/6-31+G(d,p) level with SMD water solvation. Carbon is shown in grey, sulfur in yellow, oxygen in red and hydrogen in white. (B) Selected geometric and electronic parameters derived from the optimized structure. (C) Highest occupied molecular orbital (HOMO) and (D) lowest unoccupied molecular orbital (LUMO), plotted at an isovalue of 0.02 a.u. Green and red surfaces denote opposite phases of the wave function. The HOMO–LUMO gap of 3.667 eV is consistent with a kinetically stable molecule. (E) UV–visible absorption spectrum of DSDP in water, recorded over 200–400 nm at 25 °C in a 10 mm quartz cuvette against water as the blank. The absorption maximum at 293 nm is attributed to the π→π* transition of the phenolic aromatic chromophore. (F) Negative-mode ESI-MS spectra of DSDP (10 µM) in water:methanol (50:50, v/v) containing 0.01% ammonium hydroxide; blank solvent (upper panel) and DSDP (lower panel), recorded under identical conditions. The peak at m/z 249.0356 (red circle) is assigned to the deprotonated molecular ion [C₁₂H₁₀O₂S₂ − H]⁻ and the peak at m/z 125.0482 (red circle) to the 2-hydroxybenzenethiolate ion [C₆H₅OS]⁻ formed by S–S bond cleavage. (G) ¹H NMR spectrum (DMSO-d₆, 25 °C, 256 scans): δ_H_ 10.22 (s, 2H, OH, H-g,g’), 7.38 (dd, 2H, H-f,f’), 7.07 (td, 2H, H-d,d’), 6.85 (dd, 2H, H-c,c’), 6.80 (td, 2H, H-e,e’). A single set of signals for both aromatic rings, and the absence of a thiol (–SH) resonance, are consistent with the C₂-symmetric disulfide-linked structure. (H) ¹³C NMR spectrum (DMSO-d₆, 25 °C, 2048 scans): δ_C_ 154.65 (C-b,b’), 128.03 (C-d,d’), 127.33 (C-f,f’), 121.48 (C-a,a’), 119.89 (C-e,e’), 115.14 (C-c,c’). Six aromatic resonances are observed, as expected for the C₂-symmetric disulfide. Lettered assignments correspond to the structures shown in panels G and H.

While this energy gap denotes favorable kinetic stability in solution [27], localization of frontier orbital density across the disulfide bridge and *ortho*-phenolic rings indicates electronic accessibility for intracellular thiol–disulfide exchange [14]. In aqueous solution, DSDP exhibited a characteristic UV–visible absorption maximum at 293 nm (**Fig. 1E**) and remained unchanged over 12 h (**Supplementary Fig. S1B**). Negative-mode electrospray ionization mass spectrometry (ESI-MS) confirmed the molecular formula of DSDP, resolving a deprotonated molecular ion [C₁₂H₁₀O₂S₂ − H]⁻ at *m/z* 249.0356 and [C₆H₅OS]⁻ at *m/z* 125.0482 (**Fig. 1F**). One-dimensional ¹H NMR in DMSO-d₆ displayed a single phenolic hydroxyl singlet at δ 10.22 (2H) and four aromatic proton multiplets at δ 7.38, 7.07, 6.85, and 6.80 (2H each), with complete disappearance of the parent thiol (–SH) resonance (**Fig. 1G**). Consistently, ¹³C NMR resolved six aromatic carbon resonances at 154.65, 128.03, 127.33, 121.48, 119.89 and 115.14 ppm establishing a C₂-symmetric *ortho*-hydroxylated diphenyl disulfide architecture (**Fig. 1H**), further corroborated by 2D NMR, and ATR-FTIR (**Supplementary Figs. S1D–S1G**).

### 3.2. DSDP selectively kills TNBC cells over healthy human leukocytes and enhances clonogenic radiosensitivity

Encouraged from its intriguing structural properties, we evaluated therapeutic potential of DSDP and estimated its antiproliferative potency along with therapeutic selectivity across TNBC lines and primary human WBCs. In 72 h, DSDP reduced cell survival in a concentration-dependent manner on MDA-MB-231 and MDA-MB-468 with IC₅₀ 26.2 and 23.7 μM, respectively (**Fig. 2A**), (**Supplementary Figs. S2A, S2B**). In contrast, *ex vivo* flow cytometric profiling of primary human peripheral blood leukocytes with Calcein-AM/PI staining, after 72 h of DSDP treatment yielded substantially higher IC₅₀ values, 77.2 µM for lymphocytes, 87.8 µM for granulocytes (**Fig. 2B**), (**Supplementary Fig. S2C**) giving selectivity indices of 2.94, 3.26 (lymphocytes) and 3.35, 3.71 (granulocytes) against MDA-MB-231 and MDA-MB-468, respectively.

**Fig. 2.**
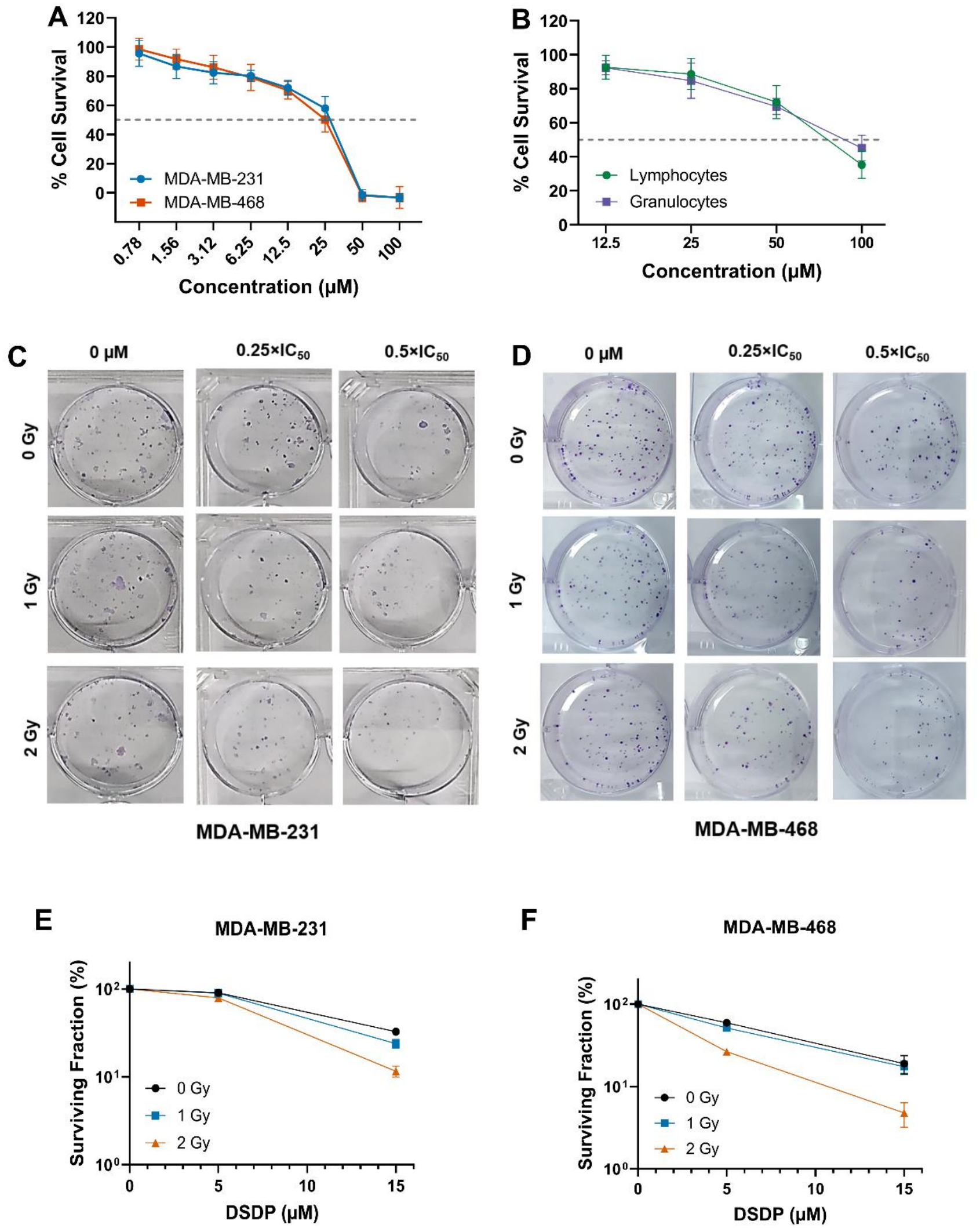
DSDP selectively kills TNBC cells over healthy human leukocytes and enhances clonogenic radiosensitivity. **A)** MDA-MB-231 and MDA-MB-468 cells were treated with DSDP (0.78–100 µM) for 72 h and viability was assessed by MTT assay. Cell survival is expressed as a percentage of untreated control. Lines connect mean values and the dashed line indicates 50% survival. Absolute IC₅₀ values, interpolated from nonlinear regression fits, were 26.2 µM (95% CI: 25.2–36.2) for MDA-MB-231 and 23.7 µM (95% CI: 21.3–25.9) for MDA-MB-468, and did not differ significantly between cell lines (extra sum-of-squares F test, p = 0.89). Data are mean ± SD of replicate wells pooled from three independent experiments. **(B)** Peripheral blood leukocytes from healthy donors were treated with DSDP (12.5–100 µM) for 72 h and viability was measured by Calcein-AM/PI staining with flow cytometry. Lymphocytes (green) and granulocytes (purple) were gated by forward and side scatter, and viable cells defined as Calcein-AM⁺PI⁻. IC₅₀ values were 77.2 µM (95% CI: 65.1–91.4) for lymphocytes and 87.8 µM (95% CI: 73.1 to > 100) for granulocytes, giving selectivity indices of 2.94, 3.26 (lymphocytes) and 3.35, 3.71 (granulocytes) against MDA-MB-231 and MDA-MB-468, respectively. Data are mean ± SD of three independent donors (n = 3). Representative clonogenic assay plates for **(C)** MDA-MB-231 and **(D)** MDA-MB-468 cells treated with DSDP at 0, 0.25×IC_50_ or 0.5×IC_50_ and irradiated with 0, 1 or 2 Gy. Colonies were fixed and stained with crystal violet after 10 days. Surviving fractions for **(E)** MDA-MB-231 and **(F)** MDA-MB-468 cells, derived from colony counts and normalized to the 0 µM control within each radiation dose. Combined treatment reduced survival beyond either modality alone, and the effect was greater in MDA-MB-468 cells. Data are mean ± SD of n=3 independent experiments.

In 10-day clonogenic survival assays [28], combined treatment of DSDP (0.25×IC₅₀ or 0.5×IC₅₀) and X-ray (1 or 2 Gy) suppressed colony formation significantly beyond either treatment alone (**Fig. 2C–F**). At 0.5×IC₅₀ DSDP with 2 Gy irradiation, surviving fractions dropped sharply compared with 2 Gy alone, yielding sensitizer enhancement ratios (SER) [1] of **2.81** in MDA-MB-231 and **3.96** in MDA-MB-468 cells, demonstrating potent radiosensitization across both TNBC subtypes.

### 3.3. DSDP triggers G₂/M cell-cycle arrest, autophagic flux, and intrinsic apoptosis

To define the cellular fate underlying DSDP-induced growth inhibition, we analyzed cell-cycle progression, autophagic vesicle accumulation, and phosphatidylserine externalization by flow cytometry following treatment with DSDP (1.5×IC₅₀). DNA content histograms revealed time-dependent accumulation of cells in the G₂/M phase in both lines, peaking at 16 h (increasing from 10.3% to 32.7% in MDA-MB-231 and from 15.5% to 48.4% in MDA-MB-468; **Fig. 3A** and **Supplementary Fig. S3A**). By 24 h, post-arrest cell fate diverged markedly between the two lines: MDA-MB-231 cells progressed into a prominent hypodiploid Sub-G₁ population (29.5%, vs. 0.35% in control), whereas MDA-MB-468 cells maintained a sustained G₂/M block (40.2%) with minimal Sub-G₁ DNA fragmentation (≤ 3.1%; **Fig. 3A**).

**Fig. 3.**
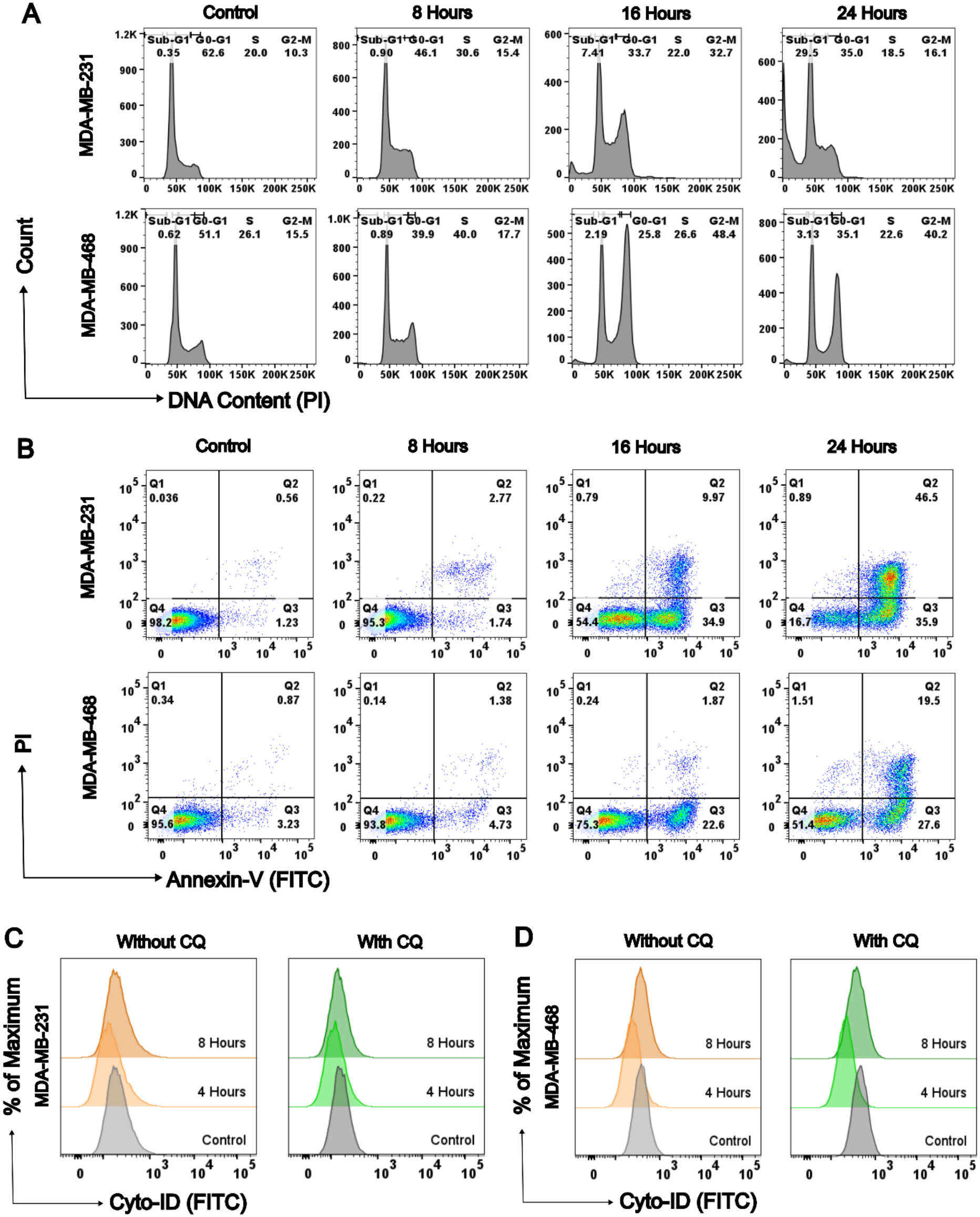
DSDP triggers G₂/M cell-cycle arrest, autophagic flux, and intrinsic apoptosis. **(A)** MDA-MB-231 (upper panel) and MDA-MB-468 (lower panel) cells were treated with DSDP (1.5×IC_50_) for 8, 16 and 24 h or left untreated (Control), fixed in 70% ethanol, stained with propidium iodide and analysed by flow cytometry. Representative DNA content histograms are shown, with the percentage of cells in Sub-G1, G0/G1, S and G2/M indicated above each histogram. DSDP caused time-dependent accumulation in G2/M in both cell lines, peaking at 16 h (MDA-MB-231, 10.3% to 32.7%; MDA-MB-468, 15.5% to 48.4%). In MDA-MB-231 cells this arrest was followed by a marked rise in the Sub-G1 population at 24 h (29.5%), whereas MDA-MB-468 cells showed sustained G2/M arrest (40.2% at 24 h) with minimal Sub-G1 accumulation (≤ 3.1%). **(B)** Cells treated as in (A) were stained with Annexin V-FITC and propidium iodide and analysed by flow cytometry. Representative pseudocolour dot plots are divided into four quadrants: live (Q4, Annexin V⁻/PI⁻), early apoptotic (Q3, Annexin V⁺/PI⁻), late apoptotic (Q2, Annexin V⁺/PI⁺) and necrotic (Q1, Annexin V⁻/PI⁺). Total apoptotic cells (Q2 + Q3) rose from 1.8% to 44.9% at 16 h and 82.4% at 24 h in MDA-MB-231 cells, and from 4.1% to 24.5% at 16 h and 47.1% at 24 h in MDA-MB-468 cells. Necrotic populations remained low (≤ 1.5%). Autophagic flux in **(C)** MDA-MB-231 and **(D)** MDA-MB-468 cells treated with DSDP (1.5×IC_50_) for 4 and 8 h, measured by Cyto-ID green fluorescence and flow cytometry in the absence (left) and presence (right) of chloroquine (30 µM). DSDP treatment increased autophagic flux in both cell lines in a time dependent manner. Representative half-offset histograms are shown, normalized to mode (% of maximum). Data are representative of three independent experiments (n=3).

Concurrently, Cyto-ID green fluorescence profiling in the absence and presence of chloroquine (30 µM) demonstrated enhanced autophagosome accumulation at 4 and 8 h in both cell lines, consistent with early induction of autophagic flux upstream of overt cell death [29,30] (**Fig. 3C, D** and **Supplementary Fig. S3C**). At later timepoints the two lines diverged: LC3-II and p62 accumulated together in MDA-MB-231 cells at 12 and 24 h, indicating reduced autophagic degradation, whereas the rise in LC3-II with a fall in p62 at 24 h in MDA-MB-468 cells remained consistent with sustained flux (**Supplementary Figs. S8A and S8B**). Annexin V-FITC/PI staining further confirmed progressive, time-dependent apoptosis with negligible necrosis (≤ 1.5% across all time points; **Fig. 3B** and **Supplementary Fig. S3B**). Total apoptotic cells rose from 1.8% in controls to 44.9% at 16 h and 82.4% at 24 h in MDA-MB-231 cells, and from 4.1% to 24.5% at 16 h and 47.1% at 24 h in MDA-MB-468 cells (**Fig. 3B**).

### 3.4. Early intracellular ROS generation and mitochondrial membrane depolarization precede cell death

Because DSDP is an aryl disulfide with a HOMO–LUMO energy gap of 3.667 eV and localized frontier orbital density across the disulfide bridge—suggesting propensity for intracellular thiol–disulfide exchange—we quantified intracellular ROS kinetics to elucidate its mechanism of action [31]. Exposure to DSDP (IC₅₀) produced a time-dependent rightward shift in DCF fluorescence that emerged by 4 h and intensified at 8 h in both cell lines (**Fig. 4A** and **Supplementary Fig. S4A**). Pretreatment with the thiol antioxidant N-acetylcysteine (NAC, 3 mM, 1 h) [32] completely abolished the DSDP-induced DCF shift in MDA-MB-231 cells and significantly attenuated it in MDA-MB-468 cells at both 4 and 8 h (**Fig. 4B**), confirming an increase in intracellular ROS that is attenuated by a thiol-containing ROS scavenger.

**Fig. 4.**
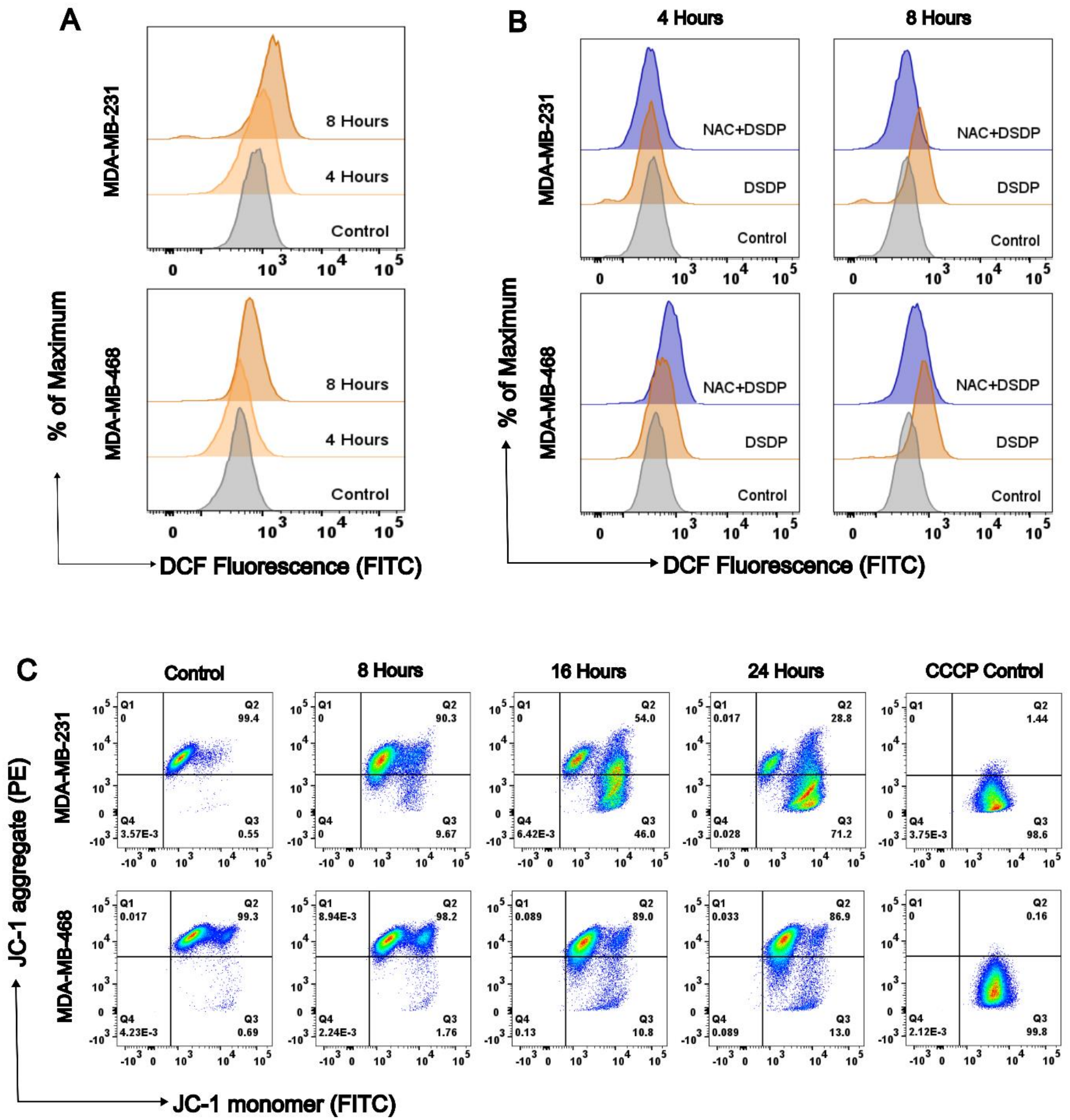
Early intracellular ROS generation and mitochondrial membrane depolarization precede cell death. **A)** MDA-MB-231 (upper panel) and MDA-MB-468 (lower panel) cells were treated with DSDP (IC_50_) for 4 and 8 h or left untreated (Control), stained with DCFDA and analyzed by flow cytometry. Representative half-offset histograms of DCF fluorescence (FITC) are shown, normalized to mode (% of maximum). DSDP caused a time-dependent rightward shift in DCF fluorescence, indicating increased intracellular ROS; the shift was minimal at 4 h, clear at 8 h, and more pronounced in MDA-MB-231 than in MDA-MB-468 cells. **(B)** Cells were either pretreated with N-acetylcysteine for 1 h (NAC, 3 mM) followed by treatment with DSDP (IC_50_) for 4, 8 h, or treated with DSDP alone, or left untreated. Representative histograms show Control (grey), DSDP (orange) and NAC + DSDP (blue). NAC pretreatment reversed the DSDP-induced shift, completely in MDA-MB-231 cells and partially in MDA-MB-468 cells, confirming DSDP elevated intracellular ROS. **(C)** Mitochondrial trans-membrane potential in MDA-MB-231 (upper panel) and MDA-MB-468 (lower panel) cells treated with DSDP (1.5×IC_50_) for 8, 16 and 24 h or left untreated, followed by JC-1 staining and flow cytometry. Carbonyl cyanide 3-chlorophenylhydrazone (CCCP, 50 µM, 30 min) served as a positive control for depolarization. Representative pseudocolour dot plots of JC-1 monomer (FITC) versus JC-1 aggregate (PE) fluorescence are shown. Q2 indicates cells with polarized mitochondria and Q3 cells with depolarized mitochondria; quadrant gates were set using untreated and CCCP-treated cells and applied identically to all samples. DSDP caused a time-dependent increase in depolarized cells that was more pronounced in MDA-MB-231 cells (71.2% at 24 h) than in MDA-MB-468 cells (13.0% at 24 h). Data are representative of three independent experiments (n=3).

JC-1 staining [33] followed by flow cytometry further demonstrated a progressive loss of mitochondrial membrane potential, evidenced by a shift from red J-aggregates to green monomers (**Fig. 4C** and **Supplementary Fig. S4B**). Mirroring their rapid apoptotic commitment, MDA-MB-231 cells exhibited extensive mitochondrial depolarization, increasing from 0.55% (control) to 9.67% at 8 h, 46.0% at 16 h, and 71.2% at 24 h, whereas MDA-MB-468 cells underwent more gradual depolarization reaching 13.0% at 24 h (**Fig. 4C**).

### 3.5. DSDP engages duplex DNA transiently without intercalation while potentiating radiation-induced double-strand breaks

Because DSDP induces cell-cycle arrest, autophagy, and apoptosis alongside an elevation in intracellular ROS, we investigated corresponding effect at the DNA level. DSDP (0.5×IC₅₀, 18 h) induced discrete nuclear γ-H2AX foci [34,35] in both MDA-MB-231 and MDA-MB-468 cells, and markedly increased the number and intensity of γ-H2AX foci when combined with 2 Gy X-ray irradiation (**Fig. 5C** and **Supplementary Fig. S5G**). Next, to determine whether DSDP induced DNA damage by directly interacting with duplex DNA or via ROS, we probed its binding behavior toward a model AT-rich hairpin duplex (5′-A₁₀CGAAGT₁₀-3′) [22] using circular dichroism (CD), multinuclear NMR spectroscopy, and affinity isothermal titration calorimetry (AITC). Titration of DSDP (20–100 µM; DNA:DSDP molar ratios of 1:2, 1:5, and 1:10) into the AT-hairpin duplex induced a concentration-dependent hypochromic decrease in the positive CD bands at ∼223 and ∼286 nm and the negative band at ∼247 nm, without altering peak wavelengths or generating an induced CD signal between 300 and 400 nm (**Fig. 5A**). These spectral features indicate minor local perturbation of base-pair stacking while preserving global right-handed B-form helical geometry and excluding a rigid intercalative binding [36,37].

**Fig. 5.**
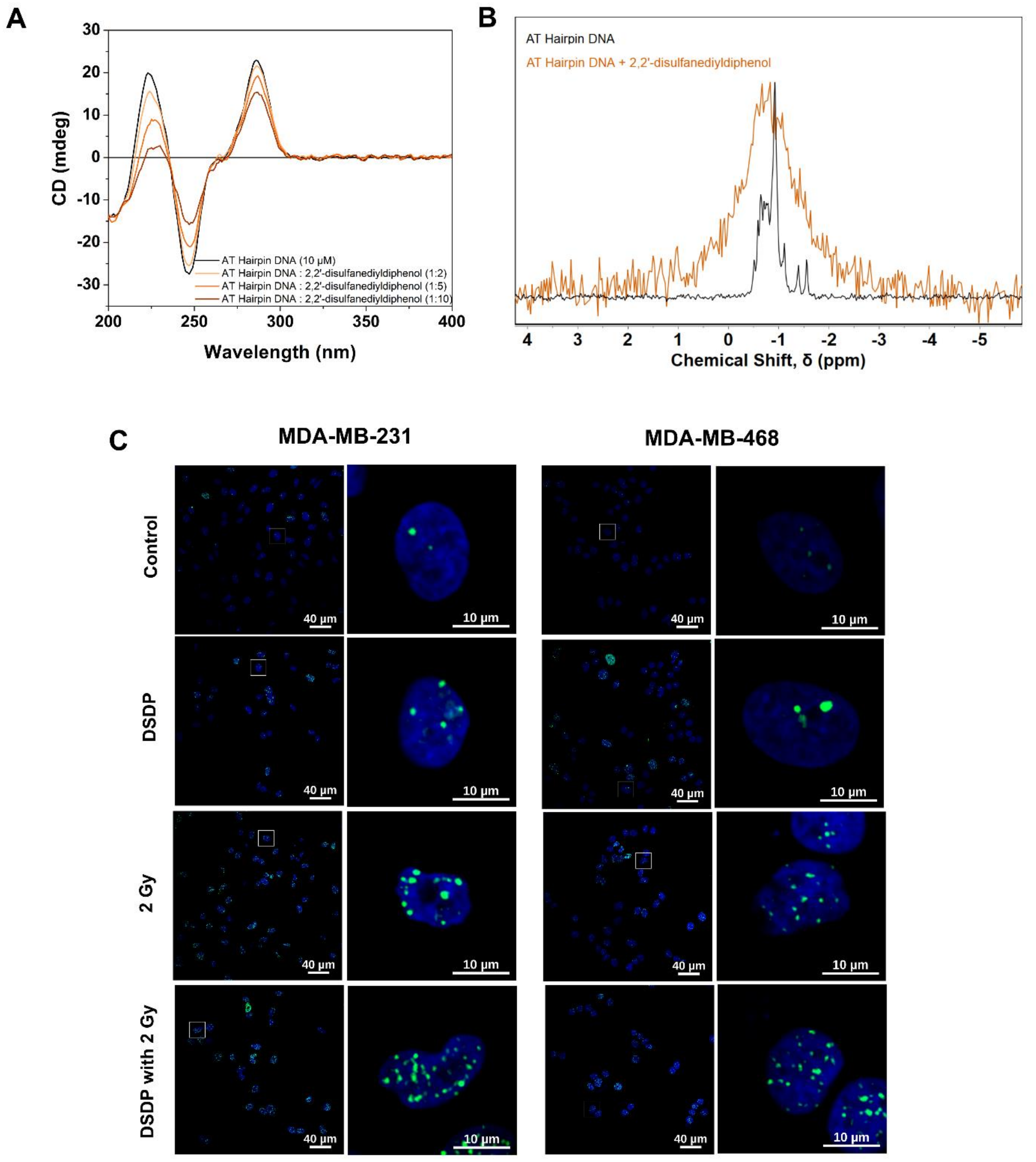
DSDP engages duplex DNA transiently without intercalation while potentiating radiation-induced double-strand breaks. **(A)** CD spectra of the AT hairpin DNA (5′-A₁₀CGAAGT₁₀-3′; 10 µM) in 10 mM phosphate buffer, pH 7.4, alone (black) and in the presence of DSDP at DNA:DSDP molar ratios of 1:2, 1:5 and 1:10 (20, 50 and 100 µM DSDP; light to dark orange), recorded at 25 °C with a quartz cuvette of 10 mm path length. The free hairpin shows positive bands at ∼223 and ∼286 nm and a negative band at ∼247 nm. DSDP caused a concentration-dependent decrease in the intensity of all three bands without significant shifts in band position, indicating perturbation of base stacking and helical conformation without any notable intercalation. **(B)** Superimposed ³¹P NMR spectra (25 °C, 1024 scans) of the AT hairpin DNA (1 mM) alone (black) and with DSDP (2 mM) (orange), recorded in 95% H₂O/5% D₂O containing 10 mM Tris-HCl, pH 7.4. In free DNA the backbone phosphate resonances appear as a partially resolved envelope between approximately −0.34 and −1.75 ppm. With DSDP the resonances broaden substantially and lose resolution (−3.05 to 1.23 ppm) without a significant change in mean chemical shift, consistent with a DSDP–DNA interaction in intermediate exchange on the NMR timescale rather than intercalation. **(C)** Immunofluorescence detection of γ-H2AX foci in MDA-MB-231 and MDA-MB-468 cells treated with (Control), DSDP (0.5×IC_50_, 18 h), 2 Gy X-ray irradiation, or DSDP with 2 Gy, and fixed 1 h after irradiation. Cells were stained for γ-H2AX (green) and counterstained with DAPI (blue). For each condition the left panel shows a representative field with the boxed nucleus which enlarged in the right panel. Number of γ-H2AX foci increased after combined treatment than after either treatment alone in both cell lines. Scale bars, 40 µm (fields) and 10 µm (enlargements). Brightness and contrast were adjusted linearly and applied uniformly across the entire image; no nonlinear adjustments such as changes to gamma settings were made. Images are representative of three independent experiments (n=3).

In ³¹P NMR spectra, addition of DSDP (2 mM) to the AT-hairpin duplex (1 mM) markedly broadened the 24 backbone phosphate resonances from a partially resolved envelope (−0.34 to −1.75 ppm) to an unresolved signal spanning −3.05 to 1.23 ppm without altering the mean chemical shift (**Fig. 5B**), suggesting a weak, transient association with the phosphodiester backbone [38]. Consistently, 2D ¹H–¹H NOESY and AITC measurements confirmed preservation of sequential B-form base stacking, accelerated imino-proton solvent exchange, transient ligand–DNA co-tumbling, and absence of a saturable binding isotherm [39] (**Supplementary Figs. S5A–S5F**). Together, these findings establish that DSDP promotes DNA double-strand break accumulation indirectly through oxidative stress rather than direct DNA adduct formation.

### 3.6. DSDP acutely suppresses glycolysis and impairs mitochondrial bioenergetics

Following the observation of DSDP-mediated mitochondrial membrane depolarization, we investigated its immediate impact on cellular energy metabolism using real-time Seahorse Glycolytic Rate and Cell Mito Stress assays [40,41] after acute injection of DSDP (IC₅₀ or 1.5×IC₅₀). In the Glycolytic Rate Assay, DSDP rapidly decreased both oxygen consumption rate (OCR) and extracellular acidification rate (ECAR) relative to pre-injection baseline (**Fig. 6A–F** and **Supplementary Fig. S6**). Specifically, basal ECAR dropped to 74.8% (IC₅₀) and 76.1% (1.5×IC₅₀) of baseline in MDA-MB-231 cells (**Fig. 6B, C**) and to 76.2% at both concentrations in MDA-MB-468 cells (**Fig. 6E, F**), corresponding to a maximal glycolytic suppression of ∼24.5% at IC₅₀. Moreover, DSDP significantly blunted the compensatory glycolytic surge triggered by complex I/III inhibition with rotenone and antimycin A (Rot/AA) in both MDA-MB-231 and MDA-MB-468 cells (**Fig. 6C, F**).

**Fig. 6.**
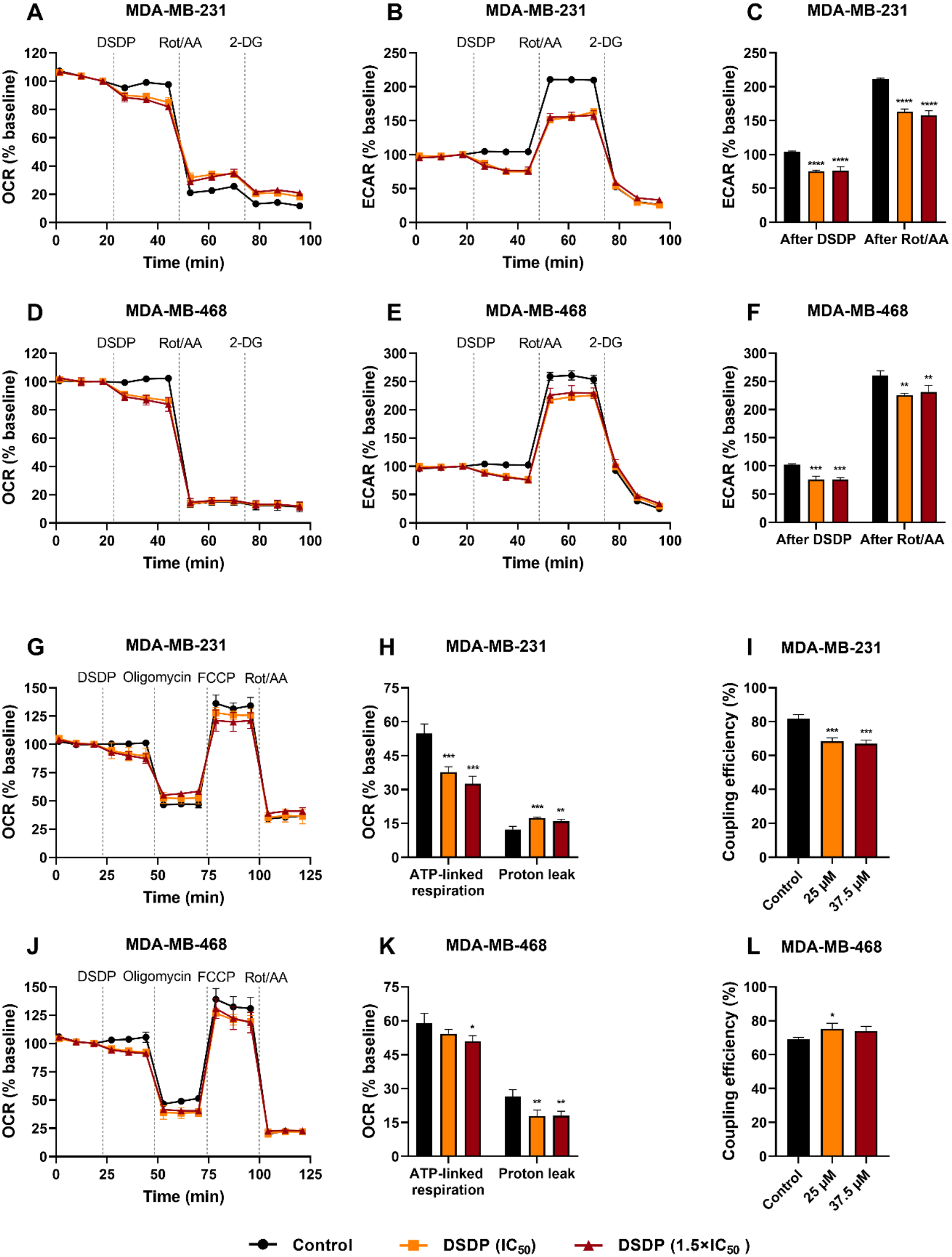
DSDP acutely suppresses glycolysis and impairs mitochondrial bioenergetics. Oxygen consumption rate (OCR) and extracellular acidification rate (ECAR) were measured in MDA-MB-231 (A–C, G–I) and MDA-MB-468 (D–F, J–L) cells on a Seahorse XFe24 analyser. DSDP (IC50, orange; 1.5×IC50, red) or control (black) was injected acutely. Dashed lines indicate injection times, and all rates are expressed as a percentage of the last baseline measurement before DSDP injection. (A–F) Glycolytic Rate Assay, with sequential injection of DSDP, rotenone with antimycin A (Rot/AA) and 2-deoxy-D-glucose (2-DG). **(A, D)** OCR and **(B, E)** ECAR traces. **(C, F)** ECAR after DSDP (last measurement before Rot/AA) and maximal ECAR after Rot/AA (compensatory glycolysis). DSDP reduced ECAR to 74.8% and 76.1% of baseline in MDA-MB-231 cells and to 76.2% at both concentrations in MDA-MB-468 cells, and reduced compensatory glycolysis in both cell lines. (G–L) Cell Mito Stress Test, with sequential injection of DSDP, oligomycin, FCCP and Rot/AA. **(G, J)** OCR traces. **(H, K)** ATP-linked respiration and proton leak, expressed as a percentage of baseline OCR. **(I, L)** Coupling efficiency, calculated as ATP-linked respiration divided by basal mitochondrial respiration after DSDP injection. In MDA-MB-231 cells, DSDP reduced ATP-linked respiration and increased proton leak, lowering coupling efficiency from 81.5% to 68.5% and 67.0%. In MDA-MB-468 cells the reduction in ATP-linked respiration was smaller, proton leak decreased, and coupling efficiency was maintained. Data are mean ± SD (n = 3 wells per group) and are representative of three independent experiments. Statistical comparisons were made within each cell line. *p < 0.05, **p < 0.01, ***p < 0.001, ****p < 0.0001 vs. Control; unmarked bars are not significant (one-way ANOVA followed by Dunnett’s multiple comparisons test)

In the Cell Mito Stress assay, DSDP lowered basal mitochondrial OCR by ∼16.5% relative to baseline across both cell lines (**Fig. 6G, J** and **Supplementary Fig. S6**) while exposing distinct bioenergetic vulnerabilities. In MDA-MB-231 cells, DSDP markedly suppressed ATP-linked respiration (by ∼32–40% relative to control) while increasing proton leak, reducing mitochondrial coupling efficiency [41] from 81.5% in controls to 68.5% (IC₅₀) and 67.0% (1.5×IC₅₀) (**Fig. 6H, I**). Conversely, in MDA-MB-468 cells, DSDP induced a smaller reduction in ATP-linked respiration at 1.5×IC₅₀ (∼14%) alongside decreased proton leak, thereby preserving mitochondrial coupling efficiency (**Fig. 6K, L**). Thus, DSDP inflicts an immediate dual glycolytic and mitochondrial energy crisis, driving severe mitochondrial uncoupling in MDA-MB-231 cells while enforcing bioenergetic cytostasis in MDA-MB-468 cells.

### 3.7. Differential proteomics and immunoblotting reveal stress-response remodeling and checkpoint activation

To define the global molecular networks governing the therapeutic activity of DSDP, including radiosensitization, we performed label-free quantitative proteomics in MDA-MB-231 and MDA-MB-468 cells treated with DSDP (0.5×IC₅₀), 2 Gy X-ray irradiation, or their combination and harvested 24 h post-irradiation (**Fig. 7A–F**, **Supplementary Figs. S7A–S7C**, **Supplementary Table S2** and **Supplementary Table S3** [42]). In MDA-MB-231 cells, DSDP alone prominently induced heat-shock chaperones (HSPA1A, HSPA1B, DNAJB1, BAG3) [43,44] and thioredoxin reductase (TXNRD1) [45] while downregulating α-tubulin (TUBA1A) and HMOX2 (**Fig. 7A**). Whereas 2 Gy irradiation alone upregulated mitochondrial respiratory and antioxidant proteins (VDAC1, VDAC3, NDUFB1, PRDX4, SOD1, MT2A; **Fig. 7B**) [46], combined DSDP and 2 Gy treatment shifted the proteome toward pro-apoptotic mitochondrial release (DIABLO, VDAC1, VDAC2, SERPINB6) [47] while suppressing NADPH- and glutathione-metabolizing enzymes (G6PD, MGST1, NNMT, PYCR2; **Fig. 7C**) [48]. In MDA-MB-468 cells, DSDP alone induced core histones (H2BC13, H3C15, H4C6) along with heat-shock chaperones (HSPA1A, HSPA1B, HSPD1; **Fig. 7D**), and 2 Gy irradiation alone upregulated mitochondrial scaffolding proteins (**Fig. 7E**) whereas combined DSDP with 2 Gy treatment robustly upregulated chromatin- and senescence-associated histones (H2BC13, H3C15, H2AC6, H1-2), mitochondrial prohibitin (PHB1), and nucleophosmin (NPM1) while downregulating the selective autophagy receptor SQSTM1/p62 [49] and mesenchymal cytoskeletal proteins (VIM, CNN3; **Fig. 7F, G**) [50].

**Fig. 7.**
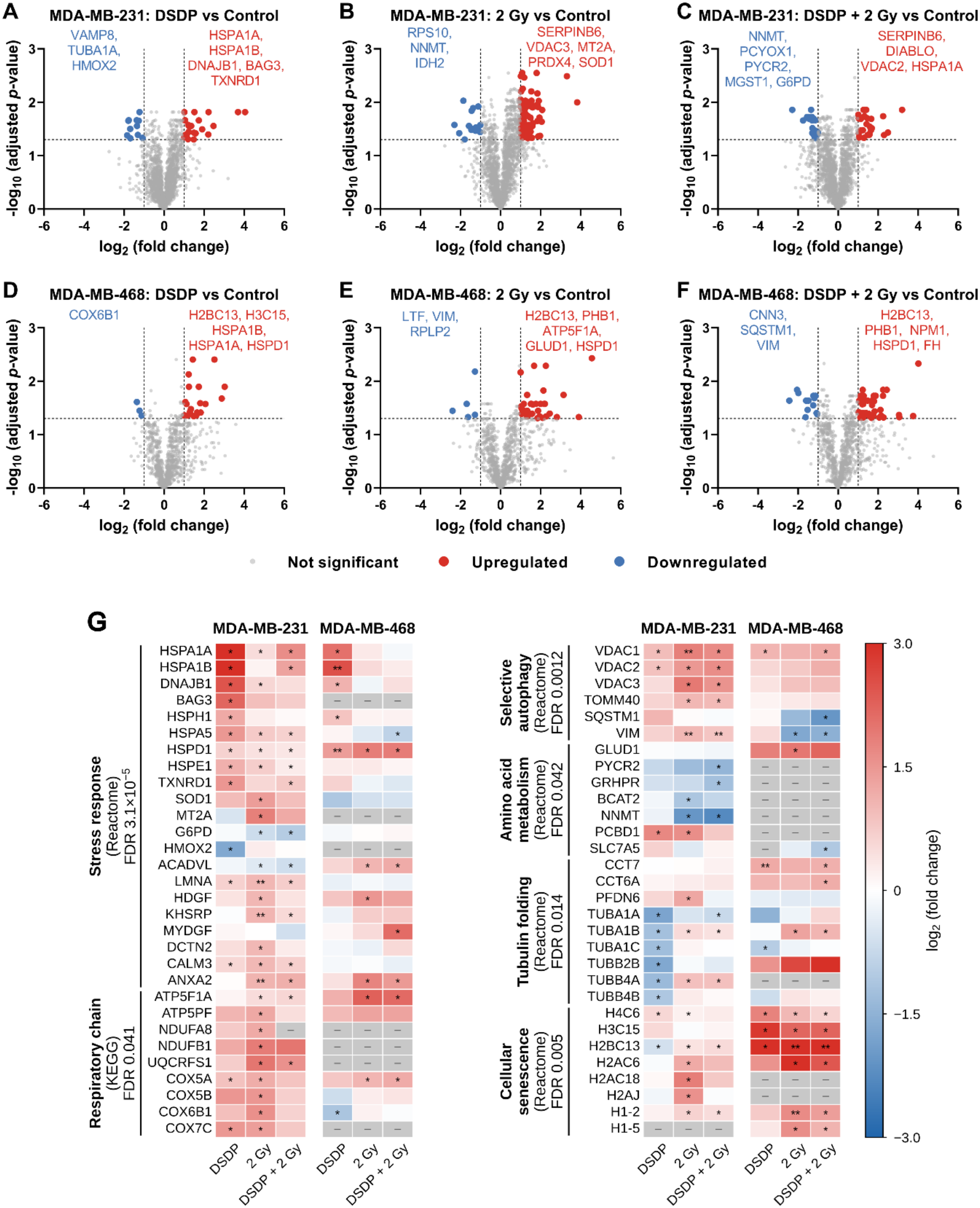
Differential proteomics reveals stress-response remodeling in DSDP- and radiation-treated TNBC cells. Volcano plots of differentially expressed proteins in MDA-MB-231 **(A–C)** and MDA-MB-468 **(D–F)** cells treated with DSDP, 2 Gy X-ray irradiation or DSDP with 2 Gy and each compared with untreated control. Cells were treated with DSDP at (0.5×IC_50_) for 18 h and irradiated with 2 Gy X-rays from a linear accelerator; proteins were harvested 24 h after treatment. Each point represents one protein. Dashed lines mark the cutoffs of |log₂ fold change| = 1 and adjusted p = 0.05. Red and blue points indicate significantly upregulated and downregulated proteins, respectively; grey points are not significant. Selected proteins are labelled by gene symbol. **(G)** Heat map of log₂ fold change for selected differentially expressed proteins across all treatments in both cell lines. Proteins are grouped by function, with the enrichment false discovery rate for each category indicated at the left, and are labelled by gene symbol. Red indicates upregulation and blue downregulation; values beyond ±3 are shown at maximum colour intensity. Grey cells marked with a dash indicate proteins not quantified in that comparison. *adjusted p < 0.05, **adjusted p < 0.01. Data are representative of three independent experiments (n = 3). p-values were calculated and adjusted for multiple testing by the Benjamini–Hochberg method.

Immunoblotting validated these proteomic signatures and resolved downstream checkpoint signaling (**Fig. 8**). DSDP (1.5×IC₅₀, 6–24 h) promoted time-dependent conversion of LC3-I to lipidated LC3-II [29] (**Supplementary Fig. S8A**), decreased β-tubulin levels, and induced progressive loss of procaspase-7 [51] in MDA-MB-231 cell, with no notable change in MDA-MB-468 cells (**Fig. 8C, D**). Consistent with stress-response pathway enrichment, DSDP induced HSP70 alongside sustained HSP90 expression across single and combined treatments, while CDC25C isoforms and inhibitory phosphorylation of CDK1 at Tyr15 [P-CDK1 (Tyr15)] increased in tandem with cyclin B1 accumulation in MDA-MB-468 cells, confirming G₂/M checkpoint activation [52] (**Fig. 8A, B, E** and **Supplementary Figs. S8C–S8F**). Notably, γ-H2AX protein abundance peaked after combined DSDP (0.5×IC₅₀) + 2 Gy irradiation across 1–24 h post-irradiation in both lines (**Fig. 8E** and **Supplementary Figs. S8G and S8H**), corroborating the persistent nuclear γ-H2AX foci observed by confocal microscopy.

**Fig. 8.**
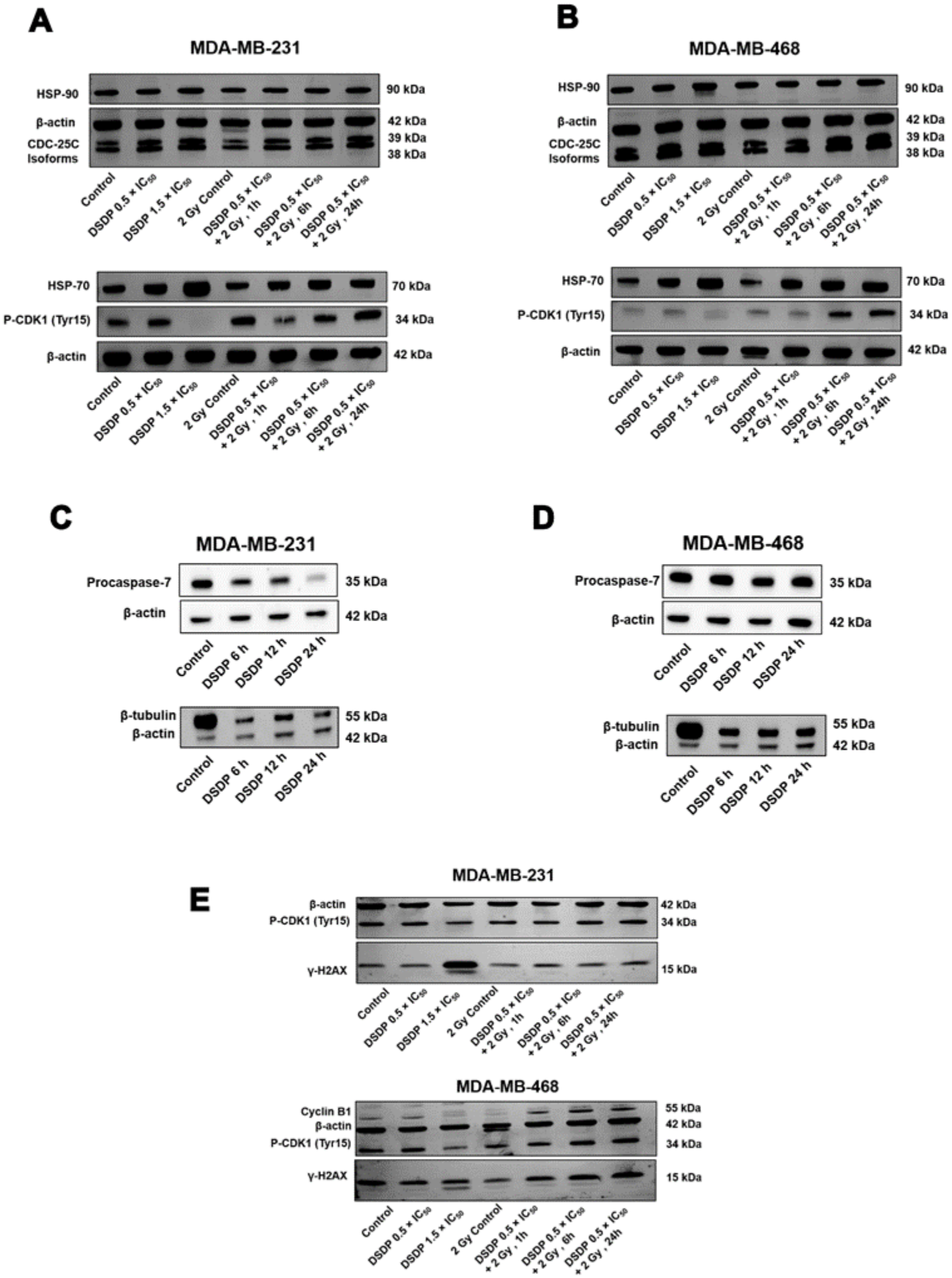
DSDP modulates autophagy, apoptosis and cell cycle checkpoint proteins and enhances the radiation-induced DNA damage response. Immunoblots for HSP-90, CDC-25C isoforms, HSP-70 and phospho-CDK1 (Tyr15) in **(A)** MDA-MB-231 and **(B)** MDA-MB-468 cells treated with DSDP (0.5×IC₅₀ or 1.5×IC₅₀), 2 Gy X-ray irradiation alone, or DSDP (0.5×IC₅₀) followed by 2 Gy and harvested 1, 6 or 24 h after irradiation. Procaspase-7 and β-tubulin in **(C)** MDA-MB-231 and **(D)** MDA-MB-468 cells treated with DSDP (1.5×IC₅₀) for 6, 12 and 24 h or left untreated (Control). Loss of procaspase-7 indicates caspase processing. **(E)** Phospho-CDK1 (Tyr15) and γ-H2AX in MDA-MB-231 cells (upper) and cyclin B1, phospho-CDK1 (Tyr15) and γ-H2AX in MDA-MB-468 cells (lower), treated as in (A, B). γ-H2AX was highest after combined treatment in both cell lines. β-actin served as the loading control throughout and molecular masses are indicated in kDa. Uncropped immunoblots are provided as supporting information: LC3-I/LC3-II and p62 with densitometry in Supplementary Fig. S8A and S8B; HSP-70, β-actin and P-CDK1 (Tyr15) in Supplementary Fig. S8C and S8D; HSP-90, β-actin and CDC-25C in Supplementary Fig. S8E and S8F; and β-actin, P-CDK1 (Tyr15) and γ-H2AX in Supplementary Fig. S8G and S8H. Brightness and contrast were adjusted linearly and applied uniformly across the entire image; no nonlinear adjustments such as changes to gamma settings were made. Blots are representative of three independent experiments (n=3).

### 3.8. Sub-acute intravenous administration of DSDP is well tolerated in female Wistar rats and enhances tissue glutathione reduction

Finally, we evaluated the *in vivo* systemic safety and redox impact of repeated intravenous DSDP administration (1.4 mg/kg, thrice weekly for 28 days) in female Wistar rats. Across 13 longitudinal assessments over 28 days, DSDP-treated rats displayed no notable change in body weight, comparing to control (**Fig. 9A**). At Day 28, total erythrocyte, leukocyte, and platelet counts as well as differential leukocyte percentages (lymphocytes, neutrophils, eosinophils, monocytes) showed no treatment-related alterations (**Fig. 9B–E**), and Leishman-stained peripheral blood and bone marrow smears suggested intact hematopoiesis (**Supplementary Fig. S9**). Longitudinal flow cytometric immunophenotyping at Days 0, 14, and 28 further confirmed that DSDP preserved circulating CD3⁺ T cells, CD4⁺/CD8a⁺ T-cell ratio, CD45R⁺ B cells, and CD161⁺ NK cells (**Fig. 9F–I**).

**Fig. 9.**
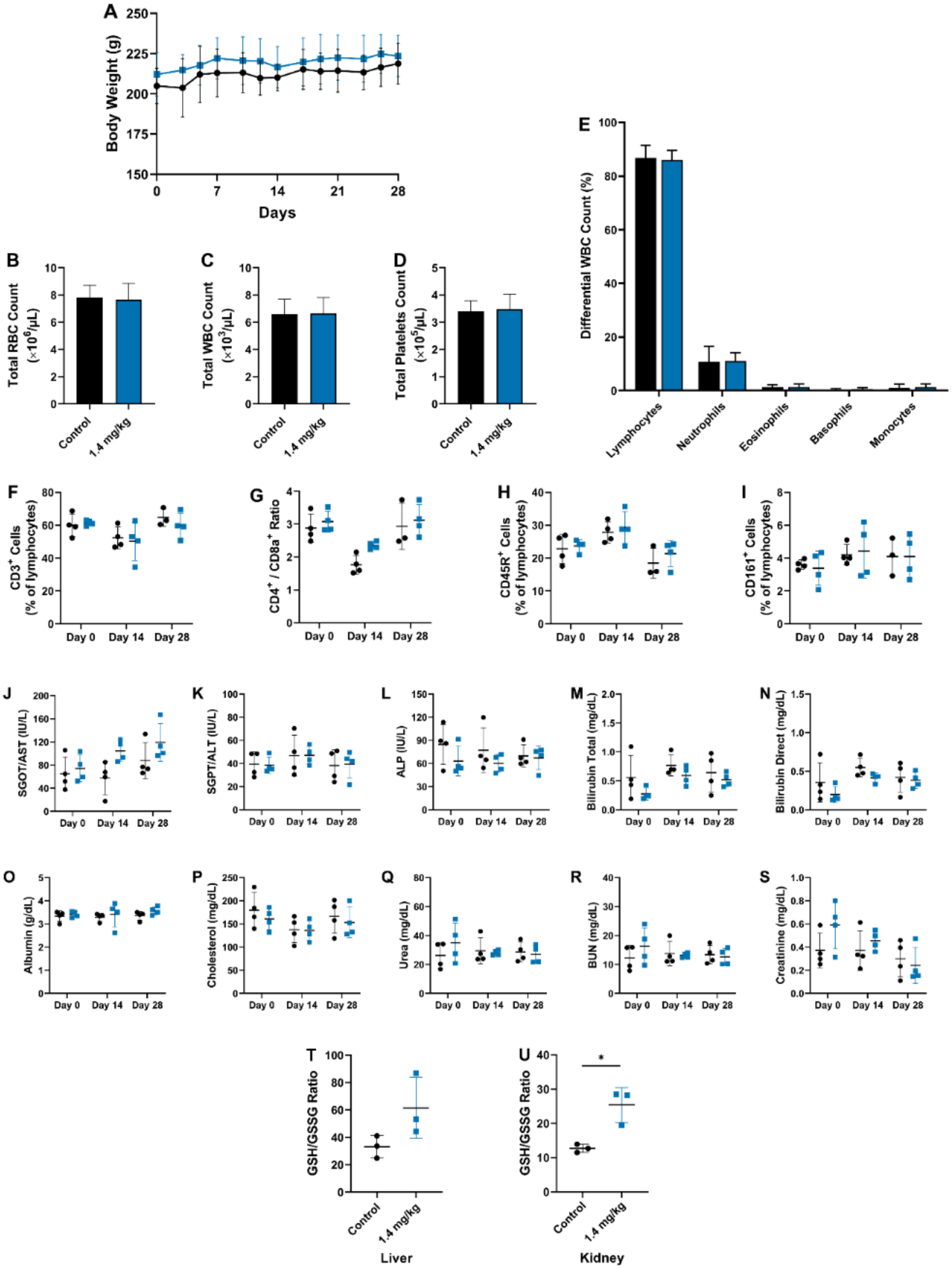
Sub-acute intravenous administration of DSDP is well tolerated in female Wistar rats and enhances tissue glutathione reduction. Female Wistar rats (12 to 14 weeks of age at Day 0) received DSDP in 0.9% sterile saline at 1.4 mg/kg via tail vein or vehicle alone for 28 days. **(A)** Body weight recorded at 13 time points. Results of comprehensive blood count. **(B)** Total erythrocyte, **(C)** leukocyte, **(D)** platelet, and **(E)** Differential leukocyte counts. Basophils were not detected in any sample, consistent with their low frequency in rat peripheral blood. Peripheral blood lymphocyte subsets at Days 0, 14 and 28, determined by flow cytometry with sequential gating within the lymphocyte scatter gate: **(F)** CD3⁺ T cells, **(G)** CD4⁺/CD8a⁺ ratio within the CD3⁺ gate, **(H)** CD45R⁺ B cells within the CD3⁻ fraction and **(I)** CD161⁺ NK cells within the CD3⁻CD45R⁻ fraction, each expressed as a percentage of total lymphocytes. No effect of treatment was detected for any subset (CD3⁺, p = 0.7953; CD4⁺/CD8a⁺ ratio, p = 0.2164; CD45R⁺, p = 0.5282; CD161⁺, p = 0.9870), and no time dependent interaction was observed after treatment. Serum biochemistry at Days 0, 14 and 28: **(J)** AST, **(K)** ALT, **(L)** alkaline phosphatase, **(M)** total bilirubin, **(N)** direct bilirubin, **(O)** albumin, **(P)** total cholesterol, **(Q)** urea, **(R)** blood urea nitrogen and **(S)** creatinine. Values were comparable between groups at all time points, suggesting no treatment related toxicity in liver and kidney. GSH/GSSG ratio; **(T)** liver and **(U)** kidney at Day 28. Both tissues shifted toward a more reduced glutathione pool, reaching significance in kidney and showing a comparable trend in liver, indicating an adaptive antioxidant response rather than oxidative injury. Each symbol represents one animal; lines show mean ± SD. Statistical analysis was performed by mixed-effects model (REML) with Geisser-Greenhouse correction followed by Šídák’s multiple comparisons test (A, F–S), by unpaired two-tailed t test with Holm–Šídák correction (B– E), or by two-tailed unpaired t test with Welch’s correction (T, U); *p ≤ 0.05. No treatment-related change was observed in body weight, haematology, lymphocyte subset distribution or serum biochemistry at any time point.

Serum biochemical panels at Days 0, 14, and 28 revealed no evidence of hepatocellular injury, cholestasis, or nephrotoxicity, with comparable values for AST, ALT, alkaline phosphatase (ALP), total and direct bilirubin, albumin, total cholesterol, urea, blood urea nitrogen (BUN), and creatinine between control and DSDP-treated animals (**Fig. 9J–S**). Remarkably, analysis of tissue redox balance at Day 28 revealed that DSDP shifted the reduced-to-oxidized glutathione (GSH/GSSG) ratio [53,54] toward a more reduced state in both liver and kidney, reaching statistical significance in the kidney with a parallel upward trend in the liver (**Fig. 9T, U**). Together, these data establish that DSDP is systemically biocompatible *in vivo* and elicits an adaptive antioxidant response in healthy organs rather than oxidative injury.

## 4. Discussion

Cellular redox homeostasis sits at the fulcrum of radiobiological response. While chronic, sublethal elevations in free radicals and ROS cause proliferative signaling and genomic instability in aggressive tumors, driving oxidant flux beyond a malignant cell’s buffering capacity converts an oncogenic adaptation into a lethal liability [6,7]. In this study, we demonstrate that the symmetric aryl disulfide DSDP exploits this narrow redox margin to selectively sensitize *TP53*-mutant TNBC cells to ionizing radiation while preserving healthy human leukocytes in vitro and systemic organ function *in vivo*.

A defining translational advantage of DSDP is its selectivity toward malignant cells over healthy human immune compartments. Whereas DSDP inhibited MDA-MB-231 and MDA-MB-468 proliferation with comparable potency (IC₅₀ = 26.2 and 23.7 µM, respectively), primary human lymphocytes (IC₅₀ ≈ 77.2 µM) and granulocytes (IC₅₀ ≈ 87.8 µM) tolerated ∼3- to 3.7-fold higher concentrations without notable depletion. Our computational and biophysical analyses provide a clear structural rationale for the said therapeutic activity. DFT calculations revealed a non-planar, skewed disulfide conformation with frontier orbital density localized across the –S–S– bridge along with *ortho*-phenolic rings, and a HOMO–LUMO gap of 3.667 eV. These properties confer aqueous kinetic stability [27] paired with electronic accessibility for intracellular thiol–disulfide exchange [14]. Crucially, flow cytometric analysis with DCFDA staining demonstrated that DSDP causes intracellular oxidative stress in TNBC cells. Further, CD, ³¹P NMR, 2D NOESY, and AITC experiments established that DSDP preserves global B-form helical architecture and sequential base stacking while interacting only transiently with the negatively charged phosphodiester backbone [36–39]. Therefore, nuclear γ-H2AX DSB accumulation in TNBC cells arises from an early, NAC-attenuated elevation in intracellular ROS coupled with acute bioenergetic stress. Because classical DNA-intercalating radiosensitizers often induce indiscriminate genotoxicity in bone marrow and peripheral leukocytes [17], the non-intercalative profile of DSDP avoids nonspecific toxicity in healthy cells.

Our real-time extracellular flux and flow cytometric studies uncover a dual metabolic mechanism that drives both DSDP monotherapy cytotoxicity and its synergy with X-ray irradiation. Unlike metabolic inhibitors targeting either glycolysis or mitochondrial oxidative phosphorylation alone, which allow metabolically flexible TNBC cells to compensate via the opposing pathway [13], DSDP acutely suppressed basal glycolytic flux (∼24.5%) and basal mitochondrial respiration (∼16.5%) within minutes of exposure while blunting compensatory glycolytic reserve upon complex I/III blockade. Because homologous recombination and non-homologous end-joining repair of radiation-induced DSBs are heavily ATP-dependent [5], this simultaneous restriction of glycolytic and mitochondrial energy supply impairs DNA damage resolution following 2 Gy irradiation, accounting for the persistent γ-H2AX foci and substantial SER values (2.81 in MDA-MB-231 and 3.96 in MDA-MB-468) observed in clonogenic assays at sub-cytotoxic dosing (0.5×IC₅₀).

Comparing two phenotypically distinct *TP53*-mutant TNBC models [20,21] further reveals how mitochondrial coupling efficiency governs cell-fate decisions under combined oxidative and bioenergetic stress. In mesenchymal-like MDA-MB-231 cells, DSDP (1.5×IC₅₀) triggered pronounced mitochondrial proton leak, reduced coupling efficiency (from 81.5% to 67.0–68.5%), extensive mitochondrial membrane depolarization (71.2% at 24 h), and rapid execution of intrinsic apoptosis (82.4% at 24 h) accompanied by procaspase-7 cleavage [51]. Conversely, basal-like MDA-MB-468 cells maintained mitochondrial coupling efficiency and exhibited lower single-agent apoptosis (47.1% at 24 h), instead mounting a pronounced, sustained G₂/M cell-cycle arrest (48.4% at 16 h; 40.2% at 24 h) supported by P-CDK1 (Tyr15) and cyclin B1 regulation [52], cytoprotective autophagic flux (LC3-II accumulation) [29,30], and chaperone induction (HSP70/HSPD1) [43]. Because G₂/M represents the most radiosensitive phase of the cell cycle [55], arresting MDA-MB-468 cells in G₂/M while restricting glycolytic ATP sensitized them even more strongly to 2 Gy X-ray irradiation, explaining why MDA-MB-468 achieved a higher SER (3.96) than MDA-MB-231 (2.81).

Quantitative proteomics and immunoblotting illuminate how DSDP + 2 Gy combination therapy overrides adaptive tumor stress defenses. While DSDP alone induced protective heat-shock chaperones (HSPA1A, HSPA1B, DNAJB1, BAG3) [43,44] and thioredoxin reductase (TXNRD1) [45] as a compensatory stress response, adding 2 Gy irradiation suppressed NADPH- and glutathione-regenerating enzymes (G6PD, MGST1) [48] in MDA-MB-231 cells and depleted SQSTM1/p62 [49] alongside mesenchymal cytoskeletal markers (VIM, CNN3) [50] in MDA-MB-468 cells, locking cells into irreversible oxidative and chromatin-remodeling stress.

Finally, our 28-day sub-acute toxicity study in female Wistar rats demonstrates that repeated intravenous dosing of DSDP (1.4 mg/kg, thrice weekly) elicits no hematological, immunological, hepatic, or renal toxicity. Notably, whereas DSDP overwhelmed redox homeostasis in oxidatively stressed TNBC cells, it shifted the GSH/GSSG ratio toward a more reduced glutathione pool in healthy rat kidney and liver. This divergent redox behavior, pro-oxidant collapse in malignant cells operating near their upper ROS threshold versus adaptive antioxidant reinforcement in normal tissues with intact reducing capacity, is a hallmark of selective redox-active therapeutics [7]. A moderate elevation in intracellular ROS which would otherwise be tolerable or even elicit adaptive glutathione reduction in healthy tissues could selectively eradicate malignant cells when coupled with dual glycolytic and mitochondrial energy restriction, whereas an excessive ROS burst risks indiscriminate systemic toxicity.

In the next phase of our study, we will validate the tumor-inhibitory potential and overall survival in orthotopic TNBC models treated with DSDP alone, as well as in combination with ionizing radiation. We will also evaluate comprehensive pharmacokinetic and tissue biodistribution profiling to optimize dose intervals relative to radiation fractions. By integrating computational analysis, biophysical data, clonogenic assays, real-time bioenergetics, quantitative proteomics, and *in vivo* toxicology, the present study establishes DSDP as a promising therapeutic candidate against TNBC, especially in combination with ionizing radiation.

## Supporting information

Supporting information, including additional datasets for better understanding

## Acknowledgements

The authors gratefully acknowledge the Chittaranjan National Cancer Institute (CNCI), Kolkata, for funding and instrumental support, as well as the Department of Radiation Oncology, CNCI, for providing technical assistance and access to the irradiation facility. Authors also acknowledge the Central Instrumentation Facility (CIF) at CSIR–Indian Institute of Chemical Biology (CSIR-IICB), Kolkata, for access to NMR, FT-IR, and ITC instrumentation; the Central Scientific Services (CSS) at the Indian Association for the Cultivation of Science (IACS), Kolkata, for circular dichroism (CD) and Seahorse Analyzer facilities; the Bose Institute, Kolkata, for mass spectrometry support and Sciex India Private Limited for providing the proteomics facility and analysis support. Authors further acknowledge the National Centre for Cell Science (NCCS), Pune, India, for providing the cell lines, and the Centre for Laboratory Animal Research and Training (CLART), West Bengal Livestock Development Corporation Ltd., for supplying the Wistar rats used in this study. Finally, the authors thank Dr. Uttam Pal (S. N. Bose National Centre for Basic Sciences, Kolkata, India) for assistance with in silico data analysis, and Mr. Rupankar Ghosh and Mr. Subhajit Bhowmik (CNCI) for technical and experimental support.

## Author contributions: CRediT

**Oyendrila Ghosh:** Data curation; Formal analysis; Investigation; Software; Methodology; Validation; Visualization; Writing – original draft; Writing – review and editing. **Sougata Mondal:** Data curation; Formal analysis; Methodology; Validation; Writing – review and editing. **Bidisha Maiti:** Formal analysis; Methodology; Validation; Writing – review and editing. **Pratima Jana:** Formal analysis; Methodology; Validation; Writing – review and editing. **Subhankar Manna:** Formal analysis; Methodology; Validation; Writing – review and editing. **Supratim Ghosh:** Conceptualization; Data curation; Formal analysis; Funding acquisition; Investigation; Methodology; Project administration; Resources; Software; Supervision; Validation; Visualization; Writing – original draft; Writing – review and editing.

## Ethics declaration

All experiments with human samples were conducted under the protocol approved by the Institutional Ethics Committee (IEC) of the Chittaranjan National Cancer Institute (CNCI), vide certificate number CNCI-IEC-SG-2020-17, dated 18/06/2020, and written informed consent was obtained. All animal procedures were conducted in accordance with the Institutional Animal Ethics Committee (IAEC) of the Chittaranjan National Cancer Institute (CNCI), Kolkata, India, and approved by the Committee for Control and Supervision of Experiments on Animals (CCSEA), vide certificate no. IAEC-1774/SG-13/2026/12, dated, 04/07/2026, and reported in accordance with the ARRIVE guidelines.

## Declaration of generative AI use

During the preparation of this manuscript, the authors used Claude (Anthropic) and Google AI for assistance in refinement and language clarity. After using these tools, the authors reviewed and edited the content as needed and take full responsibility for the content of the manuscript for publication.

## Data availability

Mass spectrometry proteomics data have been deposited to the ProteomeXchange Consortium via the PRIDE partner repository with the dataset identifier PXD088594. In the proteomics dataset, the file names NT, RH, 2Gy, and R2G correspond to untreated control, DSDP (0.5×IC₅₀), 2 Gy X-ray irradiation, and their combination, respectively. All other data supporting the findings of this study are available from the corresponding author upon reasonable request.

## Appendix A. Supplementary data

Supplementary data to this article can be found online, including Supplementary Figs. S1–S9 and Supplementary Table S1-S3.

