## Supporting information, including additional datasets for better understanding for "A redox-active aryl disulfide, 2,2′-disulfanediyldiphenol, demonstrates selective cytotoxicity against triple-negative breast cancer cells and enhances ionizing radiation response"

**Corresponding Author.** Supratim Ghosh*. Department of Anti-Cancer Drug Development and Chemotherapy, Chittaranjan National Cancer Institute, 37, S. P. Mukherjee Road, Bhowanipore, Kolkata 700026, West Bengal, India. E-mail: supratimghosh@cnci.ac.in

### Supplementary Figure S1.

**A.**

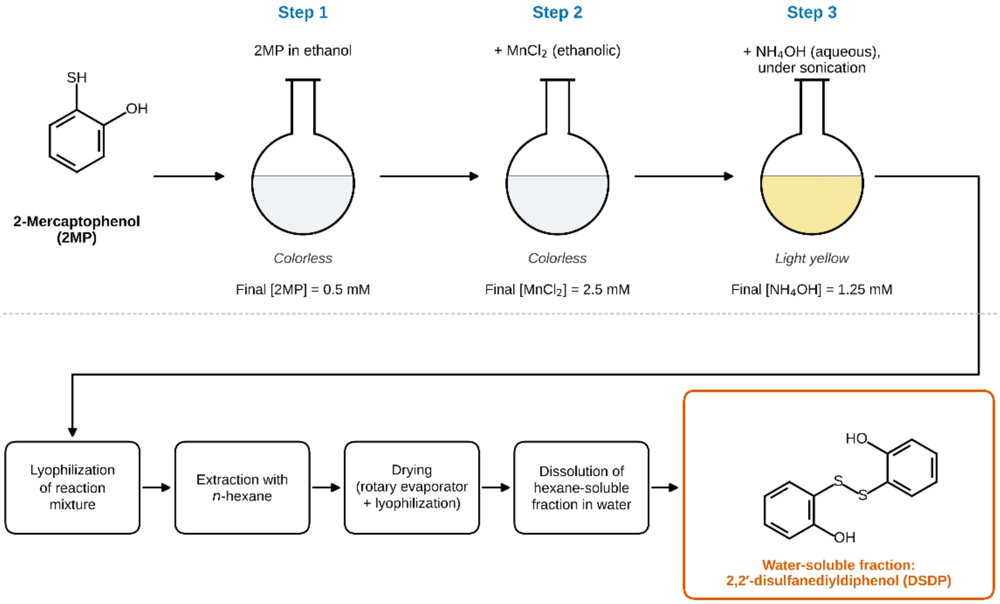


**Fig. S1A.** Schematic work flow of DSDP synthesis and isolation.

**B.**

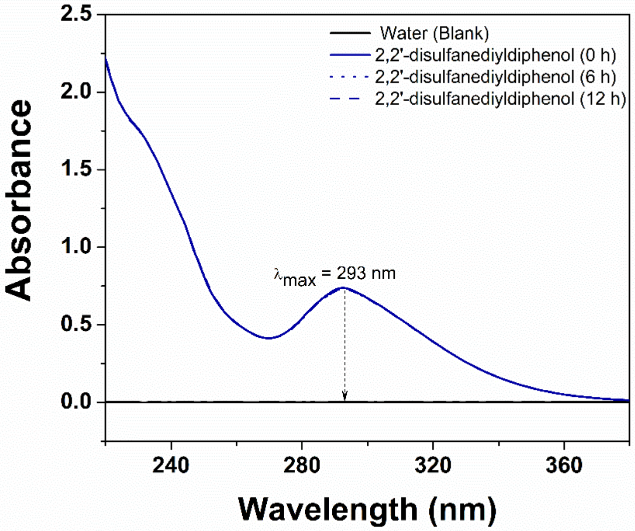


**Fig. S1B.** UV–visible absorption maximum of DSDP at 293 nm remain unchanged over 12 h indicating its stability in aqueous solution.

**C.**

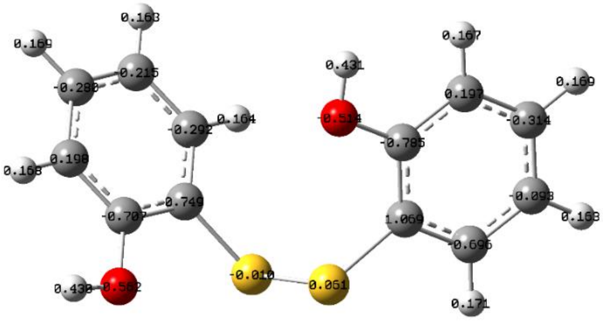


**Fig. S1C.** Mulliken charge distribution of DSDP.

**D.**

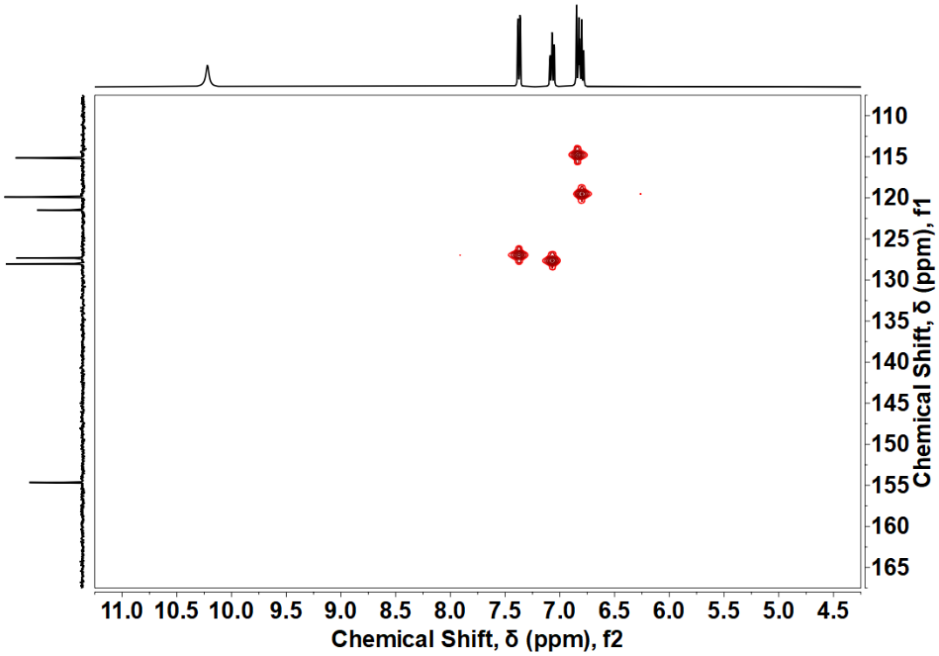


**Fig. S1D.** $^1H$–$^{13}C$ HSQC spectrum of DSDP (DMSO-$d_6$, 25 °C; 16 scans) confirmed four protonated aromatic carbons (C-c, C-d, C-e, C-f). No correlations were observed for δC 154.65 and 121.48, confirming them as the quaternary C–OH and C–S carbons.

**E.**

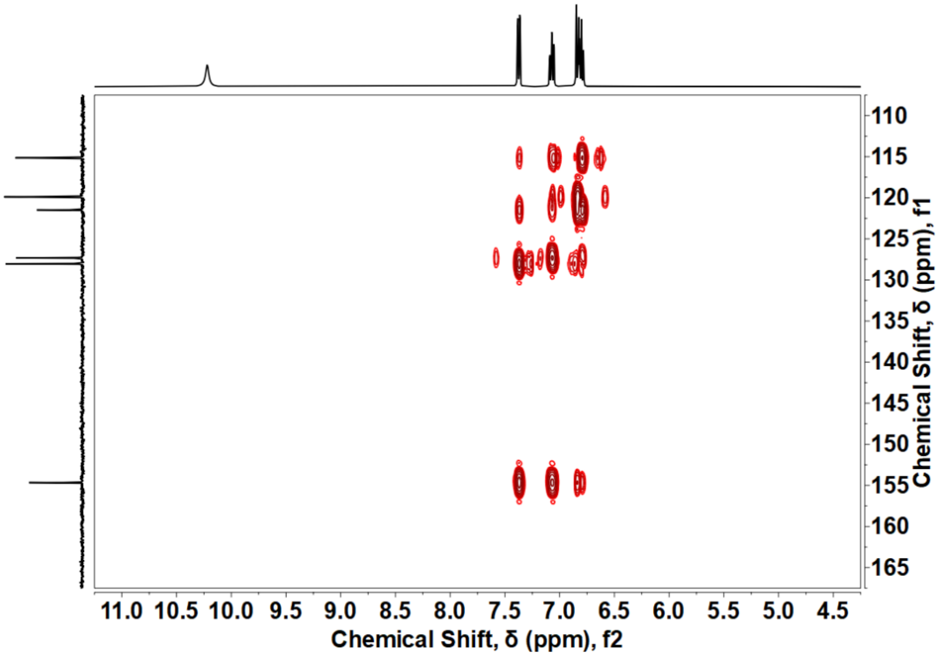


**Fig. S1E.** $^{1}H$–$^{13}C$ HMBC spectrum of DSDP (DMSO-$d_6$, 25 °C; 24 scans) showed correlations of C–OH with H-d and H-f, and of C–S with H-c and H-e, establish 1,2-substitution of the hydroxyl and disulfide groups on each ring.

**F.**

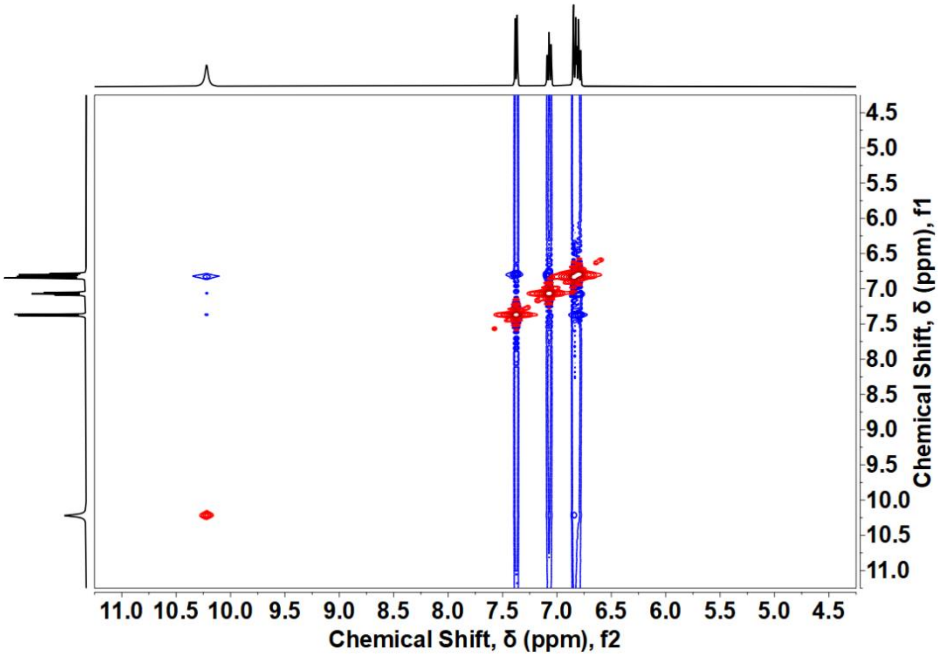


**Fig. S1F.** $^{1}H$–$^{1}H$ NOESY spectrum of DSDP (DMSO-$d_6$, 25 °C; 16 scans, $\tau_{mix}$ = 500 ms) confirmed the position of the OH group and also supported the 1,2-disubstituted ring.

**G.**

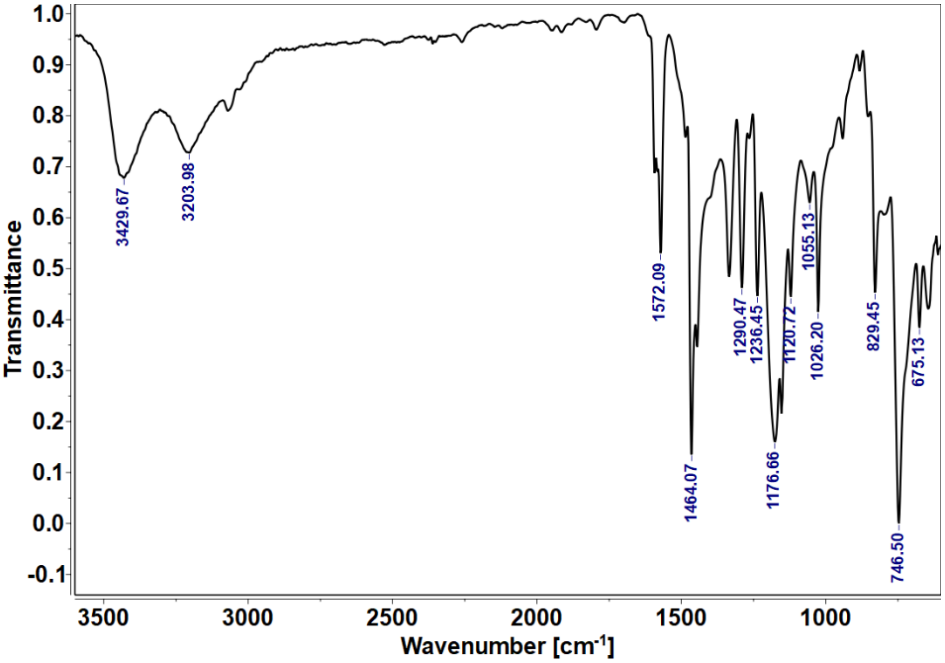


**Fig. S1G.** ATR-FTIR spectrum of DSDP showed loss of S–H stretching band at ~2527 $cm^{-1}$, confirms DSDP formation through a disulfide linkage.

### Supplementary Figure S2.

**A.**

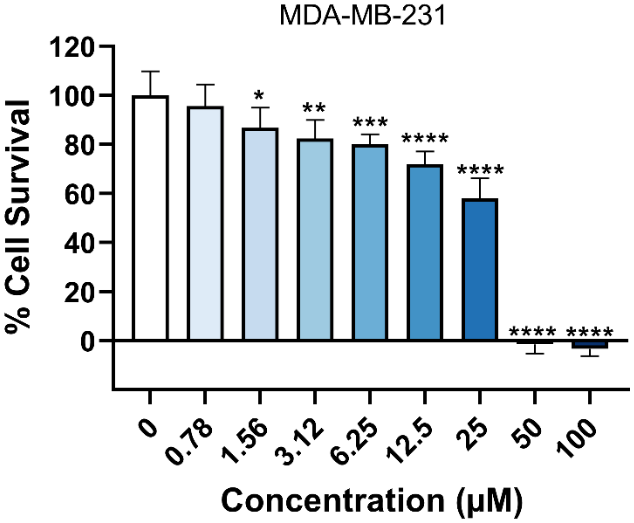


**B.**

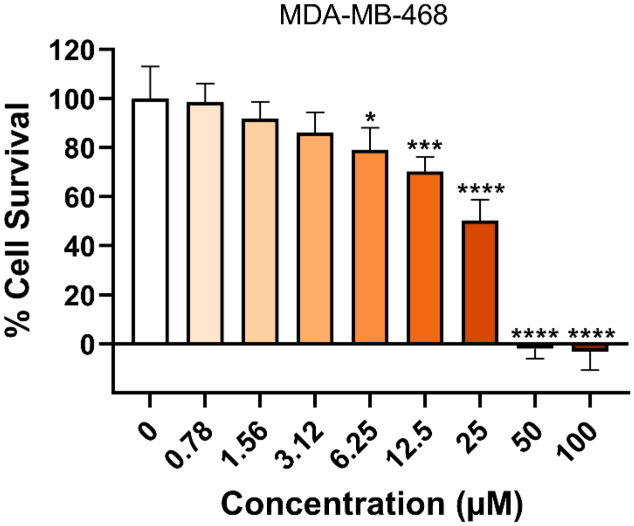


**Fig. S2.** Cell viability assay of **(S2A)** MDA-MB-231 and **(S2B)** MDA-MB-468 cells after 72 hours of DSDP treatment, analyzed by MTT assay. Data are represented as mean ± SD (n=3); *$p < 0.05$, **$p < 0.01$, ***$p < 0.001$, ****$p < 0.0001$ vs. untreated control; unmarked bars are not significant (Welch’s ANOVA followed by Dunnett’s T3 multiple comparisons test).

**C.**

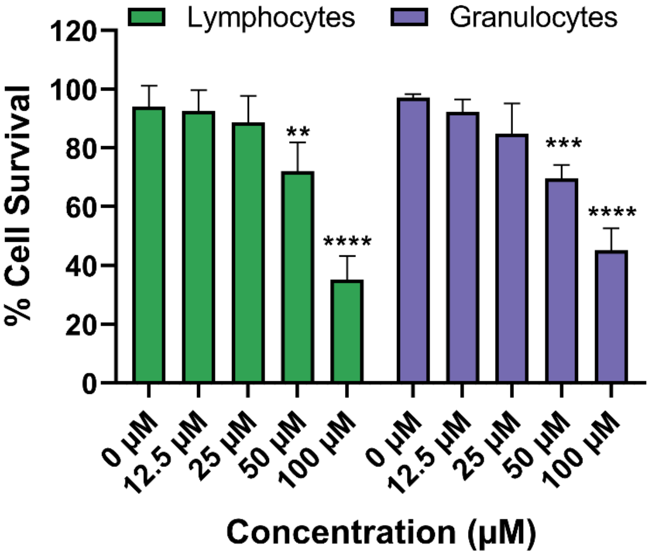



**Fig. S2C.** Ex vivo toxicity of DSDP on healthy human leukocytes. Peripheral blood WBCs from healthy donors were treated with the compound (12.5–100 µM) for 72 h. Viability was measured by Calcein-AM/PI staining and flow cytometry. Data are represented as mean ± SD (n=3). Statistical significance was determined by two-way ANOVA followed by Dunnett’s multiple comparisons test vs. 0 µM (**$p < 0.01$, ***$p < 0.001$, ****$p < 0.0001$; unmarked bars are not significant). Lymphocytes and granulocytes did not differ significantly at any concentration (Šídák’s multiple comparisons test).

### Supplementary Figure S3.

## A.

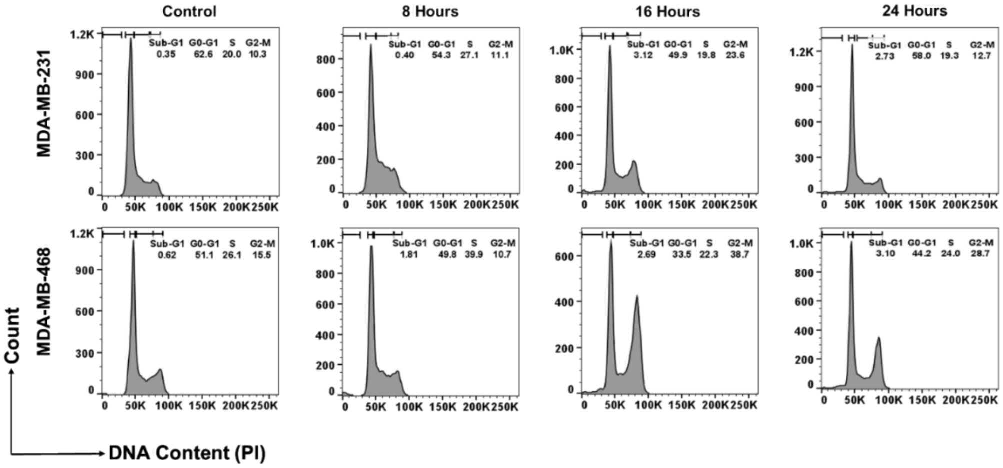



**Fig. S3A.** DSDP induces G2/M arrest in MDA-MB-231 and MDA-MB-468 cells, treated with DSDP ($IC_{50}$) for 8, 16 and 24 h comparing to untreated control. In MDA-MB-231 cells, DSDP caused a transient G2/M accumulation at 16 h (10.3% to 23.6%) that returned towards control levels by 24 h (12.7%). In MDA-MB-468 cells, DSDP caused stronger G2/M arrest at 16 h (15.5% to 38.7%) which remain persisted at 24 h (28.7%). Sub-G1 populations stayed low in both cell lines (≤3.1%). Data are representative of three independent experiments (n=3).

## B.

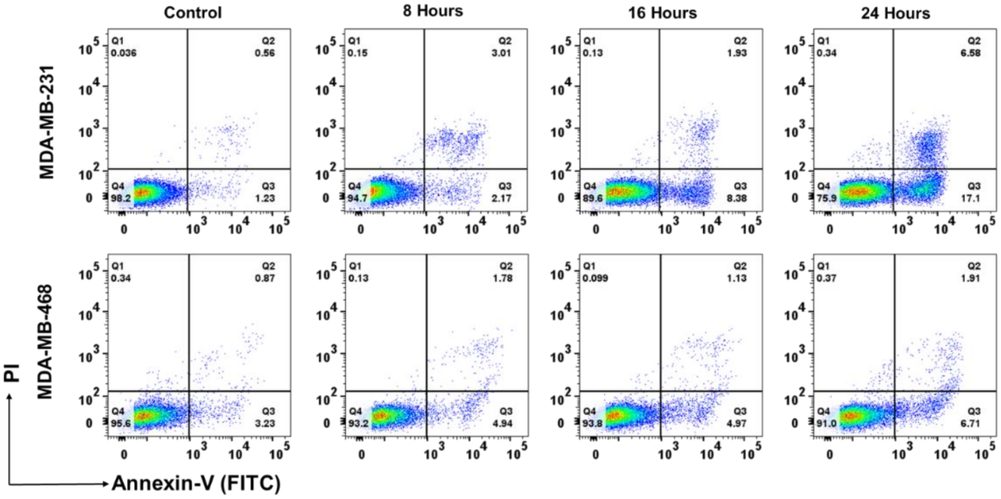



**Fig. S3B.** DSDP induces time-dependent apoptosis in MDA-MB-231 and MDA-MB-468 cells, treated with DSDP ($IC_{50}$) for 8, 16 and 24 h comparing to untreated control. In MDA-MB-231 cells, DSDP increased total apoptotic cells (Q2 + Q3) in a time-dependent manner, from 1.8% to 10.3% at 16 h and 23.7% at 24 h. MDA-MB-468 cells showed only a modest increase, from 4.1% to 8.6% at 24 h. Necrotic populations stayed low in both cell lines (≤0.4%). Data are representative of three independent experiments (n=3).

**C.**

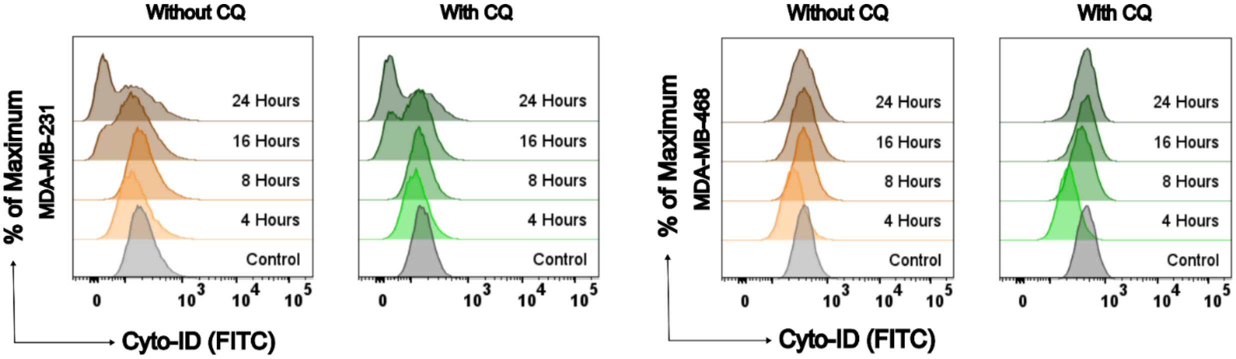


**Fig. S3C.** Autophagosome accumulation in MDA-MB-231 and MDA-MB-468 cells treated with DSDP ($1.5 \times IC_{50}$) for 4, 8, 16 and 24 h comparing to untreated control in absence and presence of chloroquine. Cyto-ID fluorescence increased with time in both cell lines, and the signal was further increased by CQ co-treatment, consistent with ongoing autophagic flux rather than a block in autophagosome clearance. Data are representative of three independent experiments (n=3).

In MDA-MB-231 cells a distinct low-fluorescence population appeared at 16 and 24 h. Gates were set once on untreated cells and applied identically to all samples, and the timing of this population coincides with the loss of mitochondrial membrane potential and the rise in Annexin $V^+$ and Sub-G1 cells shown in Fig. 3A, 3B and Fig. 4C, indicating dye loss from apoptotic cells rather than a change in autophagosome content. The corresponding population was not observed in MDA-MB-468 cells, which showed minimal Sub-G1 accumulation over the same period.

### Supplementary Figure S4.

**A.**

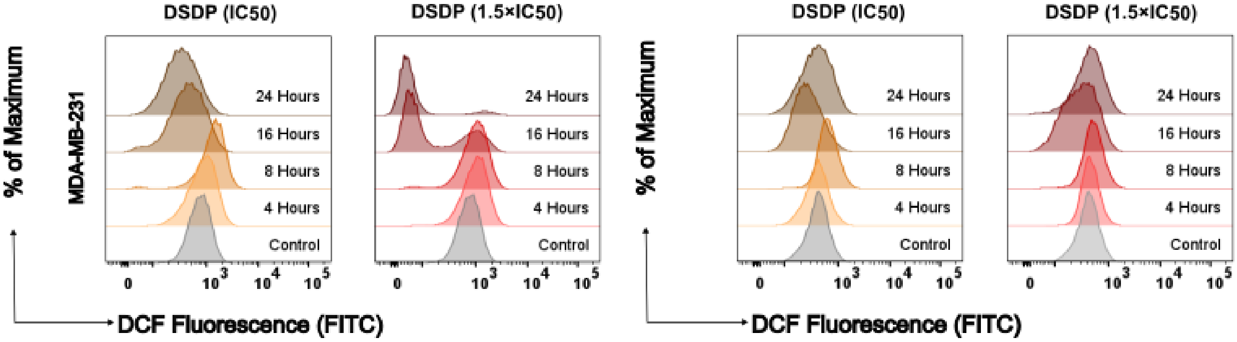


**Fig. S4A.** DSDP induces early intracellular ROS level in MDA-MB-231 and MDA-MB-468 cells treated with DSDP ($IC_{50}$, orange; 1.5×$IC_{50}$, red) for 4, 8, 16 and 24 h comparing to untreated control. A rightward shift of DCF fluorescence indicates increased intracellular ROS. DSDP caused an early, transient increase in DCF fluorescence (4–8 h). At 16–24 h, a distinct DCF-low bimodal population appeared in MDA-MB-231 cells at higher dose of DSDP while in lower dose MDA-MB-231 and in both doses MDA-MB-468, cells shifted left and broadened as a single population, with no distinct DCF-low peak, likely reflecting dye loss from damaged or dying cells rather than reduced ROS. Data are representative of three independent experiments (n=3).

**B.**

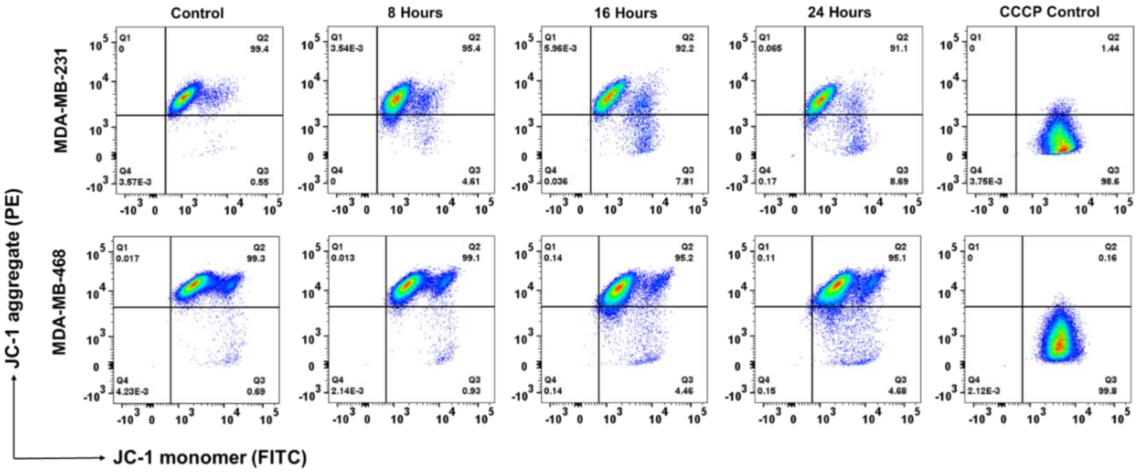


**Fig. S4B.** Effect of DSDP on mitochondrial membrane potential in MDA-MB-231 and MDA-MB-468 cells, treated with DSDP ($IC_{50}$) for 8, 16 and 24 h comparing to untreated control. DSDP ($IC_{50}$) caused only a small increase in depolarised cells in MDA-MB-231 (8.7% at 24 h) and MDA-MB-468 cells (4.7% at 24 h). Data are representative of three independent experiments (n=3).

### Supplementary Figure S5.

**A.**

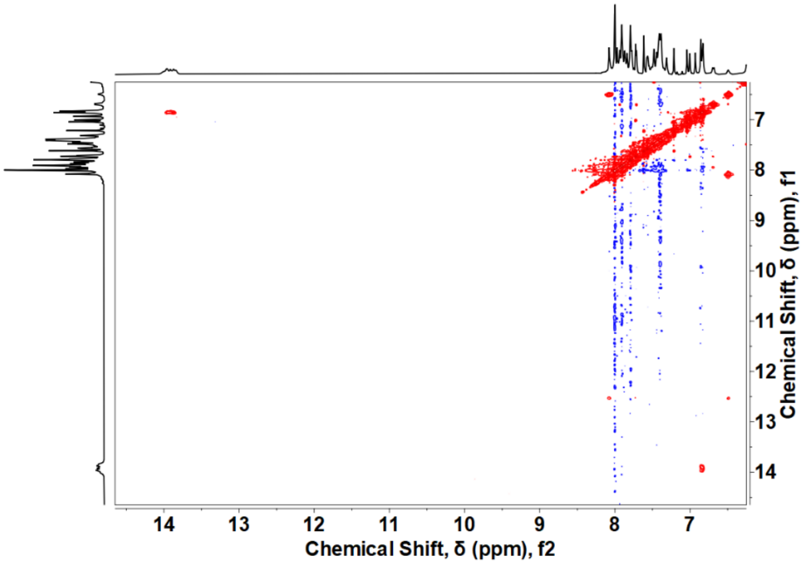


**Fig. S5A.** $^1H$–$^1H$ NOESY spectrum of AT Hairpin (95% $H_2O$ / 5% $D_2O$, 10 mM Tris-HCl, pH 7.4, 25 °C; 16 scans, $\tau_{mix}$ = 400 ms) showed imino cross peaks at 6.9(f1)/13.9(f2) ppm.

**B.**

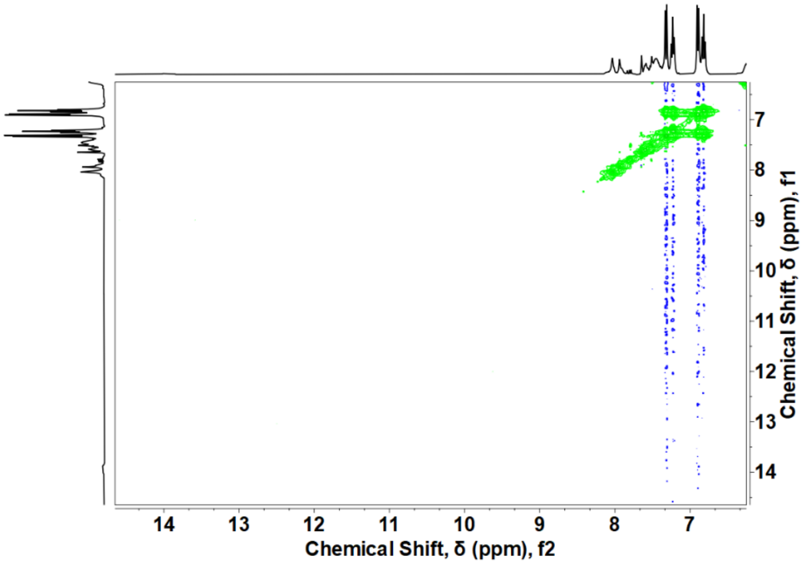


**Fig. S5B.** $^1H$–$^1H$ NOESY spectrum of AT Hairpin with DSDP (95% $H_2O$ / 5% $D_2O$, 10 mM Tris-HCl, pH 7.4, 25 °C; 16 scans, $\tau_{mix}$ = 400 ms) showed disappearance of imino cross peaks at 6.9(f1)/13.9(f2) ppm, suggesting that the imino protons were exchanging with water much faster after adding DSDP.

**C.**

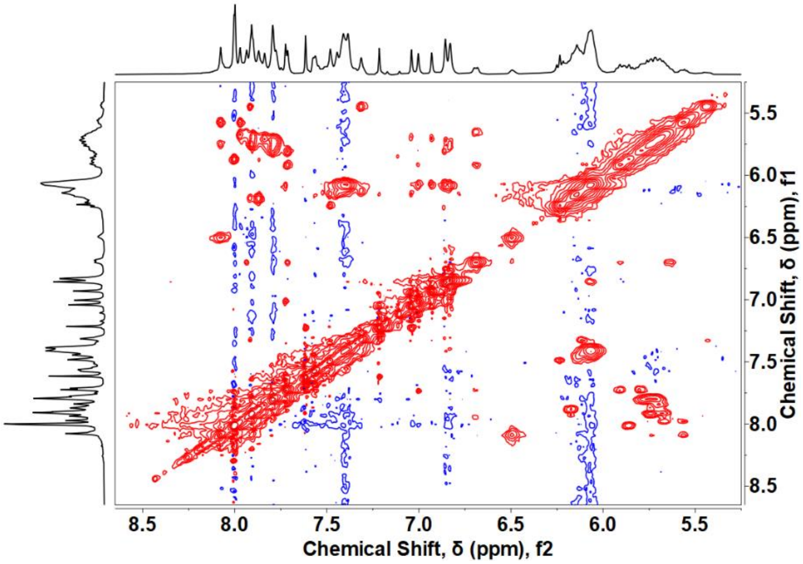


**Fig. S5C.** $^1H$–$^1H$ NOESY spectrum of AT Hairpin (95% $H_2O$ / 5% $D_2O$, 10 mM Tris-HCl, pH 7.4, 25 °C; 16 scans, $\tau_{mix}$ = 400 ms) showing expanded aromatic–H1′/H5 region. Sugar to aromatic proton cross peaks at 5.74(f1)/7.91(f2) & 5.85(f1)/8.0(f2) ppm

**D.**

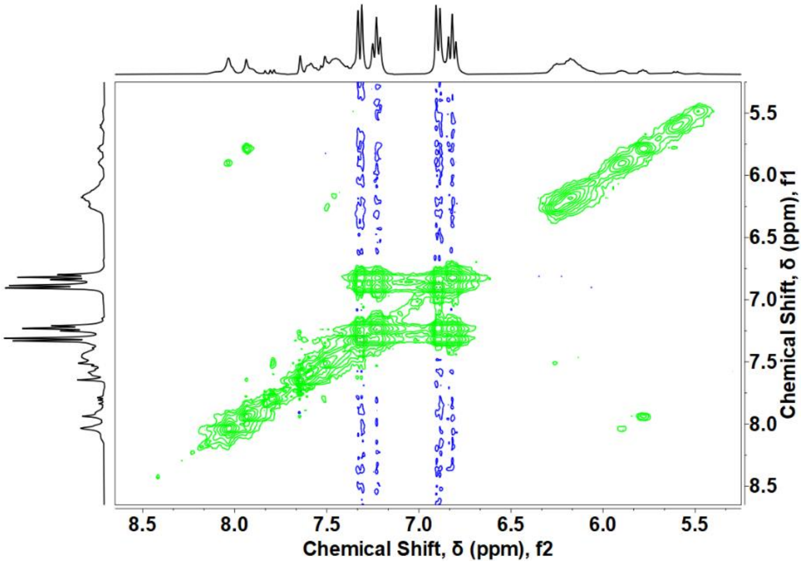


**Fig. S5D.** $^1H$–$^1H$ NOESY spectrum of AT Hairpin with DSDP (95% $H_2O$ / 5% $D_2O$, 10 mM Tris-HCl, pH 7.4, 25 °C; 16 scans, $\tau_{mix}$ = 400 ms) showed sugar to aromatic proton cross peaks at 5.74(f1)/7.91(f2) & 5.85(f1)/8.0(f2) ppm were retained in presence of DSDP, indicating the sequential H1-prime to aromatic walk was intact and B-form stacking was well preserved.

**E.**

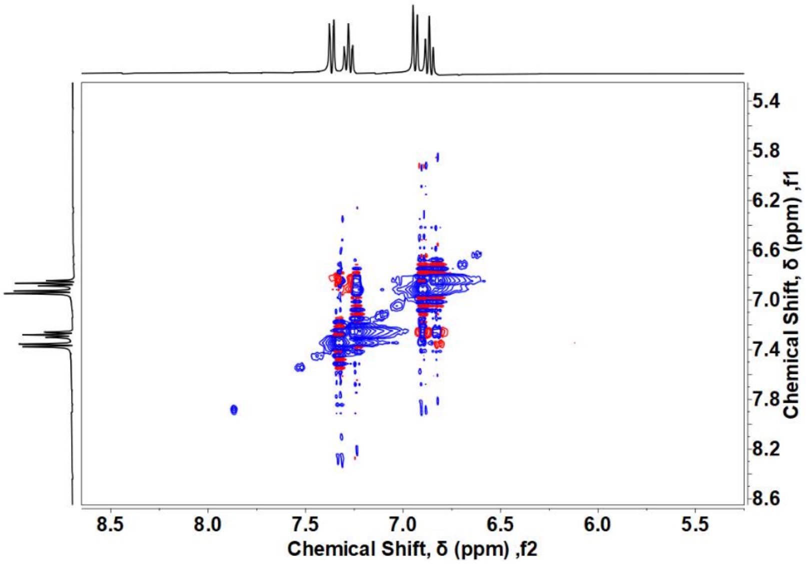


**Fig. S5E.** $^1H$–$^1H$ NOESY spectrum of DSDP (95% $H_2O$ / 5% $D_2O$, 10 mM Tris-HCl, pH 7.4, 25 °C; 16 scans, $τ_{mix}$ = 400 ms) showed no cross peaks in absence of DNA while free in buffer that means it was transiently tumbling with the DNA.

**F.**

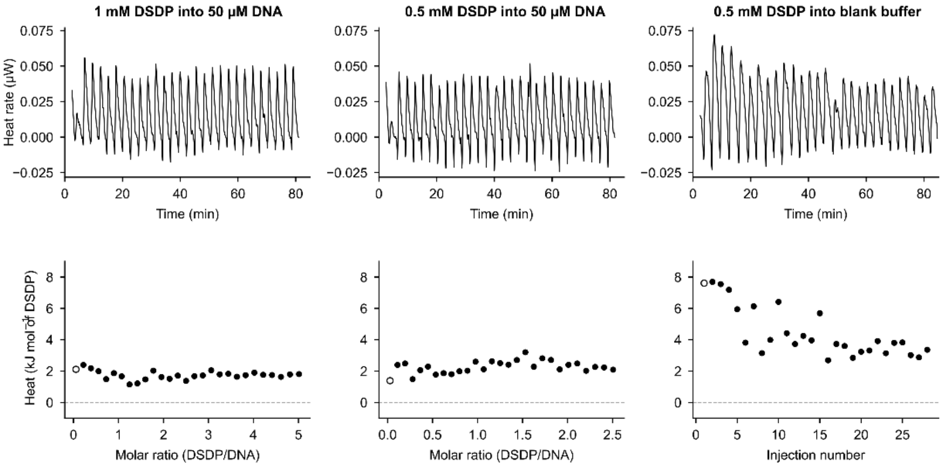


**Fig. S5F.** Isothermal Titration Calorimetry of DSDP into AT Hairpin DNA and blank 10 mM phosphate buffer, showing titration of 1 mM DSDP into 50 μM DNA, titration of 0.5 mM DSDP into 50 μM DNA and titration of 0.5 mM DSDP into blank buffer, respectively. The heat per injection in the DNA titrations remained constant and did not exceed the heat of dilution in the blank. No saturable binding isotherm was observed. Therefore, binding constant could not be determined which suggested DSDP did not bind strongly with DNA.

**G.**

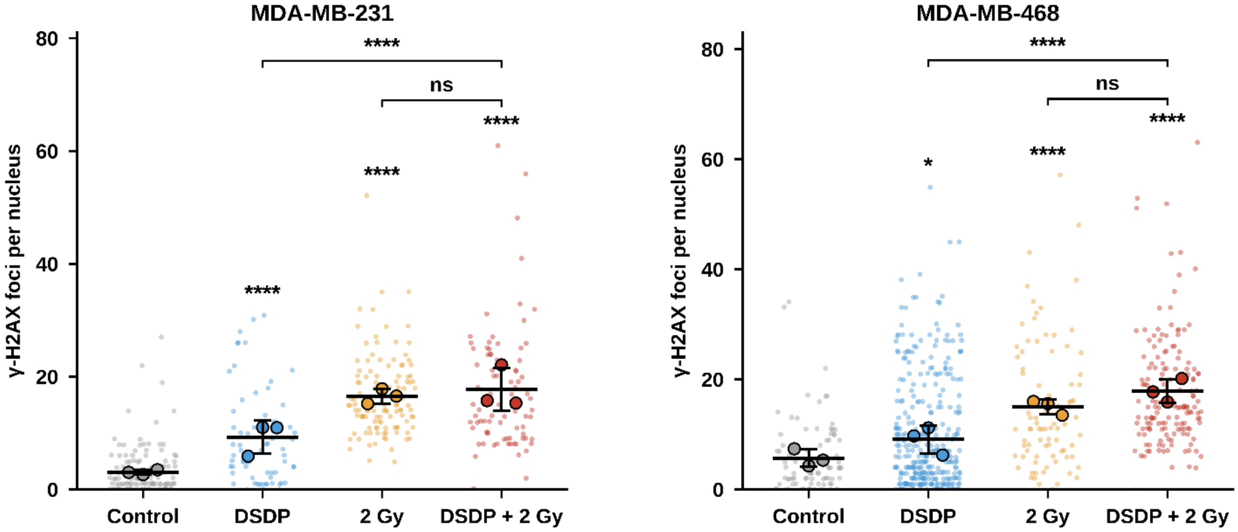


**Fig. S5G.** Quantification of γ-H2AX foci in MDA-MB-231 and MDA-MB-468 cells. Cells were treated with DSDP, 2 Gy irradiation, or the combination. Foci were counted in DAPI-defined nuclei from three random fields per condition. Small dots represent individual nuclei. Large circles represent the mean of each field. Horizontal lines and error bars show the mean ± SD of the field means. Statistical significance was determined by the Kruskal–Wallis test followed by Dunn's multiple comparisons test with Bonferroni correction. Asterisks above each group indicate comparison with Control. *$p < 0.05$, ****$p < 0.0001$; ns, not significant.

### Supplementary Figure S6.

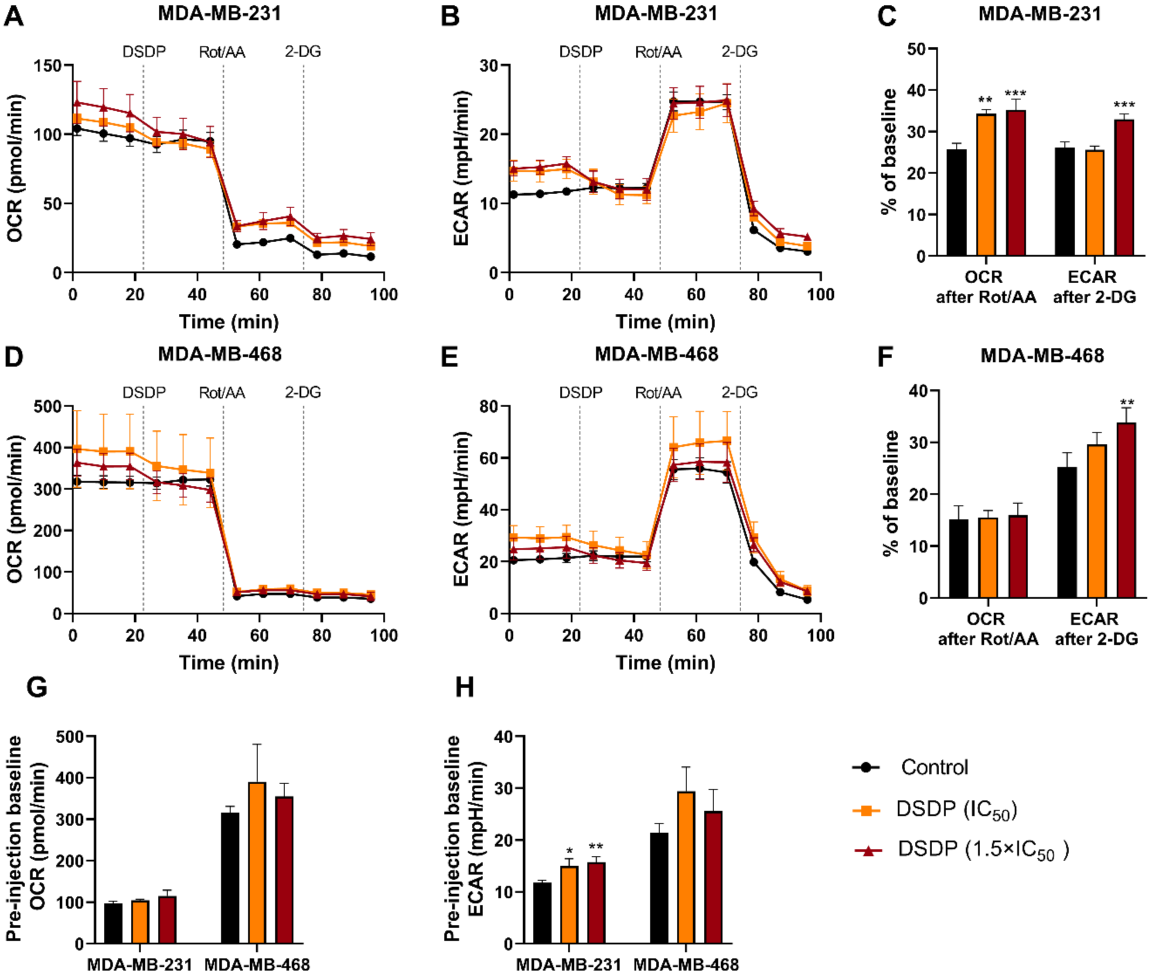


**Fig. S6.** Raw rates and assay controls for the Glycolytic Rate Assay. OCR and ECAR were measured in MDA-MB-231 and MDA-MB-468 cells using the Seahorse XFe24 Glycolytic Rate Assay. DSDP ($IC_{50}$, orange; $1.5×IC_{50}$, red) or control (black) was injected acutely, followed by rotenone/antimycin A (Rot/AA) and 2-deoxy-D-glucose (2-DG). Dashed lines indicate injection times. **(S6A, S6D)** Raw OCR and **(S6B, S6E)** raw ECAR traces of MDA-MB-231 and MDA-MB-468 cells, respectively. **(S6C, S6F)** OCR after Rot/AA injection and ECAR after 2-DG injection, expressed as a percentage of baseline. **(S6G)** Pre-injection baseline OCR and **(S6H)** Pre-injection baseline ECAR, taken from the last measurement before DSDP injection. Data are mean ± SD ($n = 3$ wells per group). Statistical comparisons were performed within each cell line. $*p < 0.05$, $**p < 0.01$, $***p < 0.001$ vs. Control; unmarked bars are not significant (one-way ANOVA followed by Dunnett’s multiple comparisons test).

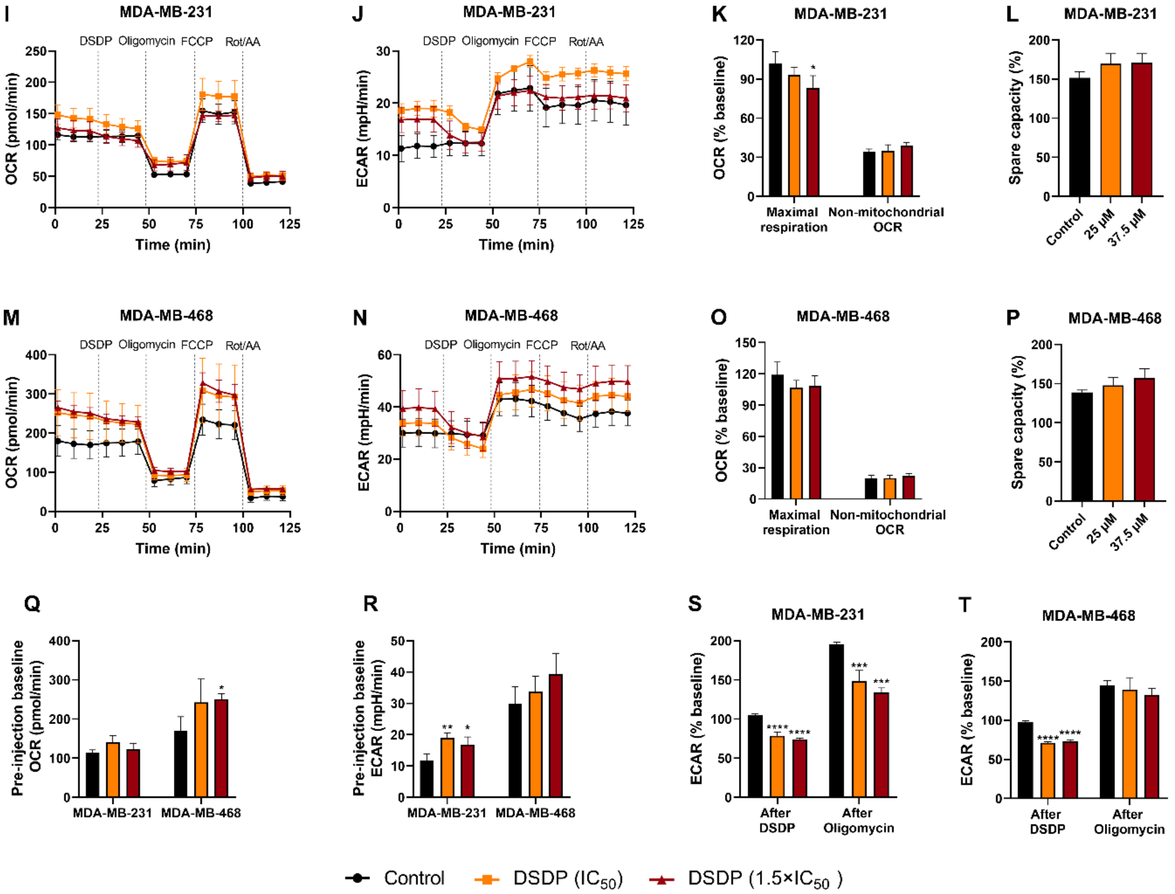


**Fig. S6.** Additional parameters of the Mito Stress Test. OCR and ECAR were measured in MDA-MB-231 and MDA-MB-468 cells using the Seahorse XFe24 Cell Mito Stress Test. DSDP ($IC_{50}$, orange; 1.5×$IC_{50}$, red) or control (black) was injected acutely, followed by oligomycin, FCCP and rotenone/antimycin A (Rot/AA). Dashed lines indicate injection times. **(S6I, S6M)** Raw OCR and **(S6J, S6N)** raw ECAR traces of MDA-MB-231 and MDA-MB-468 cells, respectively. **(S6K, S6O)** Maximal respiration and non-mitochondrial OCR, expressed as a percentage of baseline OCR. **(S6L, S6P)** Spare respiratory capacity, calculated as maximal respiration divided by basal mitochondrial respiration after DSDP injection. **(S6Q)** Pre-injection baseline OCR and **(S6R)** Pre-injection baseline ECAR, taken from the last measurement before DSDP injection. **(S6S, S6T)** ECAR after DSDP injection and maximal ECAR after oligomycin injection in MDA-MB-231 and MDA-MB-468 cells, respectively, expressed as a percentage of baseline. Data are mean ± SD ($n = 3$ wells per group). Statistical comparisons were performed within each cell line. *$p < 0.05$, **$p < 0.01$, ***$p < 0.001$, ****$p < 0.0001$ vs. Control; unmarked bars are not significant (one-way ANOVA followed by Dunnett’s multiple comparisons test).

### Supplementary Figure S7.

## A.

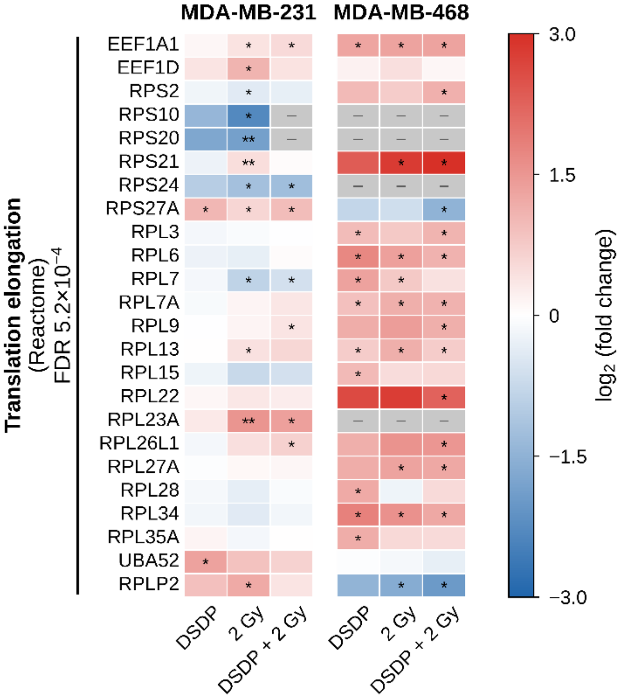


**Fig. S7A.** Translation elongation proteins altered by DSDP, irradiation and combined treatment in TNBC cells. The heatmap shows the 24 proteins of the Reactome term "Eukaryotic Translation Elongation" (FDR $5.2 \times 10^{-4}$) in MDA-MB-231 and MDA-MB-468 cells. Cells were treated with DSDP ($0.5 \times IC_{50}$), 2 Gy irradiation and their combination. Functional enrichment was performed in STRING v12.5 on the 208 proteins that were significantly altered (adjusted $p < 0.05$ and $|\log_2$ fold change$| \geq 1$) in at least one comparison. The background was the 1,963 proteins quantified in the dataset. Colours represent $\log_2$ fold change relative to the untreated control of each cell line (red, increased; blue, decreased). The colour scale is clipped at ±3. Grey cells marked with a dash indicate proteins not quantified in that comparison. *adjusted $p < 0.05$, **adjusted $p < 0.01$.

**B.**

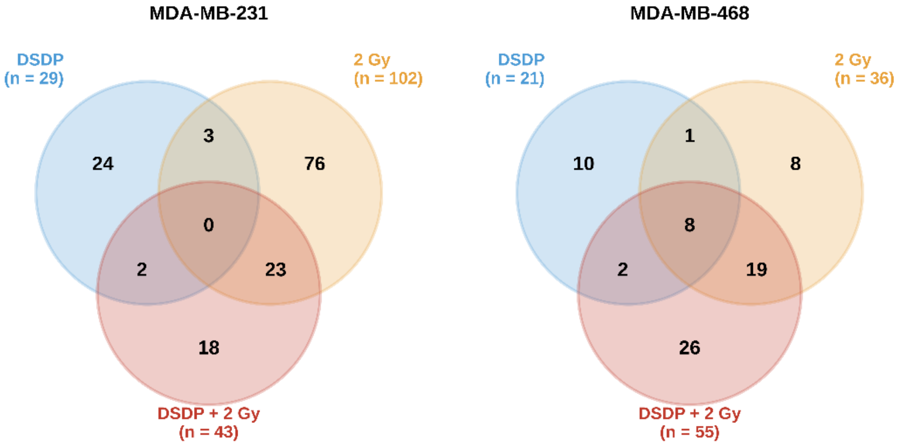


**Fig. S7B.** Overlap of significantly altered proteins between treatments in MDA-MB-231 and MDA-MB-468 cells. Proteins with adjusted $p < 0.05$ and $|\log_2 \text{ fold change}| \geq 1$ versus untreated control were included. Isoforms, keratins and serum albumin were excluded. Each circle represents one treatment: DSDP, 2 Gy irradiation, or DSDP + 2 Gy. Numbers show the proteins in each region, and n is the total number of significantly altered proteins for each treatment. The proteins in each region are listed in Supplementary Table S2.

**C.**

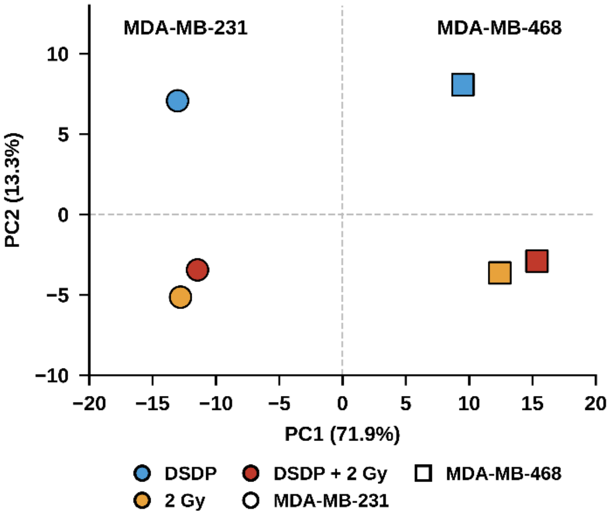


**Fig. S7C.** Principal component analysis of proteome responses to DSDP, 2 Gy irradiation and DSDP + 2 Gy in MDA-MB-231 and MDA-MB-468 cells. PCA was performed on the $\log_2$ fold change values (treatment versus untreated control) of 908 proteins quantified in all six comparisons. Each point represents one treatment comparison. Circles indicate MDA-MB-231 and squares indicate MDA-MB-468. Colours indicate treatment. PC1 (71.9%) separated the two cell lines. PC2 (13.3%) separated DSDP from the irradiation-containing treatments.

### Supplementary Figure S8.

**A.**

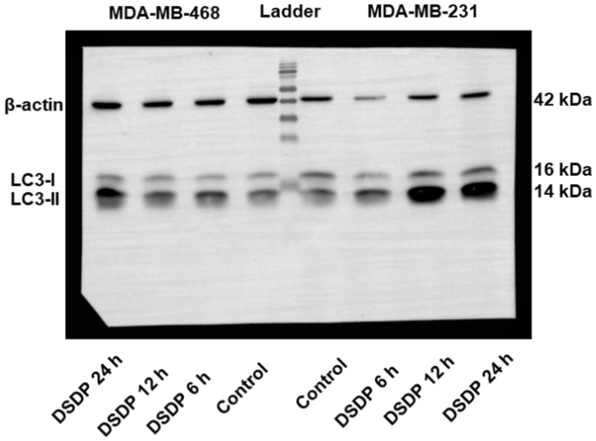


**B.**

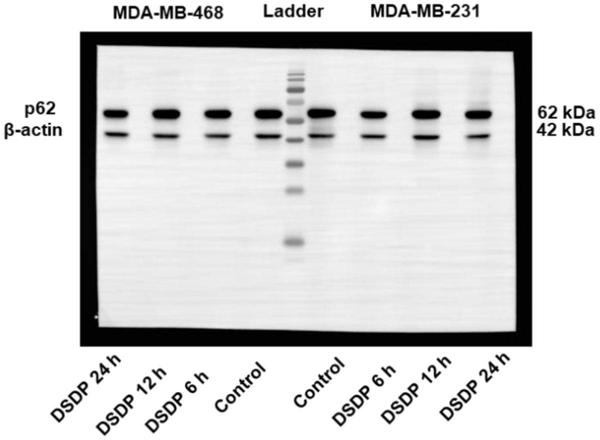


**Fig. S8A.** Uncropped immunoblot of LC3 in MDA-MB-468 and MDA-MB-231 cells treated with DSDP ($1.5 \times IC_{50}$) for 6, 12 and 24 h comparing to untreated control. **(S8B)** Uncropped immunoblot of p62 in MDA-MB-468 and MDA-MB-231 cells treated with DSDP ($1.5 \times IC_{50}$) for 6, 12 and 24 h comparing to untreated control. Briefly, DSDP increased LC3-II levels, and the effect was strongest in MDA-MB-231 cells. In MDA-MB-231 cells, LC3-II and p62 accumulated together at 12 and 24 h. This suggests reduced autophagic degradation rather than increased autophagic flux. In MDA-MB-468 cells, the mild rise in LC3-II with a fall in p62 at 24 h is consistent with increased autophagic flux.

**C.**

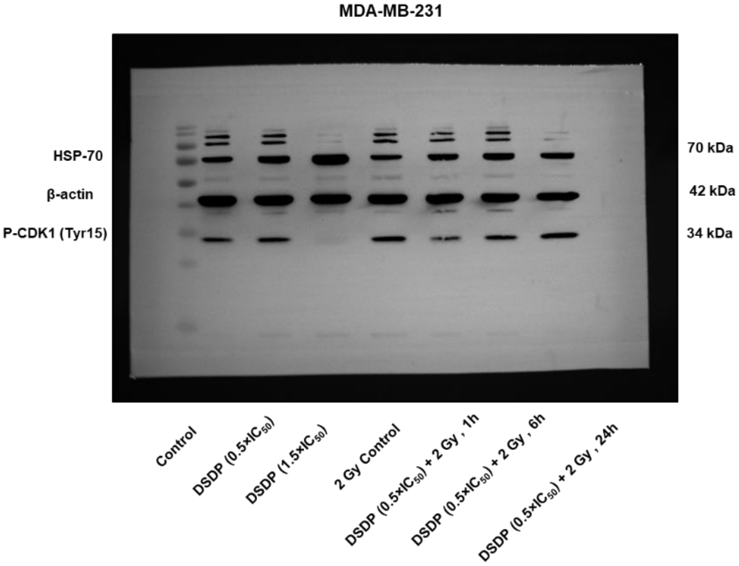


**D.**

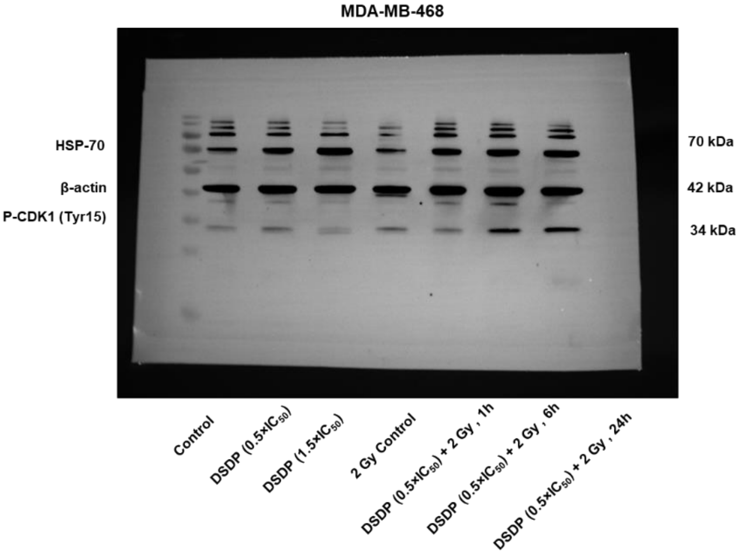


**Fig. S8.** Uncropped immunoblots of HSP70, β-actin and P-CDK1 (Tyr15) in **(S8C)** MDA-MB-231 and **(S8D)** MDA-MB-468 cells. Cells were treated with DSDP (0.5×$IC_{50}$ or 1.5×$IC_{50}$), 2 Gy irradiation and DSDP (0.5×$IC_{50}$) followed by 2 Gy radiation, then harvested at 1, 6 and 24 h. HSP70, β-actin and P-CDK1 (Tyr15) were detected on the same membrane. The chemiluminescence image was merged with the membrane image to show the prestained protein ladder. Bands above HSP70 are non-specific. Combined DSDP and 2 Gy radiation increased inhibitory phosphorylation of CDK1 at Tyr15 in MDA-MB-468 cells at 6 and 24 h. This suggests G2/M checkpoint activation. In MDA-MB-231 cells, high-dose DSDP alone increased HSP70 and reduced P-CDK1 (Tyr15) while combination produced small visible change in that cell line.

**E.**

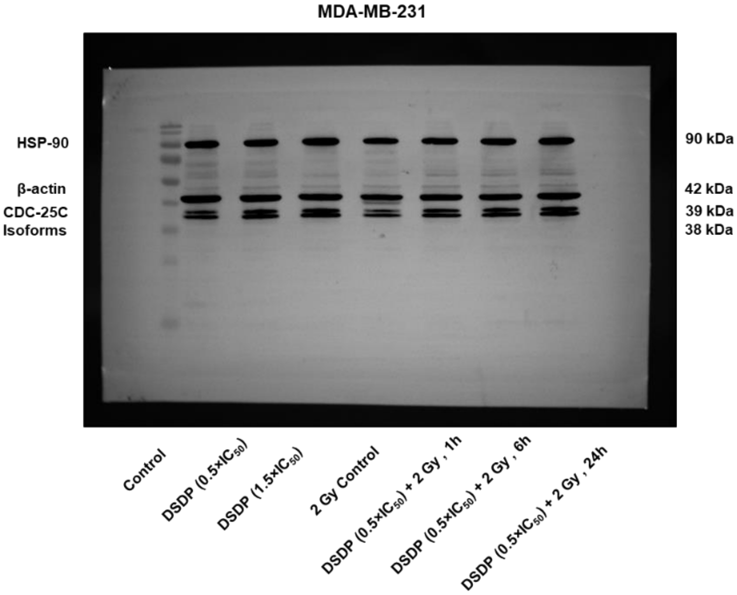


**F.**

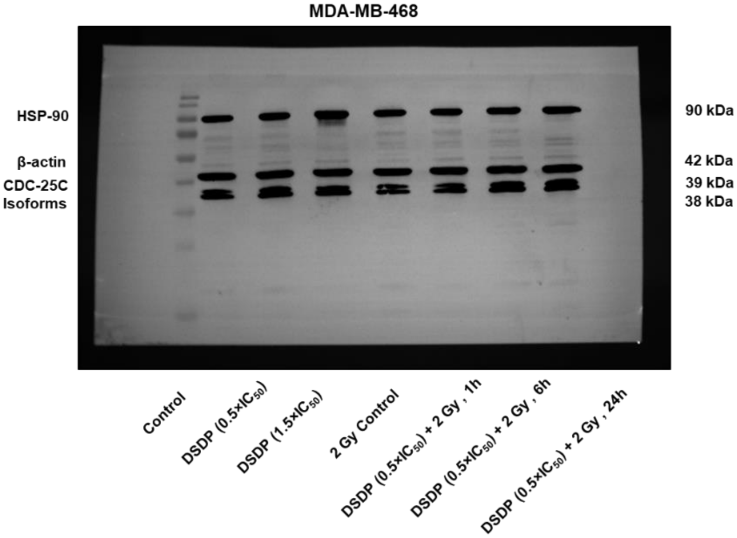


**Fig. S8.** Uncropped immunoblots of HSP90, β-actin and CDC25C in **(S8E)** MDA-MB-231 and **(S8F)** MDA-MB-468 cells. Cells were treated with DSDP (0.5×$IC_{50}$ or 1.5×$IC_{50}$), 2 Gy irradiation and DSDP (0.5×$IC_{50}$) followed by 2 Gy radiation, then harvested at 1, 6 and 24 h. HSP90, β-actin and CDC25C were detected on the same membrane. The chemiluminescence image was merged with the membrane image to show the prestained protein ladder. DSDP at 1.5×$IC_{50}$ increased HSP90 in MDA-MB-468 cells but not in MDA-MB-231 cells. CDC25C levels were not visibly altered by any treatment in either cell line. The increase in P-CDK1 (Tyr15) seen with the combination in MDA-MB-468 cells is therefore unlikely to result from a loss of total CDC25C protein.

**G.**

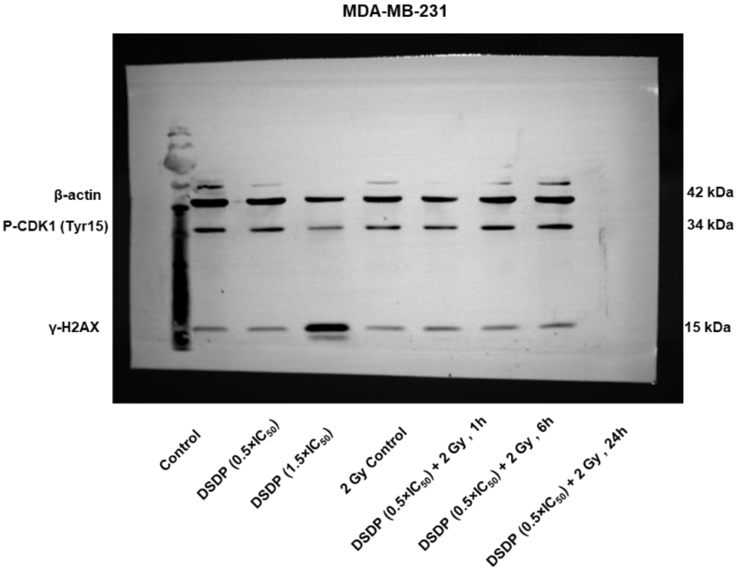


**H.**

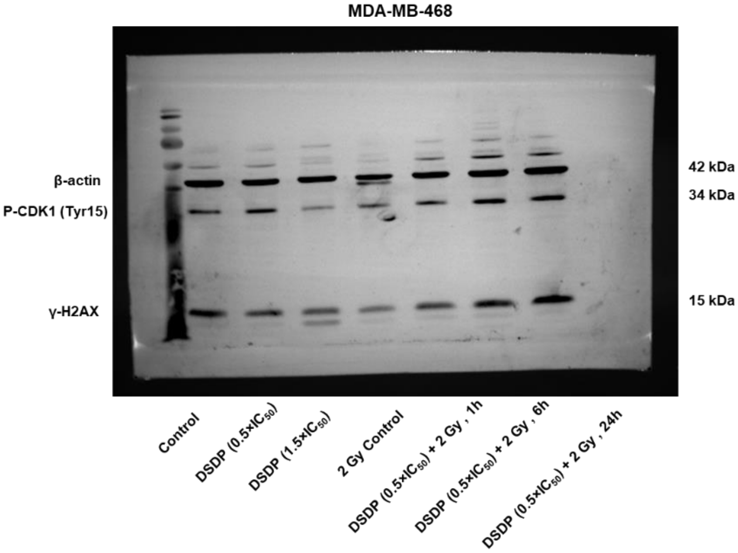


**Fig. S8.** Uncropped immunoblots of β-actin, P-CDK1 (Tyr15) and γ-H2AX in **(S8G)** MDA-MB-231 and **(S8H)** MDA-MB-468 cells. Cells were treated with DSDP (0.5×$IC_{50}$ or 1.5×$IC_{50}$), 2 Gy irradiation and DSDP (0.5×$IC_{50}$) followed by 2 Gy radiation, then harvested at 1, 6 and 24 h. In MDA-MB-468 cells, combined DSDP and 2 Gy radiation increased DNA damage, shown by γ-H2AX, together with inhibitory phosphorylation of CDK1 at Tyr15. This suggests DNA damage-induced G2/M checkpoint activation. In MDA-MB-231 cells, high-dose DSDP alone induced extensive DNA damage, while the low-dose combination did not increase γ-H2AX. The two cell lines therefore differ in their response to the combined treatment.

**I.**

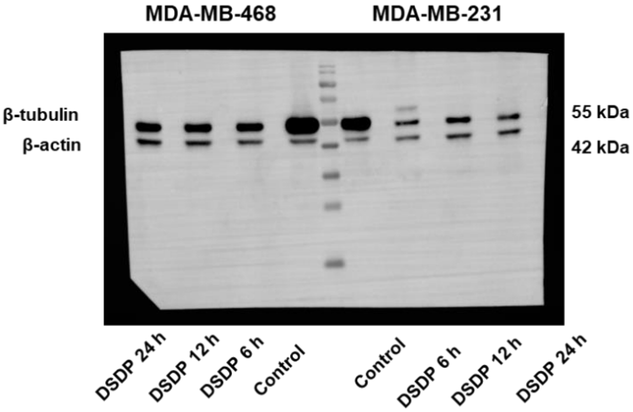


**J.**

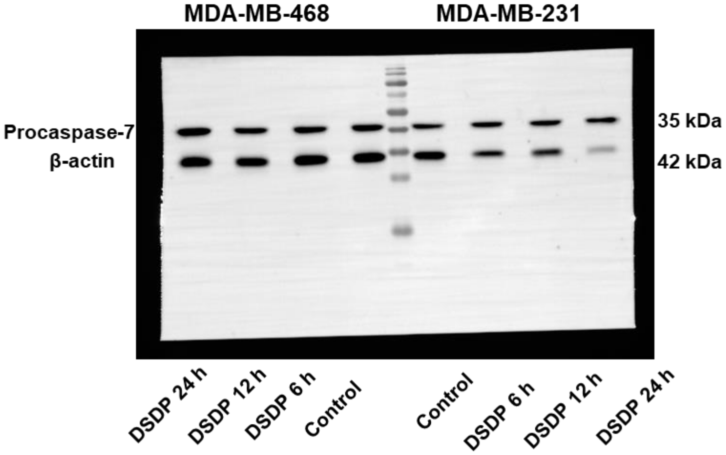


**Fig. S8.** Uncropped immunoblot of **(S8I)** β-actin and β-tubulin and **(S8J)** procaspase-7 and β-actin in MDA-MB-468 and MDA-MB-231 cells treated with DSDP for 6, 12 and 24 h. Untreated cells served as control. Procaspase-7 and β-actin were detected on the same membrane. The chemiluminescence image was merged with the colorimetric image of the same membrane to show the prestained protein ladder in between. Lanes are shown in the original loading order. Result showed β-tubulin downregulation upon DSDP treatment consistent with G2-M arrest. However, procaspase 7 band got depleted in MDA-MB-231 cells upon 24 hour of DSDP treatment but no notable change was observed in case of MDA-MB-468 suggesting execution of apoptosis in MDA-MB-231.

### Supplementary Figure S9.

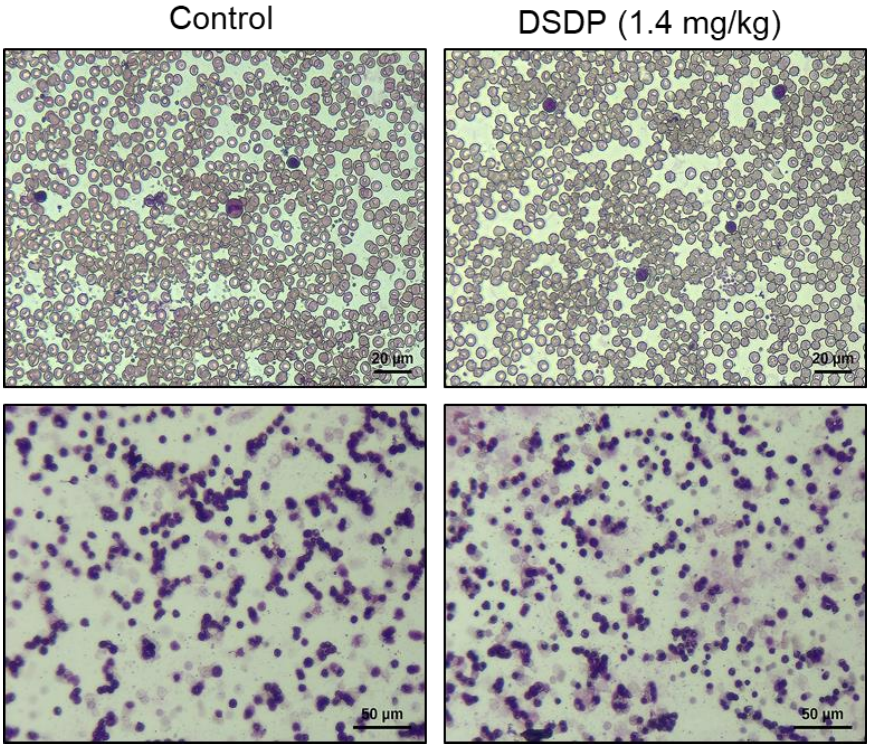


**Fig. S9.** Representative Leishman-stained peripheral blood & bone marrow smears from control and DSDP-treated rats did not cause haematological or bone marrow toxicity.

### Supplementary Table S1.

Standard orientation:

| Center Number | Atomic Number | Atomic Type | Coordinates (Angstroms) | | |
|---|---|---|---|---|---|
| | | | X | Y | Z |
| 1 | 6 | 0 | -2.646842 | 2.066715 | -0.953917 |
| 2 | 6 | 0 | -1.703673 | 1.071385 | -1.208512 |
| 3 | 6 | 0 | -1.796025 | -0.188788 | -0.594385 |
| 4 | 6 | 0 | -2.860614 | -0.439091 | 0.296457 |
| 5 | 6 | 0 | -3.802598 | 0.563345 | 0.559498 |
| 6 | 6 | 0 | -3.694752 | 1.806737 | -0.063374 |
| 7 | 1 | 0 | -2.562391 | 3.033454 | -1.439868 |
| 8 | 1 | 0 | -0.882664 | 1.260903 | -1.893032 |
| 9 | 1 | 0 | -4.616096 | 0.356634 | 1.250273 |
| 10 | 1 | 0 | -4.434427 | 2.573052 | 0.148805 |
| 11 | 16 | 0 | -0.624634 | -1.463699 | -1.036158 |
| 12 | 6 | 0 | 2.044197 | -0.489334 | 0.258218 |
| 13 | 6 | 0 | 3.178705 | -0.935054 | -0.441022 |
| 14 | 6 | 0 | 2.006286 | 0.842796 | 0.721441 |
| 15 | 6 | 0 | 4.255980 | -0.084189 | -0.684898 |
| 16 | 1 | 0 | 3.205870 | -1.962298 | -0.791192 |
| 17 | 6 | 0 | 3.089691 | 1.697363 | 0.476875 |
| 18 | 6 | 0 | 4.203946 | 1.236059 | -0.222858 |
| 19 | 1 | 0 | 5.123955 | -0.446059 | -1.226666 |
| 20 | 1 | 0 | 3.046737 | 2.721195 | 0.839557 |
| 21 | 1 | 0 | 5.034183 | 1.912123 | -0.404530 |
| 22 | 16 | 0 | 0.719573 | -1.639167 | 0.608129 |
| 23 | 8 | 0 | 0.901032 | 1.272321 | 1.407236 |
| 24 | 1 | 0 | 1.014185 | 2.202468 | 1.660159 |
| 25 | 8 | 0 | -2.946051 | -1.671060 | 0.891171 |
| 26 | 1 | 0 | -3.734031 | -1.703373 | 1.456558 |

**Table S1.** Standardized coordinates of optimized geometry of DSDP in water

### Supplementary Table S2.

**Table S2.** Significantly altered proteins (n = 208). Values are log2 fold change versus untreated control. *adjusted $p < 0.05$, **adjusted $p < 0.01$; –, not quantified. †likely contaminant, excluded from heatmaps and Venn diagrams.

| | | MDA-MB-231 | | | MDA-MB-468 | | |
|---|---|---|---|---|---|---|---|
| UniProt | Entry name | DSDP | 2 Gy | DSDP + 2 Gy | DSDP | 2 Gy | DSDP + 2 Gy |
| O00148 | DDX39 | -0.59* | -0.31 | 0.21 | 1.60* | 2.00* | 1.69* |
| O15212 | PFD6 | 0.58 | 1.29* | -0.22 | -0.34 | -0.41 | -0.42 |
| O15382 | BCAT2 | -0.17 | -1.11* | -0.80 | – | – | – |
| O15533 | TPSN | 0.00 | -0.02 | -0.06 | 2.71 | 2.10* | 1.77 |
| O43684 | BUB3 | 0.36 | 0.19 | 0.13 | 0.90 | 1.00** | 0.72* |
| O43852 | CALU | 0.86 | 1.16* | 0.31 | 0.26 | 0.41 | 0.65* |
| O75340 | PDCD6 | -0.66 | -1.03 | -1.16* | -0.41 | -0.51 | -0.35 |
| O75347 | TBCA | 0.28 | 0.94* | 0.49* | 1.15 | 1.21 | 1.11* |
| O75438 | NDUB1 | 1.23 | 1.88* | 1.98 | – | – | – |
| O95777 | LSM8 | 0.28 | 1.09* | -0.01 | – | – | – |
| O95817 | BAG3 | 2.21* | 0.92 | 0.71 | – | – | – |
| O96008 | TOM40 | 0.61 | 1.04* | 1.00* | 0.17 | 0.32 | 0.43 |
| P00367 | DHE3 | -0.05 | -0.09 | -0.19 | 1.84 | 1.96* | 2.21 |
| P00441 | SODC | 0.98 | 1.43* | 0.93 | -1.09 | -0.60 | -0.54 |
| P00491 | PNPH | 0.61 | 1.03* | 0.57 | -0.84 | -0.81 | -1.07 |
| P02545 | LMNA | 0.66* | 1.05** | 0.72* | -0.29 | -0.14 | -0.24 |
| P02768 | ALBU† | 1.90* | -0.70 | -0.68* | 0.03 | -2.39 | -2.21 |
| P02788 | TRFL | 0.68 | -0.86 | -1.41 | 0.03 | -2.40* | -1.13* |
| P02795 | MT2 | -0.52 | 1.85* | 1.23 | – | – | – |
| P04222 | 1C03 | 0.16 | -0.80* | -1.29* | – | – | -0.76 |
| P04264 | K2C1† | 0.47* | -0.08 | 0.35* | -1.23* | 0.94** | -0.57* |
| P04350 | TBB4 | -1.35* | 0.90* | 0.90* | – | – | – |
| P04792 | HSPB1 | 1.28 | 1.57* | 1.31* | 1.07 | 1.45 | 1.13 |
| P05387 | RLA2 | 0.90 | 1.22* | 0.38 | -1.46 | -1.62* | -1.99* |
| P06748 | NPM | 0.35 | 1.11* | 0.63 | 1.14 | 1.59 | 2.06* |
| P07108 | ACBP | -0.10 | -0.34 | -1.55* | -0.34 | -0.36 | 1.12 |
| P07355 | ANXA2 | 0.03 | 1.09** | 1.15* | 0.44 | 1.77* | 1.48* |
| P07437 | TBB5 | -1.37* | 0.29 | 0.15 | 0.93 | 2.27** | 2.25* |
| P07954 | FUMH | -0.04 | 0.32 | -0.15 | 1.28 | 1.54* | 1.69* |
| P07996 | TSP1 | 2.21* | -1.45 | -0.27 | – | – | – |
| P08107 | HSP71 | 4.04* | 0.51* | 1.66* | 2.06* | 0.31 | -0.14 |
| P08559 | ODPA | -0.15 | -0.62 | -0.56 | 0.91 | 0.74 | 1.28* |
| P08670 | VIME | 0.65 | 1.01** | 0.83** | 0.52 | -1.69* | -1.52* |
| P08729 | K2C7† | 0.34 | 0.42 | 0.22 | -0.76 | -0.68* | -1.04* |
| P08779 | K1C16† | -0.34 | 0.76 | -0.79 | -0.85 | 1.85* | 0.67 |

| | | | | | | | |
|---|---|---|---|---|---|---|---|
| P09104 | ENOG | -0.26 | -0.25 | -1.21* | – | – | – |
| P0DMV9 | HS71B | 3.69* | 0.18 | 1.32* | 2.51** | 0.53 | 0.30 |
| P10606 | COX5B | 1.51 | 1.51* | 0.70 | -0.67 | 0.27 | 0.39 |
| P10620 | MGST1 | -0.04 | -1.01* | -1.15* | 0.59 | 0.42 | 0.34 |
| P10768 | ESTD | -0.79 | -0.71 | -1.29* | – | – | – |
| P10809 | CH60 | 0.65* | 0.43* | 0.37* | 1.43** | 1.87* | 1.88* |
| P11021 | BIP | 0.97* | 0.66* | 0.50* | -0.12 | -0.28 | -0.51 |
| P11387 | TOP1 | -0.19 | -0.02 | 0.10 | 1.09 | 1.47* | 1.79* |
| P11413 | G6PD | -0.10 | -0.68* | -1.00* | -0.12 | 0.04 | 0.13 |
| P11717 | MPRI | -0.06 | -0.84* | -1.35* | – | – | – |
| P14854 | CX6B1 | 0.94 | 1.61* | 0.64 | -1.13* | 0.21 | -0.06 |
| P14923 | PLAK | – | – | – | 0.08 | 1.28 | 1.03* |
| P15880 | RS2 | -0.20 | -0.41* | -0.31 | 1.01 | 0.73 | 1.14* |
| P15954 | COX7C | 1.48* | 1.39* | 0.79 | – | – | – |
| P16401 | H15 | – | – | – | 0.35 | 1.62* | 1.08* |
| P16403 | H12 | 0.21 | 0.65* | 0.51* | 0.75 | 1.68** | 1.40* |
| P16949 | STMN1 | 0.17 | 1.80** | 1.04* | -0.35 | -0.24 | -0.37 |
| P18077 | RL35A | 0.14 | -0.15 | 0.01 | 1.17* | 0.56 | 0.53 |
| P18124 | RL7 | -0.15 | -0.86* | -0.60* | 1.34* | 0.80* | 0.44 |
| P18859 | ATP5J | 1.07 | 1.26* | 0.49 | 1.00 | 1.33 | 1.32 |
| P19367 | HXK1 | 0.73* | 1.31* | 1.40* | 1.21 | 1.46 | 1.73 |
| P20073 | ANXA7 | -0.32 | 0.58 | 0.63 | -0.17 | -1.28* | -0.68 |
| P20674 | COX5A | 0.88* | 1.19* | 0.85 | 0.81 | 1.06* | 1.21* |
| P20810 | ICAL | 0.57 | 1.45** | 0.64 | 0.15 | 0.47 | 0.19 |
| P21796 | VDAC1 | 0.95* | 1.84** | 1.68* | 1.06* | 1.12 | 1.23* |
| P22307 | NLTP | -0.38 | -0.47 | -1.01* | – | – | – |
| P22676 | CALB2 | 0.81 | 1.43* | 1.05 | – | – | – |
| P23588 | IF4B | 0.65 | 1.60* | 0.83 | – | – | – |
| P25685 | DNJB1 | 2.46* | 0.59* | 0.47 | 1.11* | -0.19 | 0.45 |
| P25705 | ATPA | 0.16 | 0.52* | 0.59* | 1.15 | 2.27* | 2.15* |
| P25815 | S100P | – | – | – | -0.28 | -1.62 | -1.60* |
| P26006 | ITA3 | -0.06 | -0.51 | -1.07* | – | – | – |
| P26373 | RL13 | 0.01 | 0.44* | 0.58 | 0.74* | 1.16* | 0.74* |
| P26447 | S10A4 | 0.73 | 1.00** | 0.36 | -0.42 | 0.14 | 0.13 |
| P28289 | TMOD1 | 1.20* | 0.59 | 0.90 | – | – | – |
| P29373 | RABP2 | – | – | – | -0.65* | -1.28** | -0.58 |
| P29692 | EF1D | 0.38 | 1.09* | 0.42 | 0.20 | 0.47 | 0.12 |
| P30046 | DOPD | 0.93 | 1.09* | 0.58 | -0.92 | -0.95 | -0.84 |
| P30519 | HMOX2 | -1.69* | 0.27 | 0.04 | – | – | – |
| P31949 | S10AB | 0.80 | 0.66 | 0.47* | -0.56 | -0.81 | -1.24* |
| P32969 | RL9 | -0.01 | 0.16 | 0.39* | 1.18 | 1.42 | 1.15* |
| P35232 | PHB | 0.56 | 1.15* | 1.13* | 3.57 | 3.91* | 3.75* |
| P35237 | SPB6 | – | 3.83* | 2.49* | – | – | – |
| P35241 | RADI | 0.11 | 0.11 | -0.07 | 0.48 | 0.31 | 1.21* |
| P35268 | RL22 | 0.12 | 0.35 | 0.27 | 2.61 | 2.81 | 2.27* |
| P35527 | K1C9† | 0.61* | -0.11 | 0.42 | -1.36* | 0.82* | -0.47 |
| P38159 | HNRPG | 0.51 | 0.82 | 0.35 | 1.48* | 1.84 | 1.54 |

| | | | | | | | |
|---|---|---|---|---|---|---|---|
| P39023 | RL3 | -0.16 | -0.07 | -0.02 | 0.96* | 0.78 | 1.09* |
| P40227 | TCPZ | 0.14 | 0.28 | 0.36 | 1.05 | 0.97 | 1.19* |
| P40261 | NNMT | -0.25 | -2.06* | -2.29* | – | – | – |
| P45880 | VDAC2 | 0.89* | 1.49* | 1.65* | 0.58 | 0.78 | 1.16 |
| P46776 | RL27A | -0.02 | 0.10 | 0.14 | 1.18 | 1.33* | 1.26* |
| P46779 | RL28 | -0.12 | -0.34 | -0.07 | 1.23* | -0.22 | 0.53 |
| P46783 | RS10 | -1.41 | -2.30* | – | – | – | – |
| P47224 | MSS4 | 0.20 | 1.21** | 0.59 | – | – | – |
| P47985 | UCRI | 0.71 | 1.97* | 1.57* | – | – | – |
| P48668 | K2C6C† | 0.18 | 0.37 | 0.12 | 0.92 | 2.14* | 1.25* |
| P48735 | IDHP | -0.46 | -1.57* | -1.42 | 1.00 | 0.66 | 1.38 |
| P49207 | RL34 | -0.17 | -0.41 | -0.17 | 1.82* | 1.57* | 1.26* |
| P49748 | ACADV | -0.19 | -0.43* | -0.65* | 0.59 | 1.05* | 1.22* |
| P51858 | HDGF | 0.41 | 1.04* | 0.40 | 0.84 | 1.52* | 1.30 |
| P51970 | NDUA8 | 0.76 | 1.23* | – | – | – | – |
| P52815 | RM12 | 0.80 | 1.55** | 0.78 | 1.55 | 2.08 | 1.84 |
| P54709 | AT1B3 | -0.28 | -0.48* | -1.03* | 0.48 | 0.53 | 1.67* |
| P54725 | RD23A | 0.78 | 1.39* | 0.41 | -0.72 | -0.46 | -0.65 |
| P54727 | RD23B | 0.46 | 1.02** | 0.40 | -0.52 | -0.68 | -0.71* |
| P54760 | EPHB4 | -1.79* | -0.65 | -0.55 | – | – | – |
| P55209 | NP1L1 | -0.13 | 1.04* | 0.71* | 1.32 | 1.60 | 2.51 |
| P60174 | TPIS | 0.69* | 1.11** | 0.45* | -0.52 | -0.43 | -0.46 |
| P60842 | IF4A1 | -0.20 | -0.12 | 0.06 | 1.04* | 0.82 | 0.86* |
| P60866 | RS20 | -1.73 | -1.86** | – | – | – | – |
| P61313 | RL15 | -0.23 | -0.74 | -0.59 | 1.00* | 0.51 | 0.54 |
| P61457 | PHS | 1.73* | 1.62* | 0.78 | – | – | – |
| P61604 | CH10 | 1.13* | 0.71* | 0.28* | 0.30 | 0.31 | 0.14 |
| P61978 | HNRPK | 0.49* | 1.08** | 0.66* | -0.06 | 0.40 | 0.11 |
| P62158 | CALM | 0.58* | 1.02* | 0.69* | -0.12 | -0.06 | -0.29 |
| P62424 | RL7A | -0.11 | 0.16 | 0.35 | 0.91* | 1.17* | 1.11* |
| P62633 | CNBP | 0.37 | 1.39* | 0.35 | 1.21 | 0.95 | 1.68 |
| P62750 | RL23A | 0.32 | 1.53** | 1.37* | – | – | – |
| P62805 | H4 | 0.57* | 0.22* | 0.29 | 1.80* | 1.03* | 0.61* |
| P62847 | RS24 | -0.97 | -1.24* | -1.28* | – | – | – |
| P62861 | RS30 | -1.28 | 2.06* | 1.58* | – | – | – |
| P62942 | FKB1A | 0.94 | 1.20* | 0.81 | -0.89 | -1.17 | -1.19 |
| P62979 | RS27A | 1.04* | 0.60* | 0.94* | -0.81 | -0.64 | -1.48* |
| P62987 | RL40 | 1.35* | 0.88 | 0.64 | -0.04 | -0.13 | -0.32 |
| P63220 | RS21 | -0.26 | 0.48** | 0.06 | 2.36 | 2.82* | 3.05* |
| P67936 | TPM4 | 1.01* | 1.13* | 0.60* | 0.07 | -0.53 | -0.79* |
| P68104 | EF1A1 | 0.12 | 0.42* | 0.53* | 1.30* | 1.31* | 1.32* |
| P68363 | TBA1B | -1.23* | 0.52* | 0.42* | -0.06 | 1.33* | 1.06* |
| P68371 | TBB2C | -1.09* | 0.30 | 0.23 | -0.68 | 0.56 | 0.70 |
| P83916 | CBX1 | 0.69 | 1.50* | 0.53 | – | – | – |
| Q01130 | SFRS2 | 0.80 | 1.57* | 1.01* | 0.38 | 1.89 | 1.43 |
| Q01650 | LAT1 | 0.68 | -0.44 | 0.17 | – | -0.34 | -1.08* |
| Q01844 | EWS | 0.67 | 1.00* | 0.48 | -0.15 | 0.04 | 0.26 |

| | | | | | | | |
|---|---|---|---|---|---|---|---|
| Q02878 | RL6 | -0.25 | -0.32 | 0.05 | 1.73* | 1.37* | 1.12* |
| Q03154 | ACY1 | 0.15 | 1.11* | 0.02 | – | – | – |
| Q03519 | TAP2 | -0.53 | -1.14* | -1.32 | – | – | – |
| Q05682 | CALD1 | 1.00* | 1.03 | 0.23 | – | – | – |
| Q07021 | C1QBP | 0.90 | 1.31* | 0.78 | -0.22 | -0.10 | -0.76 |
| Q07955 | SFRS1 | 0.42 | 1.24** | 0.59 | 1.09 | 1.56 | 1.34* |
| Q09666 | AHNK | 0.51* | 1.25* | 0.81* | -0.62 | 0.75 | 0.64* |
| Q13011 | ECH1 | -0.66 | -1.02* | -1.16* | 0.49 | 0.11 | 0.20 |
| Q13162 | PRDX4 | 0.06 | 1.58* | 1.20 | – | – | – |
| Q13242 | SFRS9 | 0.25 | 0.84* | 1.05* | 0.17 | 0.36 | 1.07 |
| Q13435 | SF3B2 | 0.76* | 1.05* | 0.78* | -0.12 | 0.32 | 0.11 |
| Q13442 | HAP28 | 0.06 | 1.11* | 0.17 | – | – | – |
| Q13501 | SQSTM | 1.06 | 0.05 | -0.09 | 0.10 | -1.38 | -2.05* |
| Q13561 | DCTN2 | 0.48 | 1.02* | 0.29 | -0.16 | -0.28 | 0.55 |
| Q13838 | UAP56 | -1.32 | 0.28* | 0.36* | 0.39 | -0.04 | 0.07 |
| Q14247 | SRC8 | 0.03 | 0.60* | -0.17 | 0.52 | 1.02 | 1.11* |
| Q14847 | LASP1 | 0.36 | 1.13* | 0.78* | -0.85 | 0.03 | 0.07 |
| Q15056 | IF4H | 0.74 | 1.01* | 0.68* | -0.17 | -0.11 | -0.75 |
| Q15287 | RNPS1 | 0.04 | 0.34 | 0.60 | 0.83 | 2.46* | 1.54* |
| Q15417 | CNN3 | 1.57* | 0.35 | 0.44 | -0.58 | -2.35 | -2.44* |
| Q15691 | MARE1 | 0.51 | 0.71* | 0.57* | -0.55 | -0.66 | -1.24* |
| Q15785 | TOM34 | 0.39 | 1.16* | 0.77 | – | – | – |
| Q16543 | CDC37 | 0.65 | 0.90* | 0.75 | -0.60 | -0.71 | -1.18* |
| Q16629 | SFRS7 | 0.19 | 1.11* | -0.17 | 0.73 | 1.37 | 0.86 |
| Q16881 | TRXR1 | 1.51* | 0.56 | 0.78* | 0.64 | -0.21 | -0.46 |
| Q5VTE0 | EF1A3 | 0.28 | 0.32* | 0.38* | 0.98 | 1.28* | 0.78 |
| Q5XKE5 | K2C79† | 1.04* | 1.13* | 1.46* | -0.52 | 0.56 | -0.75 |
| Q6FI13 | H2A2A | 0.10 | 1.87* | 0.79 | – | – | – |
| Q6PKG0 | LARP1 | 0.30 | 1.04* | 0.55 | – | – | – |
| Q6UB35 | C1TM | -0.15 | 0.31 | -0.01 | 1.25 | 2.04 | 1.76* |
| Q6ZRP7 | QSOX2 | -1.31* | -0.26 | -0.89 | – | – | – |
| Q71DI3 | H32 | 0.54 | -0.06 | 0.16 | 2.88* | 2.21* | 2.25* |
| Q71U36 | TBA1A | -1.77* | -0.53 | -0.74* | -1.52 | -0.21 | 0.60 |
| Q86V81 | THOC4 | 0.63* | 1.31 | 1.27* | -0.60 | 0.24 | -0.43 |
| Q8N131 | PORIM | – | 1.67 | 1.47* | – | – | – |
| Q8NC51 | PAIRB | 0.89 | 1.41* | 0.93 | -0.36 | 0.04 | -0.08 |
| Q8WUD1 | RAB2B | -0.38 | -0.70 | -1.48* | – | – | – |
| Q8WW12 | PCNP | 0.19 | 1.38* | 0.73 | – | – | – |
| Q92542 | NICA | -0.25 | -0.03 | -1.13* | – | – | – |
| Q92598 | HS105 | 1.23* | 0.25 | 0.08 | 0.86* | 0.17 | 0.19 |
| Q92804 | RBP56 | 0.94 | 1.35* | 0.69 | -0.25 | 0.01 | 0.21 |
| Q92945 | FUBP2 | -0.04 | 1.06** | 0.55* | -0.24 | 0.71 | 0.75 |
| Q93077 | H2A1C | -0.09 | 1.22* | 0.98 | 1.57 | 3.15* | 2.43* |
| Q969H8 | MYDGF | 0.12 | 0.01 | -0.62 | 0.12 | 0.53 | 2.12* |
| Q969Z0 | FAKD4 | -0.27 | -1.46* | 0.06 | – | – | – |
| Q96B97 | SH3K1 | 0.91 | 1.50* | 0.61 | – | – | – |
| Q96C36 | P5CR2 | -0.77 | -1.30 | -1.44* | – | – | – |

| | | | | | | | |
|---|---|---|---|---|---|---|---|
| Q96CW1 | AP2M1 | -1.01 | -1.11* | -1.30* | – | – | – |
| Q96FN4 | CPNE2 | 0.87 | 0.97* | 1.24* | 0.70 | 0.57 | 0.57 |
| Q96HC4 | PDLI5 | 0.85 | 0.02 | 0.07 | -0.19 | -1.14 | -1.62* |
| Q99832 | TCPH | -0.01 | 0.04 | 0.21 | 1.23** | 1.15 | 1.15* |
| Q99880 | H2B1L | -0.60* | 0.41* | 0.52* | 3.03* | 4.56** | 4.01** |
| Q99961 | SH3G1 | 0.30 | 1.02* | 0.67 | – | – | – |
| Q9BQE3 | TBA1C | -1.27* | 0.14 | -0.01 | -0.97* | -0.22 | -0.02 |
| Q9BRX8 | CJ058 | -0.47 | -1.46* | – | – | – | – |
| Q9BTM1 | H2AJ | -0.17 | 1.59* | -0.05 | – | – | – |
| Q9BV40 | VAMP8 | -1.85* | 0.47 | -1.56 | – | – | – |
| Q9BVA1 | TBB2B | -1.70* | -0.11 | -0.39 | 1.56 | 2.64 | 3.27 |
| Q9H299 | SH3L3 | 0.48 | 1.13* | 0.93 | -0.22 | 0.07 | -0.42 |
| Q9H3H3 | CK068 | -0.74 | 1.13* | 0.94 | – | – | – |
| Q9NQ39 | RS10L | -0.25 | 2.09* | 1.29* | – | – | – |
| Q9NR12 | PDLI7 | 0.85* | 0.91* | 0.36 | 1.64* | 1.51 | 0.71* |
| Q9NR28 | DBLOH | 0.50 | 1.88 | 2.30* | – | – | – |
| Q9NX63 | MIC19 | 0.92 | 0.88 | -0.48 | 0.12 | 0.19 | 0.05 |
| Q9NZM1 | MYOF | 0.69* | 1.03** | 1.03* | 0.32 | 0.03 | -0.23 |
| Q9UBQ7 | GRHPR | -0.60 | -0.71 | -1.22* | – | – | – |
| Q9UHG3 | PCYOX | -0.42 | -1.44* | -1.49* | – | – | – |
| Q9UK45 | LSM7 | 0.47 | 1.17* | 0.37 | 0.31 | 0.63 | 0.84 |
| Q9UKY7 | CDV3 | 0.50 | 1.53* | 0.74 | 0.59 | 1.20 | 1.21 |
| Q9UM01 | YLAT1 | -0.02 | -1.24* | -1.43 | – | – | – |
| Q9UNX3 | RL26L | -0.16 | 0.46 | 0.67* | 1.16 | 1.56 | 1.52* |
| Q9UNZ2 | NSF1C | 0.23 | 1.19** | 0.20 | -0.54 | -0.84 | -0.42 |
| Q9Y277 | VDAC3 | 0.51 | 1.94* | 1.56* | 0.40 | 0.87 | 0.96 |
| Q9Y2W1 | TR150 | 0.35 | 1.37* | 0.39 | – | – | – |
| Q9Y333 | LSM2 | 0.37 | 1.12* | 0.57 | -0.77 | -0.52 | -1.25 |
| Q9Y3I0 | CV028 | -0.17 | 0.28 | -0.10 | 0.05 | 0.41 | 1.00 |
| Q9Y4Y9 | LSM5 | 0.61 | 1.86* | 1.13* | – | – | -0.96 |
| Q9Y4Z0 | LSM4 | 0.38 | 1.02* | – | – | – | – |
| Q9Y5V0 | ZN706 | 1.06* | 0.89 | 0.05 | – | – | – |

### Supplementary Table S3.

**Table S3.** STRING v12.5 functional enrichment of the 208 significantly altered proteins (background, 1,963 quantified proteins; FDR < 0.05).

| Category | Term ID | Term description | Observed | Background | Strength | FDR |
| --- | --- | --- | --- | --- | --- | --- |
| COMPARTMENTS | GOCC:0022626 | Cytosolic ribosome | 23 | 80 | 0.44 | 2.50e-03 |
| COMPARTMENTS | GOCC:0005576 | Extracellular region | 50 | 277 | 0.23 | 4.90e-03 |
| COMPARTMENTS | GOCC:0005688 | U6 snRNP | 6 | 8 | 0.85 | 4.90e-03 |
| COMPARTMENTS | GOCC:0022625 | Cytosolic large ribosomal subunit | 14 | 40 | 0.52 | 4.90e-03 |
| COMPARTMENTS | GOCC:0043230 | Extracellular organelle | 41 | 210 | 0.27 | 4.90e-03 |
| COMPARTMENTS | GOCC:1903561 | Extracellular vesicle | 40 | 207 | 0.26 | 5.10e-03 |
| COMPARTMENTS | GOCC:0099513 | Polymeric cytoskeletal fiber | 23 | 98 | 0.35 | 1.19e-02 |
| COMPARTMENTS | GOCC:0015934 | Large ribosomal subunit | 15 | 52 | 0.44 | 1.57e-02 |
| COMPARTMENTS | GOCC:0044391 | Ribosomal subunit | 22 | 95 | 0.34 | 1.64e-02 |
| COMPARTMENTS | GOCC:0120115 | Lsm2-8 complex | 5 | 7 | 0.83 | 1.64e-02 |
| COMPARTMENTS | GOCC:0005840 | Ribosome | 24 | 110 | 0.32 | 1.75e-02 |
| COMPARTMENTS | GOCC:0005882 | Intermediate filament | 9 | 23 | 0.57 | 1.75e-02 |
| COMPARTMENTS | GOCC:0099080 | Supramolecular complex | 35 | 187 | 0.25 | 1.75e-02 |
| COMPARTMENTS | GOCC:0099512 | Supramolecular fiber | 25 | 120 | 0.30 | 2.26e-02 |
| COMPARTMENTS | GOCC:0005615 | Extracellular space | 39 | 228 | 0.21 | 3.91e-02 |

| | | | | | | |
|---|---|---|---|---|---|---|
| DISEASES | DOID:3390 | Palmoplantar keratosis | 6 | 9 | 0.80 | 4.41e-02 |
| GO Component | GO:0022625 | Cytosolic large ribosomal subunit | 16 | 45 | 0.53 | 2.50e-03 |
| GO Component | GO:0022626 | Cytosolic ribosome | 24 | 86 | 0.42 | 2.50e-03 |
| GO Component | GO:0015934 | Large ribosomal subunit | 18 | 59 | 0.46 | 5.10e-03 |
| GO Component | GO:0005688 | U6 snRNP | 6 | 8 | 0.85 | 7.20e-03 |
| GO Component | GO:0005615 | Extracellular space | 105 | 746 | 0.13 | 8.30e-03 |
| GO Component | GO:0044391 | Ribosomal subunit | 25 | 105 | 0.35 | 8.30e-03 |
| GO Component | GO:0005576 | Extracellular region | 109 | 793 | 0.12 | 1.00e-02 |
| GO Component | GO:0070062 | Extracellular exosome | 100 | 712 | 0.12 | 1.00e-02 |
| GO Component | GO:0099080 | Supramolecular complex | 59 | 361 | 0.19 | 1.00e-02 |
| GO Component | GO:0005840 | Ribosome | 26 | 121 | 0.31 | 1.38e-02 |
| GO Component | GO:0099512 | Supramolecular fiber | 34 | 178 | 0.26 | 1.38e-02 |
| GO Component | GO:0120115 | Lsm2-8 complex | 5 | 7 | 0.83 | 1.38e-02 |
| GO Component | GO:0099513 | Polymeric cytoskeletal fiber | 28 | 140 | 0.28 | 2.25e-02 |
| GO Component | GO:0000786 | Nucleosome | 8 | 20 | 0.58 | 2.92e-02 |
| GO Component | GO:0031982 | Vesicle | 115 | 884 | 0.09 | 3.69e-02 |
| GO Component | GO:0043232 | Intracellular membraneless organelle | 117 | 903 | 0.09 | 3.69e-02 |
| GO Function | GO:0005198 | Structural molecule activity | 51 | 221 | 0.34 | 7.24e-06 |
| GO Function | GO:0003735 | Structural constituent of ribosome | 24 | 96 | 0.38 | 1.15e-02 |
| GO Function | GO:0030527 | Structural constituent of chromatin | 8 | 14 | 0.73 | 1.15e-02 |
| GO Function | GO:0015288 | Porin activity | 4 | 4 | 0.98 | 3.16e-02 |
| InterPro | IPR000217 | Tubulin | 7 | 12 | 0.74 | 1.22e-02 |
| InterPro | IPR003008 | Tubulin/FtsZ, GTPase domain | 7 | 12 | 0.74 | 1.22e-02 |
| InterPro | IPR008280 | Tubulin/FtsZ, C-terminal | 7 | 12 | 0.74 | 1.22e-02 |

| | | | | | | |
|---|---|---|---|---|---|---|
| InterPro | IPR017975 | Tubulin, conserved site | 7 | 12 | 0.74 | 1.22e-02 |
| InterPro | IPR018316 | Tubulin/FtsZ, 2-layer sandwich domain | 7 | 12 | 0.74 | 1.22e-02 |
| InterPro | IPR023123 | Tubulin, C-terminal | 7 | 12 | 0.74 | 1.22e-02 |
| InterPro | IPR036525 | Tubulin/FtsZ, GTPase domain superfamily | 7 | 12 | 0.74 | 1.22e-02 |
| InterPro | IPR037103 | Tubulin/FtsZ-like, C-terminal domain | 7 | 12 | 0.74 | 1.22e-02 |
| InterPro | IPR023614 | Porin domain superfamily | 4 | 4 | 0.98 | 1.80e-02 |
| InterPro | IPR027246 | Eukaryotic porin/Tom40 | 4 | 4 | 0.98 | 1.80e-02 |
| InterPro | IPR018039 | Intermediate filament protein, conserved site | 8 | 19 | 0.60 | 4.90e-02 |
| KEGG | hsa05171 | Coronavirus disease - COVID-19 | 23 | 89 | 0.39 | 7.40e-03 |
| KEGG | hsa03010 | Ribosome | 24 | 99 | 0.36 | 7.70e-03 |
| KEGG | hsa05012 | Parkinson disease | 24 | 112 | 0.31 | 4.13e-02 |
| Pfam | PF01459 | Eukaryotic porin | 4 | 4 | 0.98 | 3.57e-02 |
| Reactome | HSA-2262752 | Cellular responses to stress | 60 | 295 | 0.29 | 3.11e-05 |
| Reactome | HSA-8953897 | Cellular responses to stimuli | 63 | 318 | 0.27 | 3.11e-05 |
| Reactome | HSA-977225 | Amyloid fiber formation | 9 | 13 | 0.82 | 3.60e-04 |
| Reactome | HSA-156842 | Eukaryotic Translation Elongation | 24 | 82 | 0.44 | 5.20e-04 |
| Reactome | HSA-156902 | Peptide chain elongation | 23 | 79 | 0.44 | 7.80e-04 |
| Reactome | HSA-192823 | Viral mRNA Translation | 22 | 78 | 0.43 | 1.20e-03 |
| Reactome | HSA-2408557 | Selenocysteine synthesis | 22 | 78 | 0.43 | 1.20e-03 |
| Reactome | HSA-9663891 | Selective autophagy | 14 | 35 | 0.58 | 1.20e-03 |
| Reactome | HSA-9954714 | PELO:HBS1L and ABCE1 dissociate a ribosome on a non-stop mRNA | 22 | 78 | 0.43 | 1.20e-03 |
| Reactome | HSA-9954716 | ZNF598 and the Ribosome-associated Quality Trigger (RQT) complex dissociate a ribosome stalled on a no-go mRNA | 22 | 78 | 0.43 | 1.20e-03 |
| Reactome | HSA-72764 | Eukaryotic Translation Termination | 22 | 81 | 0.41 | 2.10e-03 |
| Reactome | HSA-156827 | L13a-mediated translational silencing of Ceruloplasmin expression | 25 | 101 | 0.37 | 2.40e-03 |

| | | | | | | |
|---|---|---|---|---|---|---|
| Reactome | HSA-2408522 | Selenoamino acid metabolism | 24 | 95 | 0.38 | 2.40e-03 |
| Reactome | HSA-72706 | GTP hydrolysis and joining of the 60S ribosomal subunit | 25 | 102 | 0.37 | 2.40e-03 |
| Reactome | HSA-9633012 | Response of EIF2AK4 (GCN2) to amino acid deficiency | 22 | 82 | 0.41 | 2.40e-03 |
| Reactome | HSA-975956 | Nonsense Mediated Decay (NMD) independent of the Exon Junction Complex (EJC) | 22 | 83 | 0.40 | 2.40e-03 |
| Reactome | HSA-975957 | Nonsense Mediated Decay (NMD) enhanced by the Exon Junction Complex (EJC) | 23 | 90 | 0.38 | 2.40e-03 |
| Reactome | HSA-9619483 | Activation of AMPK downstream of NMDARs | 7 | 11 | 0.78 | 2.60e-03 |
| Reactome | HSA-1266738 | Developmental Biology | 53 | 304 | 0.22 | 3.00e-03 |
| Reactome | HSA-2559582 | Senescence-Associated Secretory Phenotype (SASP) | 8 | 15 | 0.70 | 3.00e-03 |
| Reactome | HSA-9612973 | Autophagy | 15 | 47 | 0.48 | 3.00e-03 |
| Reactome | HSA-5205685 | PINK1-PRKN Mediated Mitophagy | 7 | 12 | 0.74 | 4.10e-03 |
| Reactome | HSA-1912408 | Pre-NOTCH Transcription and Translation | 6 | 9 | 0.80 | 4.20e-03 |
| Reactome | HSA-2559580 | Oxidative Stress Induced Senescence | 8 | 16 | 0.68 | 4.20e-03 |
| Reactome | HSA-427359 | SIRT1 negatively regulates rRNA expression | 6 | 9 | 0.80 | 4.20e-03 |
| Reactome | HSA-73728 | RNA Polymerase I Promoter Opening | 6 | 9 | 0.80 | 4.20e-03 |
| Reactome | HSA-9821002 | Chromatin modifications during the maternal to zygotic transition (MZT) | 6 | 9 | 0.80 | 4.20e-03 |
| Reactome | HSA-9843970 | Regulation of endogenous retroelements by the Human Silencing Hub (HUSH) complex | 6 | 9 | 0.80 | 4.20e-03 |
| Reactome | HSA-72689 | Formation of a pool of free 40S subunits | 22 | 91 | 0.36 | 4.90e-03 |
| Reactome | HSA-2559583 | Cellular Senescence | 10 | 25 | 0.58 | 5.00e-03 |
| Reactome | HSA-205043 | NRIF signals cell death from the nucleus | 4 | 4 | 0.98 | 5.50e-03 |
| Reactome | HSA-9646399 | Aggrephagy | 9 | 21 | 0.61 | 5.70e-03 |

| | | | | | | |
|---|---|---|---|---|---|---|
| Reactome | HSA-190840 | Microtubule-dependent trafficking of connexons from Golgi to the plasma membrane | 6 | 10 | 0.76 | 7.10e-03 |
| Reactome | HSA-201722 | Formation of the beta-catenin:TCF transactivating complex | 6 | 10 | 0.76 | 7.10e-03 |
| Reactome | HSA-5334118 | DNA methylation | 6 | 10 | 0.76 | 7.10e-03 |
| Reactome | HSA-5625886 | Activated PKN1 stimulates transcription of AR (androgen receptor) regulated genes KLK2 and KLK3 | 6 | 10 | 0.76 | 7.10e-03 |
| Reactome | HSA-1799339 | SRP-dependent cotranslational protein targeting to membrane | 22 | 95 | 0.34 | 7.50e-03 |
| Reactome | HSA-2559586 | DNA Damage/Telomere Stress Induced Senescence | 7 | 14 | 0.68 | 8.00e-03 |
| Reactome | HSA-389960 | Formation of tubulin folding intermediates by CCT/TriC | 8 | 18 | 0.62 | 8.00e-03 |
| Reactome | HSA-389977 | Post-chaperonin tubulin folding pathway | 7 | 14 | 0.68 | 8.00e-03 |
| Reactome | HSA-8936459 | RUNX1 regulates genes involved in megakaryocyte differentiation and platelet function | 7 | 14 | 0.68 | 8.00e-03 |
| Reactome | HSA-9816359 | Maternal to zygotic transition (MZT) | 8 | 19 | 0.60 | 1.20e-02 |
| Reactome | HSA-8955332 | Carboxyterminal post-translational modifications of tubulin | 6 | 11 | 0.71 | 1.23e-02 |
| Reactome | HSA-389958 | Cooperation of Prefoldin and TriC/CCT in actin and tubulin folding | 9 | 24 | 0.55 | 1.35e-02 |
| Reactome | HSA-110328 | Recognition and association of DNA glycosylase with site containing an affected pyrimidine | 5 | 8 | 0.77 | 1.45e-02 |
| Reactome | HSA-110329 | Cleavage of the damaged pyrimidine | 5 | 8 | 0.77 | 1.45e-02 |
| Reactome | HSA-110330 | Recognition and association of DNA glycosylase with site containing an affected purine | 5 | 8 | 0.77 | 1.45e-02 |
| Reactome | HSA-110331 | Cleavage of the damaged purine | 5 | 8 | 0.77 | 1.45e-02 |
| Reactome | HSA-171306 | Packaging Of Telomere Ends | 5 | 8 | 0.77 | 1.45e-02 |
| Reactome | HSA-5689877 | Josephin domain DUBs | 4 | 5 | 0.88 | 1.48e-02 |
| Reactome | HSA-212300 | PRC2 methylates histones and DNA | 6 | 12 | 0.68 | 1.60e-02 |

| | | | | | | |
|---|---|---|---|---|---|---|
| Reactome | HSA-68616 | Assembly of the ORC complex at the origin of replication | 6 | 12 | 0.68 | 1.60e-02 |
| Reactome | HSA-9616222 | Transcriptional regulation of granulopoiesis | 6 | 12 | 0.68 | 1.60e-02 |
| Reactome | HSA-9645723 | Diseases of programmed cell death | 9 | 25 | 0.53 | 1.60e-02 |
| Reactome | HSA-9710421 | Defective pyroptosis | 6 | 12 | 0.68 | 1.60e-02 |
| Reactome | HSA-9841922 | MLL4 and MLL3 complexes regulate expression of PPARG target genes in adipogenesis and hepatic steatosis | 6 | 12 | 0.68 | 1.60e-02 |
| Reactome | HSA-6791226 | Major pathway of rRNA processing in the nucleolus and cytosol | 22 | 105 | 0.30 | 2.09e-02 |
| Reactome | HSA-1221632 | Meiotic synapsis | 6 | 13 | 0.64 | 2.18e-02 |
| Reactome | HSA-190828 | Gap junction trafficking | 7 | 17 | 0.59 | 2.18e-02 |
| Reactome | HSA-209543 | p75NTR recruits signalling complexes | 3 | 3 | 0.98 | 2.18e-02 |
| Reactome | HSA-2122948 | Activated NOTCH1 Transmits Signal to the Nucleus | 3 | 3 | 0.98 | 2.18e-02 |
| Reactome | HSA-2299718 | Condensation of Prophase Chromosomes | 6 | 13 | 0.64 | 2.18e-02 |
| Reactome | HSA-2979096 | NOTCH2 Activation and Transmission of Signal to the Nucleus | 3 | 3 | 0.98 | 2.18e-02 |
| Reactome | HSA-5620924 | Intraflagellar transport | 6 | 13 | 0.64 | 2.18e-02 |
| Reactome | HSA-5626467 | RHO GTPases activate IQGAPs | 7 | 17 | 0.59 | 2.18e-02 |
| Reactome | HSA-606279 | Deposition of new CENPA-containing nucleosomes at the centromere | 6 | 13 | 0.64 | 2.18e-02 |
| Reactome | HSA-73772 | RNA Polymerase I Promoter Escape | 6 | 13 | 0.64 | 2.18e-02 |
| Reactome | HSA-9609736 | Assembly and cell surface presentation of NMDA receptors | 6 | 13 | 0.64 | 2.18e-02 |
| Reactome | HSA-9664873 | Pexophagy | 3 | 3 | 0.98 | 2.18e-02 |
| Reactome | HSA-422475 | Axon guidance | 35 | 202 | 0.22 | 2.39e-02 |
| Reactome | HSA-5689901 | Metalloprotease DUBs | 4 | 6 | 0.80 | 2.79e-02 |
| Reactome | HSA-380320 | Recruitment of NuMA to mitotic centrosomes | 9 | 28 | 0.48 | 2.80e-02 |

| | | | | | | |
|---|---|---|---|---|---|---|
| Reactome | HSA-389957 | Prefoldin mediated transfer of substrate to CCT/TriC | 8 | 23 | 0.52 | 2.86e-02 |
| Reactome | HSA-9609690 | HCMV Early Events | 12 | 45 | 0.40 | 2.95e-02 |
| Reactome | HSA-912446 | Meiotic recombination | 6 | 14 | 0.61 | 3.19e-02 |
| Reactome | HSA-9668328 | Sealing of the nuclear envelope (NE) by ESCRT-III | 6 | 14 | 0.61 | 3.19e-02 |
| Reactome | HSA-9824446 | Viral Infection Pathways | 47 | 301 | 0.17 | 3.25e-02 |
| Reactome | HSA-168255 | Influenza Infection | 23 | 118 | 0.27 | 3.29e-02 |
| Reactome | HSA-9609646 | HCMV Infection | 13 | 52 | 0.38 | 3.40e-02 |
| Reactome | HSA-1500620 | Meiosis | 7 | 19 | 0.54 | 3.49e-02 |
| Reactome | HSA-9010553 | Regulation of expression of SLITs and ROBOs | 23 | 120 | 0.26 | 3.94e-02 |
| Reactome | HSA-427389 | ERCC6 (CSB) and EHMT2 (G9a) positively regulate rRNA expression | 6 | 15 | 0.58 | 4.16e-02 |
| Reactome | HSA-427413 | NoRC negatively regulates rRNA expression | 6 | 15 | 0.58 | 4.16e-02 |
| Reactome | HSA-71291 | Metabolism of amino acids and derivatives | 30 | 172 | 0.22 | 4.16e-02 |
| Reactome | HSA-9764725 | Negative Regulation of CDH1 Gene Transcription | 6 | 15 | 0.58 | 4.16e-02 |
| Reactome | HSA-983189 | Kinesins | 6 | 15 | 0.58 | 4.16e-02 |
| Reactome | HSA-6809371 | Formation of the cornified envelope | 7 | 20 | 0.52 | 4.42e-02 |
| Reactome | HSA-1236394 | Signaling by ERBB4 | 4 | 7 | 0.73 | 4.63e-02 |
| Reactome | HSA-430039 | mRNA decay by 5 to 3 exoribonuclease | 4 | 7 | 0.73 | 4.63e-02 |
| Reactome | HSA-3214815 | HDACs deacetylate histones | 5 | 11 | 0.63 | 4.75e-02 |
| SMART | SM00864 | Tubulin/FtsZ family, GTPase domain | 7 | 12 | 0.74 | 7.00e-03 |
| SMART | SM00865 | Tubulin/FtsZ family, C-terminal domain | 7 | 12 | 0.74 | 7.00e-03 |
| SMART | SM01391 | Intermediate filament protein | 8 | 20 | 0.58 | 3.88e-02 |
| STRING clusters | CL:121 | Viral mRNA Translation | 24 | 77 | 0.47 | 3.60e-04 |
| STRING clusters | CL:124 | Viral mRNA Translation | 22 | 72 | 0.46 | 4.20e-04 |

| | | | | | | |
|---|---|---|---|---|---|---|
| STRING clusters | CL:126 | Viral mRNA Translation | 21 | 67 | 0.47 | 4.20e-04 |
| STRING clusters | CL:93 | Formation of a pool of free 40S subunits, and This family consists of several GAGE and XAGE proteins which are found exclusively in humans. The function of this family is unknown although they have been implicated in human cancers (PMID:11992404) | 27 | 111 | 0.36 | 2.40e-03 |
| STRING clusters | CL:26037 | Tubulin/FtsZ family, C-terminal domain | 7 | 11 | 0.78 | 4.20e-03 |
| STRING clusters | CL:94 | Formation of a pool of free 40S subunits, and This family consists of several GAGE and XAGE proteins which are found exclusively in humans. The function of this family is unknown although they have been implicated in human cancers (PMID:11992404) | 26 | 109 | 0.35 | 4.20e-03 |
| STRING clusters | CL:127 | Cytoplasmic ribosomal proteins | 16 | 55 | 0.44 | 7.60e-03 |
| STRING clusters | CL:26039 | Tubulin/FtsZ-like, C-terminal domain | 6 | 10 | 0.76 | 1.46e-02 |
| STRING clusters | CL:128 | Cytoplasmic ribosomal proteins | 14 | 48 | 0.44 | 1.75e-02 |
| STRING clusters | CL:26041 | Tubulin/FtsZ-like, C-terminal domain | 5 | 8 | 0.77 | 3.10e-02 |
| STRING clusters | CL:2651 | RRT5/SRSF/Splicing Factor SR, and Chronic myelomonocytic leukemia | 4 | 5 | 0.88 | 3.10e-02 |
| STRING clusters | CL:5061 | RNA Polymerase I Promoter Opening, and Histone 2A | 4 | 5 | 0.88 | 3.10e-02 |
| STRING clusters | CL:32158 | Keratin type II head, and Keratin, type I | 7 | 16 | 0.62 | 3.52e-02 |
| TISSUES | BTO:0000202 | Sense organ | 58 | 292 | 0.28 | 5.76e-05 |
| TISSUES | BTO:0000431 | Excretory gland | 62 | 337 | 0.24 | 1.80e-04 |
| TISSUES | BTO:0000058 | Alimentary canal | 90 | 571 | 0.17 | 2.50e-04 |
| TISSUES | BTO:0000439 | Eye | 47 | 239 | 0.27 | 3.90e-04 |
| TISSUES | BTO:0000671 | Kidney | 52 | 278 | 0.25 | 3.90e-04 |
| TISSUES | BTO:0001129 | Prostate gland | 40 | 191 | 0.30 | 3.90e-04 |
| TISSUES | BTO:0000449 | Fetus | 75 | 466 | 0.18 | 6.50e-04 |
| TISSUES | BTO:0000753 | Lymphoid tissue | 73 | 451 | 0.19 | 6.50e-04 |
| TISSUES | BTO:0001078 | Placenta | 73 | 455 | 0.18 | 7.30e-04 |
| TISSUES | BTO:0000511 | Gastrointestinal tract | 81 | 523 | 0.17 | 7.40e-04 |

| | | | | | | |
|---|---|---|---|---|---|---|
| TISSUES | BTO:0000763 | Lung | 78 | 504 | 0.17 | 1.10e-03 |
| TISSUES | BTO:0000421 | Connective tissue | 53 | 304 | 0.22 | 1.20e-03 |
| TISSUES | BTO:0000255 | Brain cell line | 27 | 120 | 0.33 | 1.50e-03 |
| TISSUES | BTO:0000570 | Hematopoietic system | 113 | 821 | 0.12 | 1.50e-03 |
| TISSUES | BTO:0000775 | Lymphocyte | 52 | 301 | 0.21 | 1.50e-03 |
| TISSUES | BTO:0000140 | Bone | 16 | 55 | 0.44 | 1.90e-03 |
| TISSUES | BTO:0000975 | Ovary | 33 | 164 | 0.28 | 2.00e-03 |
| TISSUES | BTO:0001090 | Mouth | 26 | 117 | 0.32 | 2.00e-03 |
| TISSUES | BTO:0001244 | Urinary tract | 54 | 325 | 0.20 | 2.50e-03 |
| TISSUES | BTO:0003092 | Urinary system | 54 | 325 | 0.20 | 2.50e-03 |
| TISSUES | BTO:0000751 | Leukocyte | 54 | 326 | 0.20 | 2.60e-03 |
| TISSUES | BTO:0001424 | Uterus | 67 | 432 | 0.17 | 2.60e-03 |
| TISSUES | BTO:0000174 | Embryonic structure | 97 | 696 | 0.12 | 3.10e-03 |
| TISSUES | BTO:0000284 | Organism form | 99 | 714 | 0.12 | 3.10e-03 |
| TISSUES | BTO:0003099 | Internal female genital organ | 135 | 1053 | 0.09 | 3.10e-03 |
| TISSUES | BTO:0000150 | Breast cancer cell | 17 | 66 | 0.39 | 3.90e-03 |
| TISSUES | BTO:0000203 | Respiratory system | 82 | 569 | 0.14 | 3.90e-03 |
| TISSUES | BTO:0000574 | Hematopoietic cell | 55 | 342 | 0.18 | 3.90e-03 |
| TISSUES | BTO:0001049 | Pharynx | 9 | 23 | 0.57 | 3.90e-03 |
| TISSUES | BTO:0000648 | Intestine | 52 | 323 | 0.18 | 5.50e-03 |
| TISSUES | BTO:0001253 | Skin | 64 | 426 | 0.15 | 7.60e-03 |
| TISSUES | BTO:0000254 | Female reproductive gland | 95 | 699 | 0.11 | 8.70e-03 |
| TISSUES | BTO:0000988 | Pancreas | 38 | 220 | 0.21 | 8.90e-03 |
| TISSUES | BTO:0000903 | Atrium | 11 | 37 | 0.45 | 1.04e-02 |
| TISSUES | BTO:0000089 | Blood | 84 | 608 | 0.12 | 1.22e-02 |
| TISSUES | BTO:0003914 | Interstitial cell of Cajal | 29 | 161 | 0.23 | 1.83e-02 |
| TISSUES | BTO:0000562 | Heart | 30 | 170 | 0.22 | 2.03e-02 |
| TISSUES | BTO:0001690 | B-cell lymphoma cell | 20 | 98 | 0.29 | 2.03e-02 |
| TISSUES | BTO:0000604 | Adenocarcinoma cell | 29 | 166 | 0.22 | 2.76e-02 |
| TISSUES | BTO:0000634 | Integument | 75 | 546 | 0.12 | 2.76e-02 |

| | | | | | | |
|---|---|---|---|---|---|---|
| TISSUES | BTO:0000785 | Lymphoma cell | 21 | 108 | 0.27 | 2.76e-02 |
| TISSUES | BTO:0000176 | Carcinoma cell | 30 | 175 | 0.21 | 2.89e-02 |
| TISSUES | BTO:0001703 | Right atrium | 8 | 26 | 0.47 | 3.13e-02 |
| TISSUES | BTO:0001493 | Trunk | 44 | 287 | 0.16 | 3.15e-02 |
| TISSUES | BTO:0000080 | Male reproductive gland | 88 | 667 | 0.10 | 3.19e-02 |
| TISSUES | BTO:0000345 | Digestive gland | 138 | 1141 | 0.06 | 3.44e-02 |
| TISSUES | BTO:0000759 | Liver | 118 | 949 | 0.07 | 3.64e-02 |
| TISSUES | BTO:0000088 | Cardiovascular system | 38 | 243 | 0.17 | 3.98e-02 |
| TISSUES | BTO:0000020 | Abdomen | 11 | 46 | 0.36 | 4.67e-02 |
| TISSUES | BTO:0003096 | Internal male genital organ | 88 | 678 | 0.09 | 4.90e-02 |
| UniProt Keywords | KW-0488 | Methylation | 53 | 270 | 0.27 | 2.10e-04 |
| UniProt Keywords | KW-1017 | Isopeptide bond | 79 | 471 | 0.20 | 2.10e-04 |
| UniProt Keywords | KW-0832 | Ubl conjugation | 84 | 534 | 0.17 | 9.40e-04 |
| UniProt Keywords | KW-0164 | Citrullination | 11 | 26 | 0.60 | 2.70e-03 |
| UniProt Keywords | KW-0689 | Ribosomal protein | 24 | 102 | 0.35 | 5.80e-03 |
| UniProt Keywords | KW-1007 | Palmoplantar keratoderma | 6 | 9 | 0.80 | 5.80e-03 |
| UniProt Keywords | KW-0379 | Hydroxylation | 12 | 35 | 0.51 | 6.00e-03 |
| UniProt Keywords | KW-0626 | Porin | 4 | 4 | 0.98 | 6.00e-03 |
| UniProt Keywords | KW-1134 | Transmembrane beta strand | 4 | 4 | 0.98 | 6.00e-03 |
| UniProt Keywords | KW-0544 | Nucleosome core | 6 | 10 | 0.76 | 8.00e-03 |
| UniProt Keywords | KW-0687 | Ribonucleoprotein | 31 | 163 | 0.26 | 1.90e-02 |
| UniProt Keywords | KW-0403 | Intermediate filament | 8 | 21 | 0.56 | 2.86e-02 |
| WikiPathways | WP477 | Cytoplasmic ribosomal proteins | 22 | 75 | 0.44 | 2.40e-03 |
| WikiPathways | WP3391 | Senescence associated secretory phenotype SASP | 8 | 15 | 0.70 | 1.55e-02 |
